# Proteome-Scale Protein Interaction Prediction by Vector Retrieval and Confounder-Aware Evaluation

**DOI:** 10.64898/2026.12.06.771465

**Authors:** Logan Hallee, Richard Roberts, Sujoita Sen, Nikolaos Rafailidis, Tamar Peleg, Halley Echols, Chi Keung Lam, Jason P. Gleghorn

## Abstract

Proteome-scale protein-protein interaction (PPI) prediction is constrained by pairwise neural inference cost and benchmarks that reward shortcuts over physical binding. Here we introduce Synteract, a single-vector retrieval model over frozen ESMC that encodes each protein once and scores all human pairs in 3.6 ms. Without pairwise inference, Synteract matches a same-encoder pairwise probe on sequence-dissimilar human pairs while surpassing published models on imbalanced human, bacterial, and unseen-virus holdouts where the probe collapses near chance. A 20-condition confounder ladder and proteome-wide partner-shuffle audits separate interaction specificity from hub-degree shortcuts, motivating complementary Generalized and Rigorous regimes. Cached vectors unlock sub-second, zero-retraining neighborhood inference, lifting unseen SARS-CoV-2 precision-recall, enriching untouched BioPlex 3.0 baits 6-fold in the top 1%, and enriching unrecorded cardiac HSP90*β* partners 10.3-fold in the human top 5% where Boltz-2 and ESMFold2 interface scores are null.

---

Protein-protein interactions (PPIs) govern cellular signaling, host-pathogen infection, and therapeutic response, yet experimental interaction maps cover only a small fraction of natural protein pairs because biochemical and proteomic assays scale poorly against quadratic search spaces. A single human proteome contains roughly 2 × 10^8^ candidate pairs, and screening a pathogen or designed binder library against a host proteome expands that space further. Although protein language models (pLMs) have advanced sequence-based PPI prediction by replacing explicit physical simulation with learned representations, most methods still evaluate a neural network or cross-attention pass on every candidate pair (1–7). That per-pair inference cost restricts exhaustive proteome-wide screening and repeated rescreening as proteomes or models evolve.

Vector retrieval offers an architectural alternative in which each protein is encoded independently once and every pair score reduces to an inner product of stored vectors, turning an entire proteome screen into a single matrix product. Recent proteome-scale methods illustrate both the promise and limits of this direction (8–12). FlashPPI demonstrated linear-time microbial screening, though their two-tower design stores two vectors per protein and relies on residue-contact supervision from solved structures. ProteomeLM attends across an entire proteome at forward-pass cost but is not suited for single pair predictions or *de novo* prediction which have no natural proteome. Finally, multi-vector interaction models store per-residue caches, since compressing each protein into one reusable tower risks discarding partner-specific detail (8–12). Because physical binding is a joint property of two partners, whether or not a single shared tower over a frozen sequence-only pLM can preserve the predictive accuracy of pairwise neural inference therefore remains a central empirical question.

Additionally, scalability of throughput alone does not establish biological value, because standard PPI evaluations conflate interaction-specific learning with biological and dataset-derived priors (13–15). Sequence similarity, structural homology, shared taxonomy, network connectivity, and overlapping functional annotation can each separate interacting from non-interacting pairs without modeling direct binding (16–18). Controlling these shortcuts is required to measure sequence-level generalization beyond established relationships, yet those same priors carry legitimate biological evidence when prioritizing candidates within well-studied systems. Aligning training and inference choices with whether an application requires strict generalization or practical candidate prioritization therefore remains a core methodological challenge.

Here we introduce Synteract, a single-vector retrieval method over frozen ESMC that encodes each protein once and scores whole proteomes in one matrix product (19). Removing pairwise neural inference matches a same-encoder pairwise probe on sequence-dissimilar human pairs while surpassing published models on imbalanced human, bacterial (*E. coli*), and unseen virus holdouts (SARS-CoV-2) where that probe collapses near chance (8, 15–17). A 20-condition confounder ladder and degree-preserving partner shuffles across STRING proteomes separate pair-specific binding from hub popularity, motivating complementary Rigorous, Dated Rigorous, and Generalized regimes across 4,167 species (20). Cached representations further unlock sub-second, zero-retraining neighborhood inference, validated across proteome maps, retrospective temporal screens, unseen-virus transfer, untouched BioPlex 3.0 baits, new human cardiac HSP90*β* immunoprecipitation-mass spectrometry (IP-MS), and a 58-complex Boltz-2 structural cascade (21, 22).

**Fig. 1.**
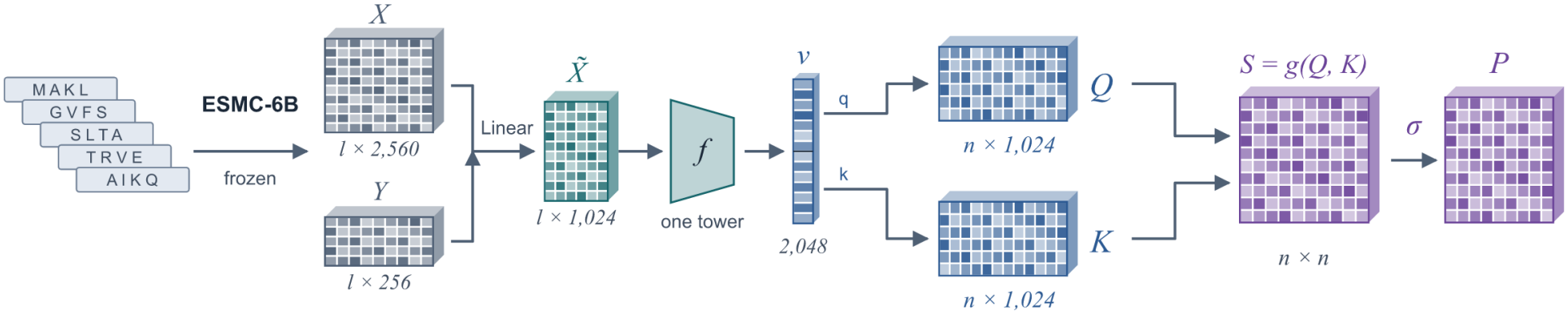
Single-vector retrieval architecture of Synteract. Each protein sequence passes once through frozen ESMC to produce hidden (*X*) and structural (*Y*) residue states, which a linear fusion, a single shared tower (*f*), and mean pooling map to a 2,048-unit representation (*v*) split into unit-normalized query (*q*) and key (*k*) halves. All pairwise scores across *n* cached proteins reduce to one symmetric matrix product *S* = *g*(*Q*, *K*) = γ(*QK* ^T^ + *KQ*^T^)*/*2 + β (block and output-head detail in **Supplementary Fig. S1**).

## Results

### Independent protein representations enable proteome-scale interaction retrieval

To test whether pairwise neural inference can be replaced by independent protein encoding, we designed Synteract as a single shared tower over frozen ESMC-6B (**Fig. 1**, **Supplementary Fig. S1**, Methods) (19). For each sequence up to 2,046 residues, the tower concatenates frozen layer-60 hidden states with ESMFold2 structural-stream states, passes them through a linear projection, one pre-norm transformer block, mean pooling, and a SwiGLU multilayer perceptron (MLP) to produce one 2,048-unit vector (23–25). Splitting that stored vector into unit-normalized query (*q*) and key (*k*) halves scores any pair (*a*, *b*) by the symmetric inner product *s*(*a*, *b*) = *γ*(*q_a_* · *k_b_* + *q_b_* · *k_a_*)*/*2 + *β*. Symmetry naturally supports self-interaction (homodimer) scoring and allows one precomputed vector bank to be reused across proteomes, pathogens, or binder libraries without re-running the encoder.

Separating representation learning from pair scoring lowers neural inference cost from quadratic to linear in protein count, although exhaustive all-by-all output remains quadratic in proteome size (Methods). On one NVIDIA GH200 GPU, encoding all 3,022 proteins of the Bernett v1 test set required 61.6 s (49 proteins per second), whereas scoring all 9.13 million ordered pairs among those cached vectors as one matrix product required 33 *µ*s, corresponding to 2.8 × 10^11^ matrix entries per second and six or more orders of magnitude higher cached throughput than pairwise neural models (5, 15). Across all 20,656 reviewed human proteins, a single-bait proteome query takes 0.10 ms on GPU and 0.68 ms on CPU, while the exhaustive all-by-all human matrix (4.27 × 10^8^ ordered entries) finishes in 3.55 ms on GPU and 1.48 s on CPU.

### Vector retrieval retains or improves accuracy across established benchmarks

We next tested whether removing pairwise neural inference sacrifices accuracy across established benchmarks enforcing distinct similarity, negative-sampling, and non-sequence controls (**Table 1**, Methods). On Bernett v1, a leakage-controlled human benchmark holding out sequence-dissimilar proteins in the C3 regime of Park and Marcotte, validation-selected Synteract averaged 0.722 ± 0.002 ROC AUC, 0.714 ± 0.001 PR AUC, and 0.318 ± 0.001 balanced Matthews correlation coefficient (MCC), exceeding published pairwise and retrieval models including TUnA (0.70 ROC AUC) and RaftPPI (0.69 ROC AUC) (**Table 1**, **Supplementary Fig. S2**, **Supplementary Note 1**, Methods) (5, 12, 13, 15). Critically, single-vector Synteract matched a highly tuned pairwise MLP probe over the exact same frozen ESMC-6B encoder (0.722 ROC AUC, 0.721 PR AUC, and 0.316 MCC, **Table 1A**), demonstrating that independent vector encoding preserves pairwise probe accuracy at Bernett v1 resolution (19, 26).

Performance margins widened under stricter negative matching and class imbalance, where same-encoder probing collapsed near chance. On Bernett v2, which expands Bernett v1 by matching negatives in degree, taxonomy, and Gene Ontology (GO) metadata and adds a 10-to-1 imbalanced split (chance PR AUC 0.09), Synteract averaged 0.607 ± 0.003 balanced PR AUC versus 0.58 for ProtT5 random forest and more than doubled realistic PR AUC from 0.11 to 0.228 ± 0.007, whereas the ESMC-6B pairwise probe fell to 0.102 PR AUC (**Table 1**, **Supplementary Table S1**) (16, 32). On FlashPPI’s *E. coli* K12 split (650 positives among 65,647 pairs), validation-selected Synteract trained on the authors’ pair-decontaminated training set averaged 0.501 ± 0.012 PR AUC vs. 0.293 for FlashPPI and 0.34 for FlashPPI 2, though backbones differ (**Table 1C**, **Supplementary Table S2**) (8, 27). Because FlashPPI excludes training pairs only when both proteins match test proteins, 85% of test pairs retain a training relative, yet stricter per-protein decontamination (zero 30%-identity test relatives) still averaged 0.308 ± 0.020 PR AUC, exceeding FlashPPI without sequence relatives.

Standardized controls across all four panels exposed residual shortcut structure (**Table 1**, **Supplementary Table S3**). The sequence-blind 12-feature metadata control reached 0.679 PR AUC on Bernett v1 and 0.611 on balanced Bernett v2 (reflecting residual cellular-component and molecular-function imbalance after biological-process matching) before inverting on realistic Bernett v2 (−0.185 balanced MCC). On FlashPPI *E. coli*, unmatched GO co-annotation increased the metadata control to 0.417 PR AUC (0.012 without taxonomy and GO), while amino acid composition alone lifted One-hot and untrained ESMC-300 to 0.750 and 0.738 ROC AUC yet left PR AUC near 0.04.

**Table 1.**
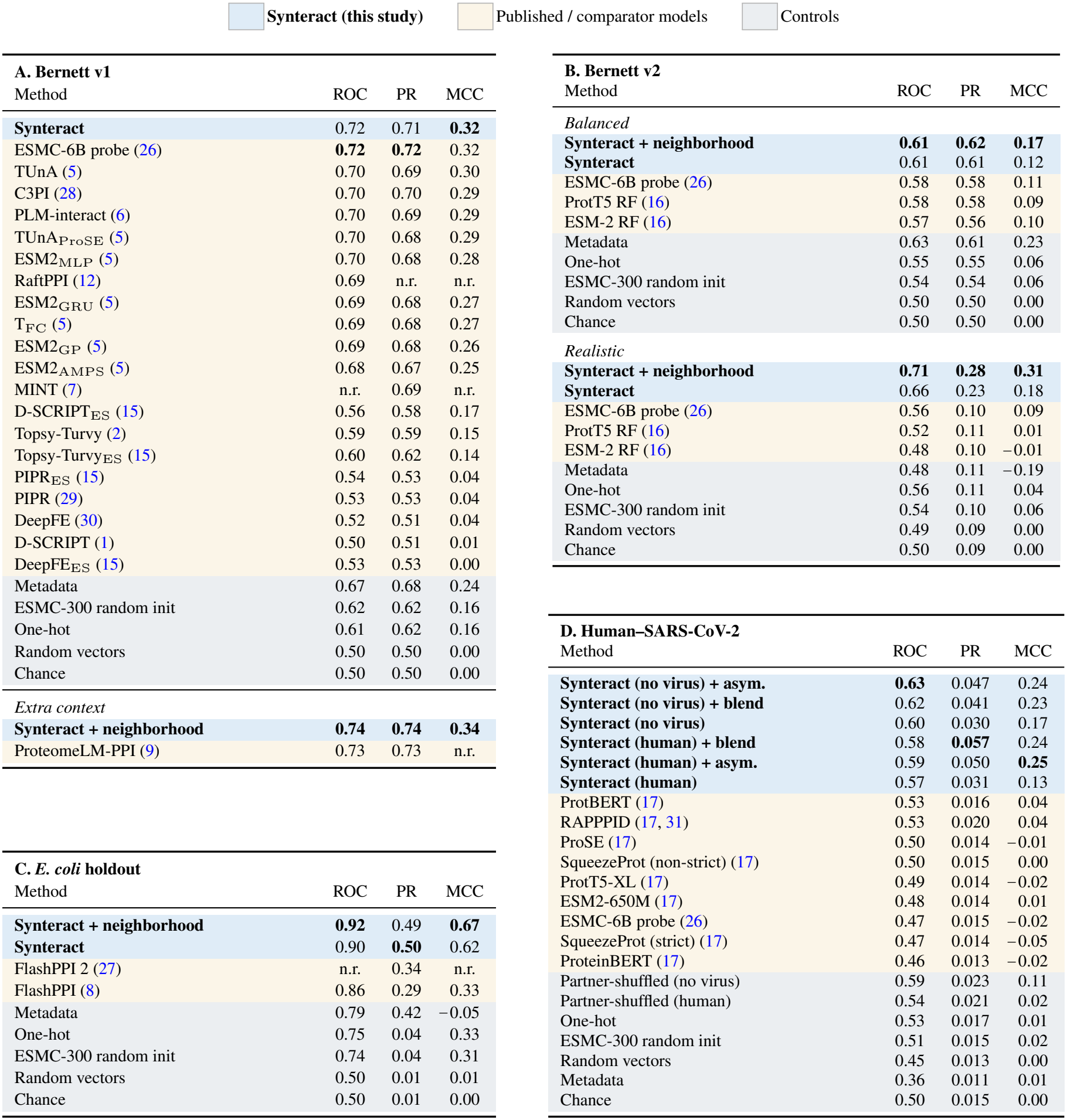
Comprehensive benchmark comparison of Synteract against published pairwise, retrieval, proteome-context, and standardized control models. Shading separates Synteract (blue), published and comparator sequence models (cream), and non-sequence or random controls (gray) across ROC AUC, PR AUC, and MCC (n.r., not reported; bold marks the highest sequence-model value per column within each block by unrounded score; three-decimal seed means, SDs, and control ablations appear in **Supplementary Tables S1**-**S3**, **S17**, and **S23**). Controls comprise a 12-feature sequence-blind metadata model, a symmetric amino-acid-composition MLP (One-hot), and an untrained ESMC-300 encoder. **(A)** Bernett v1 human C3 benchmark (52,048 pairs), separating isolated pair scoring from extra-context methods using unlabeled proteome context beyond query pair (*a*, *b*) (Synteract + neighborhood GBDT and ProteomeLM-PPI; **Supplementary Note 2**) (9, 12, 15, 26). **(B)** Bernett v2 human C3 balanced (1-to-1) and realistic (10-to-1) splits; newly evaluated models report balanced MCC, whereas published Bernett et al. random forests report unbalanced MCC (**Supplementary Table S1**) (16, 26). **(C)** FlashPPI *E. coli* K12 100-to-1 holdout (65,647 pairs; pair-only and partial CSLS at validation-selected balanced MCC; **Supplementary Tables S2** and **S3**) (8, 27). **(D)** Human–SARS-CoV-2 transfer on the Szymborski-Emad list (18,301 pairs), comparing multi-species virus-withheld (no virus) and human-only (human) Synteract with zero-training asymmetric host-bank mimicry (asym. and blend) against comparators and partner-shuffled controls (**Supplementary Tables S17** and **S24**) (17).

| **A. Bernett v1** |  |  |  |
| Method | ROC | PR | MCC |
|---|---|---|---|
| **Synteract** | 0.72 | 0.71 | **0.32** |
| ESMC-6B probe (26) | **0.72** | **0.72** | 0.32 |
| TUnA (5) | 0.70 | 0.69 | 0.30 |
| C3PI (28) | 0.70 | 0.70 | 0.29 |
| PLM-interact (6) | 0.70 | 0.69 | 0.29 |
| TUnA<sub>ProSE</sub> (5) | 0.70 | 0.68 | 0.29 |
| ESM2<sub>MLP</sub> (5) | 0.70 | 0.68 | 0.28 |
| RaftPPI (12) | 0.69 | n.r. | n.r. |
| ESM2<sub>GRU</sub> (5) | 0.69 | 0.68 | 0.27 |
| T<sub>FC</sub> (5) | 0.69 | 0.68 | 0.27 |
| ESM2<sub>GP</sub> (5) | 0.69 | 0.68 | 0.26 |
| ESM2<sub>AMPS</sub> (5) | 0.68 | 0.67 | 0.25 |
| MINT (7) | n.r. | 0.69 | n.r. |
| D-SCRIPT<sub>ES</sub> (15) | 0.56 | 0.58 | 0.17 |
| Topsy-Turvy (2) | 0.59 | 0.59 | 0.15 |
| Topsy-Turvy<sub>ES</sub> (15) | 0.60 | 0.62 | 0.14 |
| PIPR<sub>ES</sub> (15) | 0.54 | 0.53 | 0.04 |
| PIPR (29) | 0.53 | 0.53 | 0.04 |
| DeepFE (30) | 0.52 | 0.51 | 0.04 |
| D-SCRIPT (1) | 0.50 | 0.51 | 0.01 |
| DeepFE<sub>ES</sub> (15) | 0.53 | 0.53 | 0.00 |
| Metadata | 0.67 | 0.68 | 0.24 |
| ESMC-300 random init | 0.62 | 0.62 | 0.16 |
| One-hot | 0.61 | 0.62 | 0.16 |
| Random vectors | 0.50 | 0.50 | 0.00 |
| Chance | 0.50 | 0.50 | 0.00 |
| *Extra context* |  |  |  |
| **Synteract + neighborhood** | **0.74** | **0.74** | **0.34** |
| ProteomeLM-PPI (9) | 0.73 | 0.73 | n.r. |
| **B. Bernett v2** |  |  |  |
| Method | ROC | PR | MCC |
| *Balanced* |  |  |  |
| **Synteract + neighborhood** | **0.61** | **0.62** | **0.17** |
| **Synteract** | 0.61 | 0.61 | 0.12 |
| ESMC-6B probe (26) | 0.58 | 0.58 | 0.11 |
| ProtT5 RF (16) | 0.58 | 0.58 | 0.09 |
| ESM-2 RF (16) | 0.57 | 0.56 | 0.10 |
| Metadata | 0.63 | 0.61 | 0.23 |
| One-hot | 0.55 | 0.55 | 0.06 |
| ESMC-300 random init | 0.54 | 0.54 | 0.06 |
| Random vectors | 0.50 | 0.50 | 0.00 |
| Chance | 0.50 | 0.50 | 0.00 |
| *Realistic* |  |  |  |
| **Synteract + neighborhood** | **0.71** | **0.28** | **0.31** |
| **Synteract** | 0.66 | 0.23 | 0.18 |
| ESMC-6B probe (26) | 0.56 | 0.10 | 0.09 |
| ProtT5 RF (16) | 0.52 | 0.11 | 0.01 |
| ESM-2 RF (16) | 0.48 | 0.10 | −0.01 |
| Metadata | 0.48 | 0.11 | −0.19 |
| One-hot | 0.56 | 0.11 | 0.04 |
| ESMC-300 random init | 0.54 | 0.10 | 0.06 |
| Random vectors | 0.49 | 0.09 | 0.00 |
| Chance | 0.50 | 0.09 | 0.00 |
| **C. *E. coli* holdout** |  |  |  |
| Method | ROC | PR | MCC |
| **Synteract + neighborhood** | **0.92** | 0.49 | **0.67** |
| **Synteract** | 0.90 | **0.50** | 0.62 |
| FlashPPI 2 (27) | n.r. | 0.34 | n.r. |
| FlashPPI (8) | 0.86 | 0.29 | 0.33 |
| Metadata | 0.79 | 0.42 | −0.05 |
| One-hot | 0.75 | 0.04 | 0.33 |
| ESMC-300 random init | 0.74 | 0.04 | 0.31 |
| Random vectors | 0.50 | 0.01 | 0.01 |
| Chance | 0.50 | 0.01 | 0.00 |
| **D. Human–SARS-CoV-2** |  |  |  |
| Method | ROC | PR | MCC |
| **Synteract (no virus) + asym.** | **0.63** | 0.047 | 0.24 |
| **Synteract (no virus) + blend** | 0.62 | 0.041 | 0.23 |
| **Synteract (no virus)** | 0.60 | 0.030 | 0.17 |
| **Synteract (human) + blend** | 0.58 | **0.057** | 0.24 |
| **Synteract (human) + asym.** | 0.59 | 0.050 | **0.25** |
| **Synteract (human)** | 0.57 | 0.031 | 0.13 |
| ProtBERT (17) | 0.53 | 0.016 | 0.04 |
| RAPPPID (17, 31) | 0.53 | 0.020 | 0.04 |
| ProSE (17) | 0.50 | 0.014 | −0.01 |
| SqueezeProt (non-strict) (17) | 0.50 | 0.015 | 0.00 |
| ProtT5-XL (17) | 0.49 | 0.014 | −0.02 |
| ESM2-650M (17) | 0.48 | 0.014 | 0.01 |
| ESMC-6B probe (26) | 0.47 | 0.015 | −0.02 |
| SqueezeProt (strict) (17) | 0.47 | 0.014 | −0.05 |
| ProteinBERT (17) | 0.46 | 0.013 | −0.02 |
| Partner-shuffled (no virus) | 0.59 | 0.023 | 0.11 |
| Partner-shuffled (human) | 0.54 | 0.021 | 0.02 |
| One-hot | 0.53 | 0.017 | 0.01 |
| ESMC-300 random init | 0.51 | 0.015 | 0.02 |
| Random vectors | 0.45 | 0.013 | 0.00 |
| Metadata | 0.36 | 0.011 | 0.01 |
| Chance | 0.50 | 0.015 | 0.00 |

**Synteract (this study)** Published / comparator models Controls

Encoder scaling, structural-stream ablations, and ESMC-600M releases confirm that these gains do not depend exclusively on the 6B-parameter encoder or structural inputs (**Supplementary Tables S4** and **S5**). Scaling frozen ESMC-300M to ESMC-600M and ESMC-6B left held-out gold C3 PR AUC within one seed spread (0.55 to 0.56), while ESMC-6B added 0.01 to 0.03 on unseen temporal C3 (19). ESMC-600M releases closely matched ESMC-6B across every temporal and held-out split, reaching 0.636 temporal PR AUC for Generalized and 0.642 for Dated Rigorous. Dropping the ESMFold2 structural stream lowered Bernett v1 PR AUC by 0.026 (0.717 to 0.691) while leaving Bernett v2 balanced, Bernett v2 realistic, and clean per-protein *E. coli* comparable (15, 16, 23).

### Systematic confounder control exposes the limits of interaction-specific learning

To measure interaction-specific generalization under cumulative shortcut controls, we constructed a 20-condition control ladder adding sequence homology, structural neighbor, taxonomy, node degree, and GO annotation controls across multi-species and human corpora (**Fig. 2A–E**, **Supplementary Tables S6**-**S8**, Methods). Each condition was scored on four test splits: a gold C3 test (no sequence relatives), leak (retaining relatives unless controlled), easy band (30%-identity relatives), and a 10-to-1 realistic leak.

Adding confounder controls sharply reduced apparent performance on related proteins without raising generalization to unrelated pairs (**Fig. 2A–D**). Multi-species easy-band PR AUC peaked at 0.94 with sequence control and declined monotonically to 0.68 after full control, with GO matching (−0.12) and within-taxon negative sampling (−0.075) producing the largest drops while cutting metadata-explained score variance (*R*^2^) from 0.48 to 0.16 (**Supplementary Table S7**). Across all 20 conditions, however, gold C3 PR AUC stayed flat near 0.52 to 0.54, and single-change ablations confirmed that relaxing structure or partial GO controls inflated easy-band and realistic scores rather than unrelated-pair accuracy (**Fig. 2E**). Even under full matching, nonlinear gradient-boosted readers cross-fitted on held-out pair metadata reached 0.65 PR AUC on gold and 0.75 on leak (versus 0.54 and 0.55 for linear readers), confirming that data-side matching suppresses linear shortcuts rather than eliminating every nonlinear prior (Methods).

Loss-side conditional contrastive learning (adding frozen metadata logits inside InfoNCE during training) behaved similarly, cutting metadata-explained score variance from 0.31 to 0.10 while lowering gold and leak PR AUC by ≈ 0.02, whereas post hoc validation-fitted linear metadata subtraction raised leak PR AUC from 0.57 to 0.60 without retraining (**Supplementary Fig. S3**, **Supplementary Tables S9**-**S10**, Methods) (33). On experimentally observed non-interactors from Negatome and IntAct, cluster-sampled batches inverted positives and negatives (0.42 ROC AUC), whereas uniform batches moved scores toward chance (0.48) (**Supplementary Table S11**) (34). This inversion reflects a label-definition conflict rather than poor sequence discrimination. 56% of observed negatives are Negatome PDB pairs sharing a solved complex without direct atomic contact, whereas standard corpora label co-complex membership as positive (Methods). Accordingly, both models score BioGRID multi-validated positives above manual literature negatives (median post-sigmoid scores 0.84 versus 0.76 for Rigorous and 0.96 versus 0.80 for Generalized), yet assign their highest scores to Negatome PDB same-complex non-contacting pairs (0.99 and 0.999, **Supplementary Table S11**) (35).

### Benchmarking rigor and practical utility require complementary training strategies

Because constraining biological priors clarifies interaction-specific learning yet discards information useful for candidate prioritization in established networks, we trained Synteract models across subsets of a unified corpus of 215,581 proteins and 4,167 species (**Fig. 2F**, **Supplementary Fig. S4**, **Supplementary Tables S12**-**S14**, Methods). Rigorous enforces homology, approximate structural-neighbor, taxonomy, degree (*α* = 0.5), and GO-matching controls. Because the undated Rigorous pool contained 1,419 post-cutoff positives, we also trained Dated Rigorous strictly on pre-cutoff positives through August 2, 2022 (200,096 positives, zero temporal test overlap), alongside Generalized retaining biological priors (*α* = 1, weight-1 offset anchoring) over all pre-cutoff pairs (Methods).

Comparing pair-only scores against a sequence-blind metadata baseline separates controlled benchmarking from retrospective temporal utility (**Fig. 2F**, **Supplementary Table S12**). On matched holdouts, Rigorous and Dated Rigorous (0.554 ± 0.005 gold, 0.548 ± 0.015 leak) matched across gold and leak, confirming effective homology control, whereas Generalized scored higher on leak than gold (0.618 ± 0.004 versus 0.608 ± 0.003) from retained relatives. Meanwhile, the sequence-blind metadata baseline sat near chance on matched gold and leak yet reached 0.969 on the easy band and matched Generalized on realistic held-out leak pairs (0.288 versus 0.286 ± 0.009), demonstrating that uncontrolled realistic performance can reflect metadata alone.

On the full post-June 2023 temporal test (6,222 positives, zero training overlap for either dated release), both regimes beat the metadata baseline on every split (**Fig. 2F**, **Supplementary Table S12**). Dated Rigorous surpassed metadata overall (0.621 ± 0.023 versus 0.590), on realistic pairs (0.218 ± 0.024 versus 0.194), and on unseen temporal C3 pairs (0.632 ± 0.023 versus 0.584, matching Generalized at 0.630 ± 0.007), while collapsing to chance under partner shuffling. Generalized widened the margin where training priors assist network expansion, reaching 0.643 ± 0.002 overall and 0.260 ± 0.004 realistic. Removing the 1,419 overlaps post hoc from the undated Rigorous run selectively depleted easier temporal pairs and lowered that subset below metadata (**Supplementary Table S15**), highlighting why strict pre-cutoff dating is required for fair temporal evaluation.

**Fig. 2.**
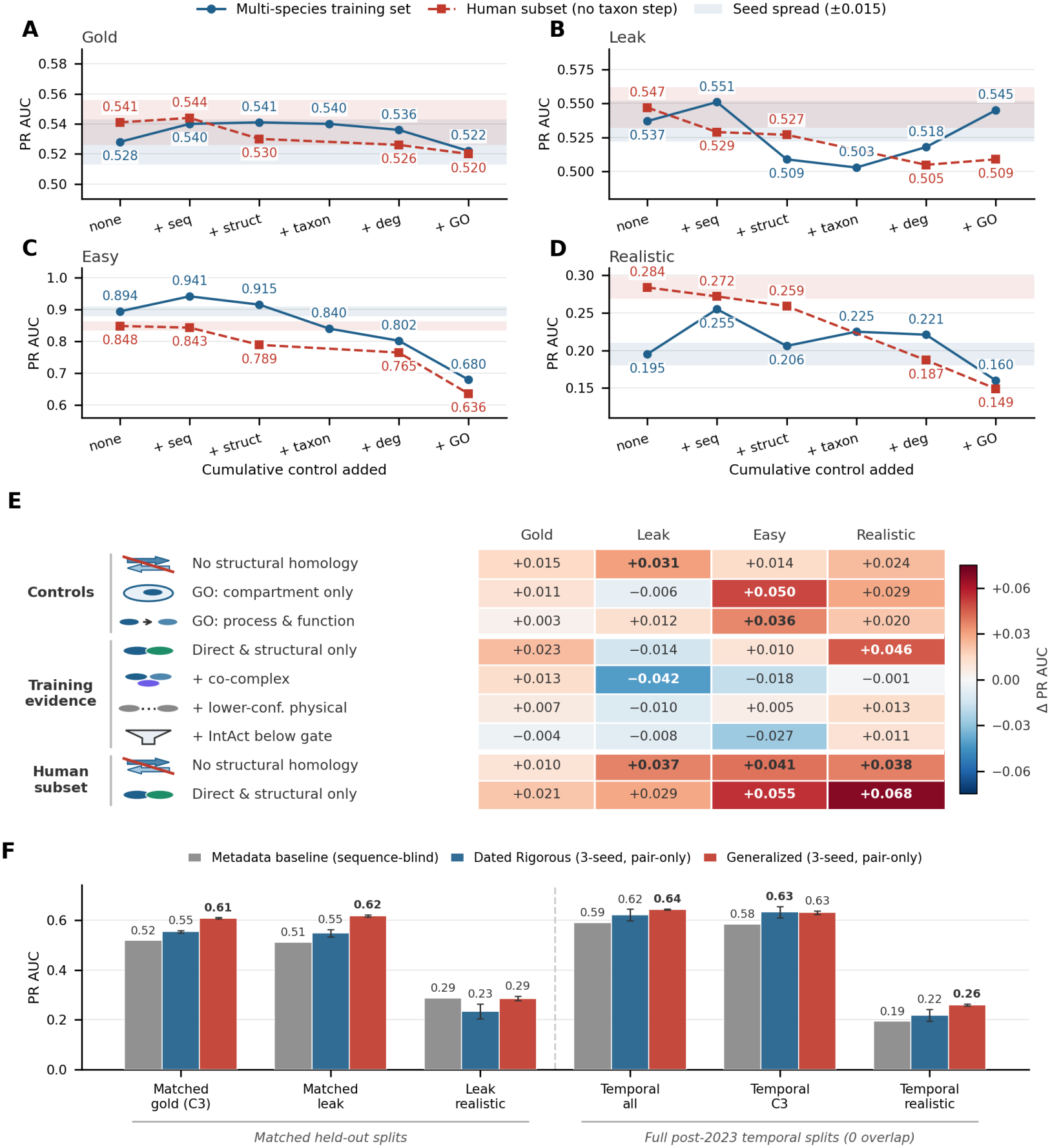
Confounder controls strip shortcut-driven easy-band accuracy without improving unrelated-pair generalization, exposing the divergence between Rigorous and Generalized regimes. (**A to D)** PR AUC across cumulative sequence, structure, taxonomy, degree, and GO controls on the multi-species corpus (blue) and human subset (red) evaluated on gold, leak, easy (30%-identity training relatives), and realistic (10-to-1 leak) splits (**Supplementary Table S6**). **(E)** Nine distinct single-change perturbations relative to the fully controlled condition (complementing the cumulative sequence-control step in A to D) colored by Δ PR AUC. **(F)** Pair-only PR AUC (mean ± SD) of the leak-free Dated Rigorous (blue, pre-cutoff training with zero temporal overlap) and Generalized (red) models beside the sequence-blind metadata baseline (gray) across matched held-out splits (left) and full post-2023 temporal splits (right, **Supplementary Tables S12** and **S15**).

### Deployment evaluations show temporal enrichment, virus transfer, and proteome organization

Scoring all 1.85 × 10^8^ pairs of 19,226 human proteins in one matrix product under Generalized and clustering interaction profiles yielded eight coherent modules, each enriched for a compartment, family, or process at FDR *<* 10^−200^ (including 388 of 398 olfactory receptors and 773 of 1,175 mitochondrial proteins), while hub propensity explained only 12% of score variance (**Fig. 3A,B**, Methods). The same procedure partitioned *E. coli* K12 into 20 enriched modules (including 168 of 190 ABC transporters and 32 of 33 flagellar proteins), and Rigorous preserved major family and complex clusters such as olfactory receptors and ribosomal subunits (**Supplementary Figs. S5**, **S6**, and **S7**). These maps capture relative global proteome organization rather than calibrated physical contacts (**Supplementary Note 3**).

To evaluate retrospective temporal prioritization at proteome scale, we scored two post-June 2023 human interaction sets against Generalized’s August 2022 cutoff (**Fig. 3C**, Methods). Across 72,840 database pairs, Generalized placed 17% in the top 5% versus 8% shuffled and 30% in the same module versus 18% shuffled, persisting across the 63,428 pairs lacking any STRING link (14% versus 7% and 28% versus 18%, all *p <* 0.001) (20). Across 203 verbatim-verified pairs from post-cutoff Europe PMC abstracts (**Supplementary Note 5**, Methods), Generalized placed 16% in the top 5% versus 7% shuffled (*p <* 0.001). On the 131 pairs lacking any database or STRING record, top-5% enrichment was not significant (8% versus 6%, *p* = 0.28), leaving only shared-module enrichment above chance (24% versus 19%, *p* = 0.04, **Supplementary Table S16**). Still, the three highest-ranked non-paralogous heterodimers placed inside the top 50 of 19,225 candidates: HDAC11–MTA3 (rank 18), CCDC47–STIM1 (rank 22), and GIPC1–MACC1 (rank 43, no STRING link) (37, 38).

On unseen human–SARS-CoV-2 interactions, published human-trained models and our same-encoder ESMC-6B pairwise probe fall near chance (probe 0.472 ROC AUC, **Table 1D**) (17). Retraining Generalized with all SARS-CoV-2 proteins and 90%-identity relatives removed averaged 0.605 ± 0.012 ROC AUC and 0.030 ± 0.001 PR AUC on the Szymborski list (prevalence 0.015; best comparator 0.53 and 0.020), and 0.587 ROC AUC and 0.039 PR AUC on a 246,463-pair curated test (**Supplementary Tables S17**-**S19**, Methods). Partner shuffling lowered ROC AUC to 0.573 ± 0.013 (Szymborski) and 0.430 (curated), confirming pair-specific signal beyond host degree. Training strictly on human-human interactions (zero non-human or viral proteins) retained above-chance transfer on both tests (Szymborski 0.031 PR; 246k curated 0.639 ROC, 0.051 PR; both dropping under partner shuffling, **Table 1D**, **Supplementary Table S17**).

**Table 2.**
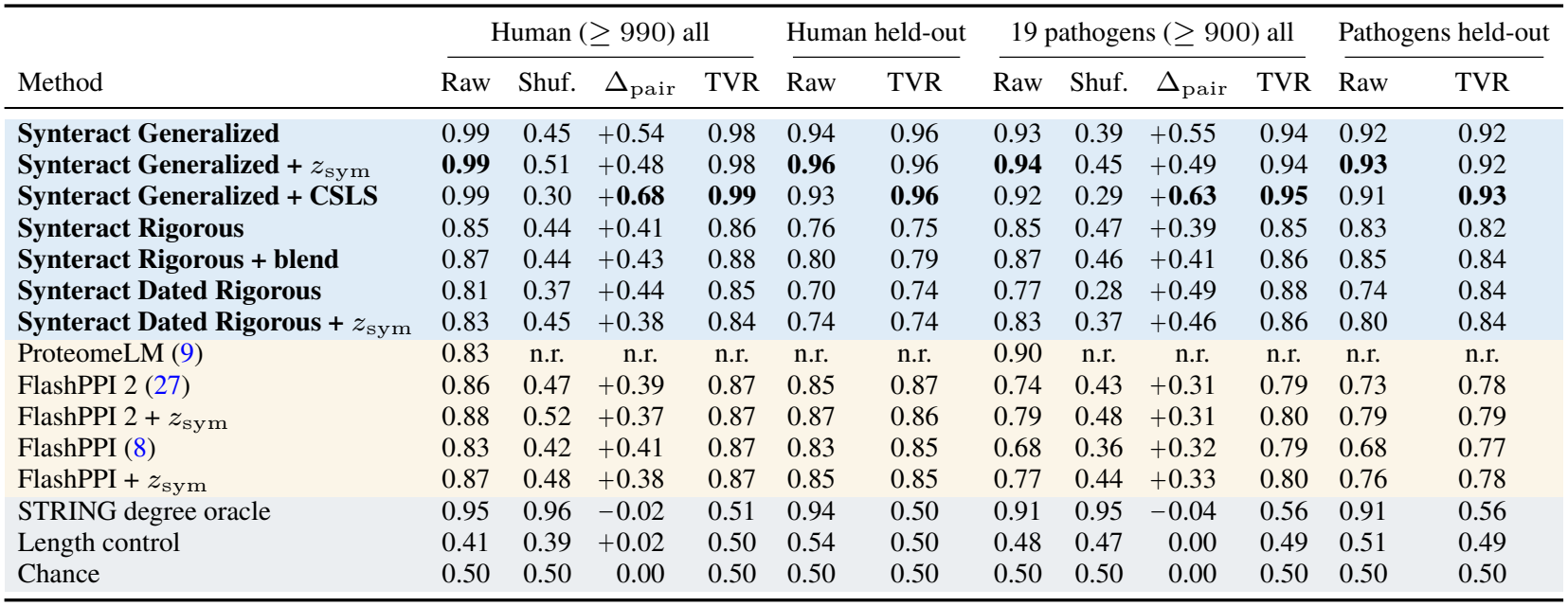
Proteome-wide STRING ROC AUC audit separating interaction specificity from node-degree shortcutting. All 20 proteomes of the ProteomeLM benchmark (human STRING *≥* 990 and 19 bacterial pathogens *≥* 900) evaluated by raw all-versus-all ROC AUC (Raw), degree-preserving Maslov–Sneppen partner-shuffled ROC AUC (Shuf.), specificity margin (Δ_pair_= Raw *−* Shuf.), and direct true-versus-rewired ROC AUC (TVR) comparing true positives strictly against degree-matched rewired edges (Methods) (9, 20, 39, 40). Held-out columns score pairs with neither exact sequence in training (stricter 30%-identity C3 per-organism subsets appear in **Supplementary Table S20**). Shading matches Table 1, bold marks the highest sequence-model value per Raw, Δ_pair_, and TVR column by unrounded score, and n.r. denotes unreported values. Unlike the sequence-blind STRING degree oracle (Δ_pair_ *<* 0, TVR near chance), every contrastive retrieval model repels cross-complex rewired hub pairs and maintains high pair specificity.

Auditing ProteomeLM’s 20-proteome STRING benchmark (≥ 990 human, ≥ 900 across 19 bacterial pathogens) exposes why unadjusted proteome-wide ROC AUC cannot measure interaction specificity without a partner-shuffle control (**Table 2**, **Supplementary Table S20**, **Supplementary Figs. S8** and **S9**) (9, 20, 39). Because high-confidence STRING links concentrate on heavily studied hubs, an in-graph sequence-blind STRING degree oracle scores 0.95 ROC AUC on human and 0.91 across 19 pathogens without reading any sequence. Under degree-preserving Maslov–Sneppen partner rewiring, however, that oracle remains at 0.96 (human) and 0.95 (pathogens), yielding negative specificity margins (Δ_pair_ = −0.02 and −0.04) and near-chance true-versus-rewired discrimination (TVR 0.51 and 0.56) (40). The oracle detects hubs, not specific partners. By contrast, every contrastive sequence model actively repels cross-complex rewired hub pairs (shuffled ROC AUC 0.28 to 0.48) because InfoNCE separates distinct high-degree complexes on the unit sphere. On human and 19 pathogens, Synteract Generalized reached 0.99 and 0.93 raw ROC AUC (TVR 0.98 and 0.94), while leakage-controlled Rigorous and Dated Rigorous (TVR 0.85 to 0.88, held-out TVR 0.74 to 0.84) maintained strong pair specificity alongside FlashPPI and FlashPPI 2 (TVR 0.77 to 0.87, lifted further by *z*_sym_, **Table 2**).

**Fig. 3.**
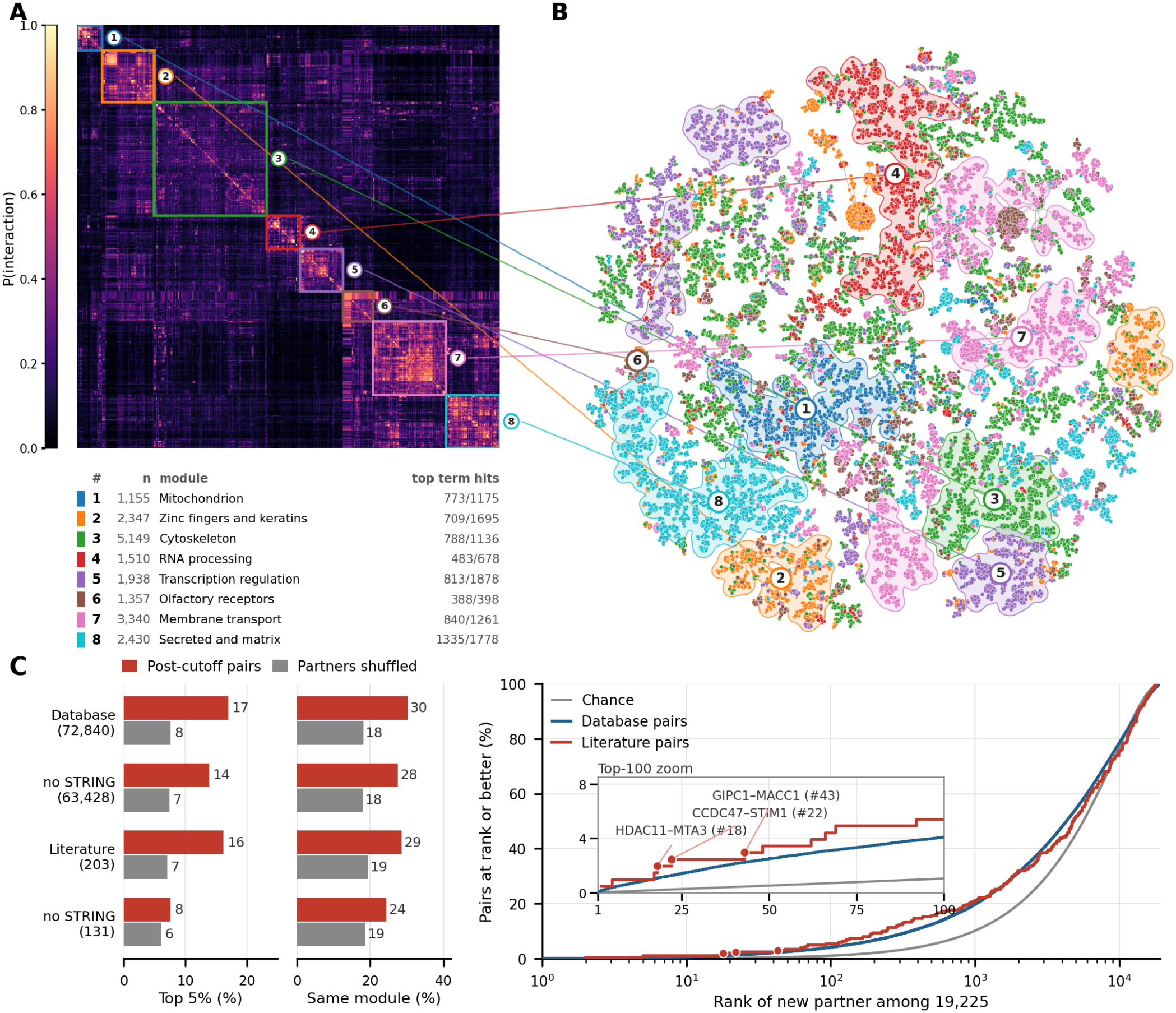
Exhaustive human interaction scoring recovers biological organization and enriches interactions reported after training. **(A)** Pairwise interaction matrix across 19,226 human proteins under the Generalized model, ordered into eight *k*-means clusters of interaction profiles with each cluster’s size, label, and leading STRING annotation enrichment listed below (all FDR < 10^−200^, quantile-shifted sigmoid scores rather than calibrated probabilities). **(B)** TMAP minimum-spanning layout of the same proteins colored by cluster (36). **(C)** Retrospective temporal enrichment for human protein pairs first dated after June 14, 2023 from interaction databases (72,840 pairs, including 63,428 without any STRING link) and from verbatim-verified literature abstracts (203 pairs, including 131 without any database record), comparing the share ranked in the model’s top 5% of all human pairs (left) and placed in the same module (center) against partner-shuffled controls holding per-protein frequency fixed (Methods) (20). Right, cumulative recovery by rank of the newly reported partner among 19,225 candidates beside chance, with a top-100 zoom inset highlighting the three highest-ranked manually verified non-paralogous heterodimers from post-cutoff abstracts (HDAC11–MTA3 at rank 18, CCDC47–STIM1 at rank 22, and GIPC1–MACC1 at rank 43, the highest-ranked pair lacking any STRING link).

### Proteome-wide retrieval prioritizes experimentally measured cardiac HSP90***β*** partners

To test proteome-wide rankings against new experimental interactomics in human tissue, we performed immunoprecipitation coupled with label-free data-independent acquisition mass spectrometry (IP-MS) for the chaperone HSP90*β* across 24 human left-ventricular samples spanning four clinical cohorts (Methods) (41, 42). IP-MS identified 92 HSP90*β*-associated proteins, including 29 absent from Picard, STRING, and BioGRID (20, 35, 43). We ranked all 20,656 reviewed human UniProt entries (20,584 unique sequences) against HSP90*β* using both releases (**Fig. 4**, **Supplementary Table S21**, Methods).

**Fig. 4.**
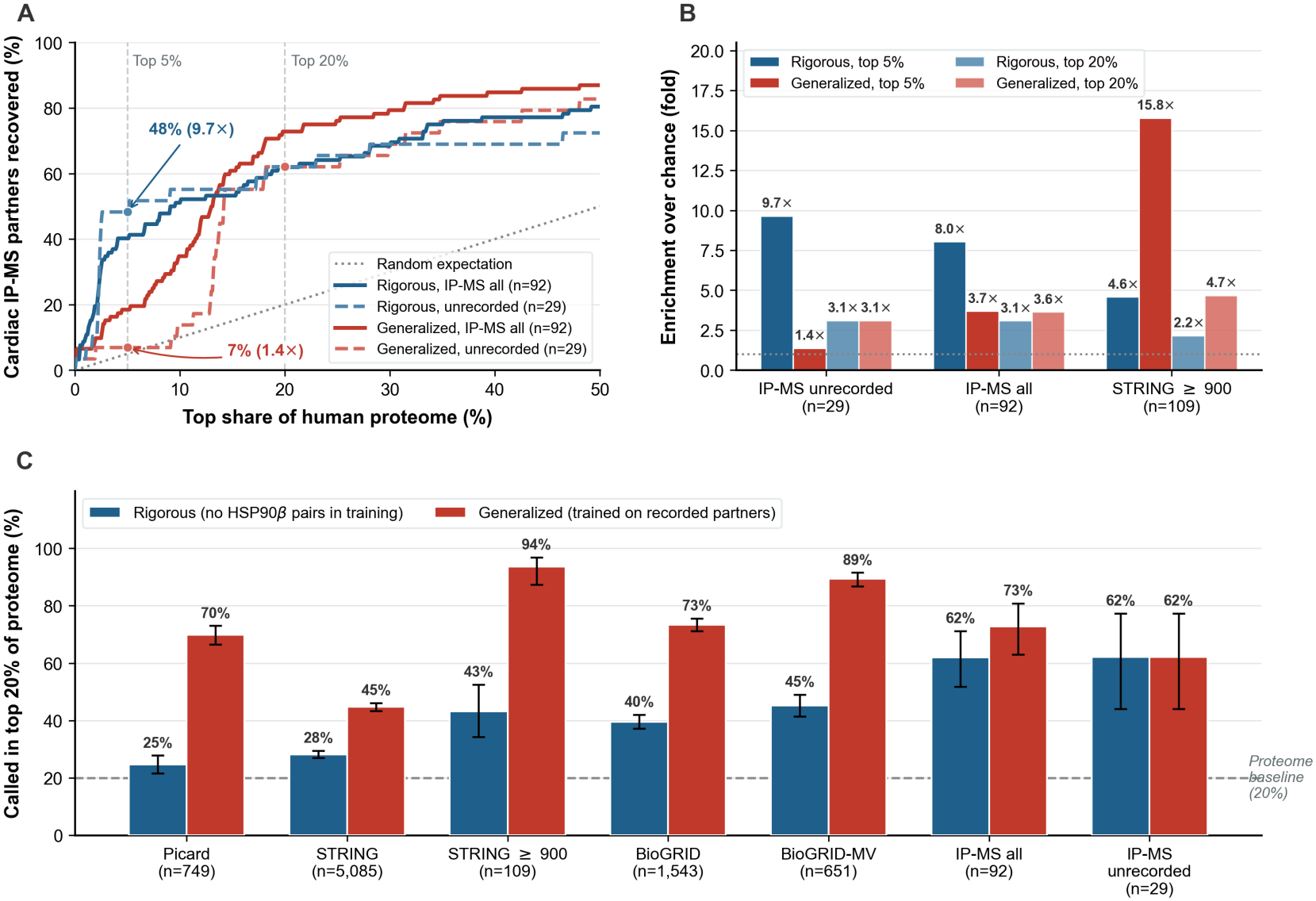
Proteome-wide retrieval concentrates experimentally measured cardiac HSP90β partners, with the Rigorous model surfacing previously unrecorded partners in the top 5%. **(A)** Cumulative recovery across the ranked human proteome (20,656 reviewed entries, 20,584 unique sequences) for all 92 cardiac IP-MS partners (solid lines) and the 29 partners absent from Picard, STRING, and BioGRID (dashed lines) under the Rigorous model (blue, zero HSP90β training pairs) and Generalized model (red, trained on recorded partners) against random expectation (dotted gray). Vertical dashed lines mark the top 5% (1,033 entries) and pre-specified top 20% (4,131 entries) cutoffs. **(B)** Enrichment over chance at top 5% and top 20% for unrecorded IP-MS partners, all cardiac IP-MS partners, and high-confidence STRING partners (combined score *≥* 900). **(C)** Share of seven HSP90β reference sets called in the pre-specified top 20% of the human proteome with Wilson 95% intervals against the 20% background, where every reference set exceeds background at *p <* 0.005 by two-proportion *z*-test (exact rates and validation-threshold calls in **Supplementary Table S21**) (44).

At the pre-specified top-20% cutoff (4,131 entries), both models enriched every curated and experimental reference set above background (*p <* 0.005, **Fig. 4C**). Rigorous, containing zero HSP90*β* training pairs (nearest training relative at 87% sequence identity), recovered 57 of 92 cardiac partners (62%) and 18 of 29 unrecorded partners (62%, 3.1-fold) with monotonic recovery across curated confidence tiers. Generalized recovered 67 of 92 cardiac partners (73%) and the same 18 of 29 unrecorded partners, and both models excluded all five likely contaminants (four immunoglobulin chains and one unrelated hit) from the top fifth.

Cumulative curves across the full ranking exposed a sharp operational separation that the top-20% summary concealed (**Fig. 4A,B**). Within the human top 5%, Rigorous already recovered 14 of 29 unrecorded cardiac partners (48%, 9.7-fold, median rank 1,073) and 37 of 92 total cardiac partners (40%, 8.0-fold, reaching 9.8-fold within the top 1%). By contrast, Generalized prioritized cataloged interactors, placing 86 of 109 high-confidence STRING partners in the top 5% (79%, 15.8-fold, median rank 200) but only 2 of 29 unrecorded cardiac partners (6.9%, median rank 2,932). Dated Rigorous (also zero HSP90*β* training pairs) enriched unrecorded partners 6.9-fold in the top 1% and 4.0-fold in the top 20% with two-hop diffusion (23 of 29, 79%, median rank 2,959 versus 4,703 pair-only; **Supplementary Table S22**).

To test generalization beyond one bait without training overlap, we scored 50 untouched BioPlex 3.0 baits each in HEK293T and HCT116, with zero of 50 baits in Dated Rigorous training (48 of 50 in Generalized, **Supplementary Table S22**, Methods) (21). Dated Rigorous achieved 6.08-fold (HEK293T, 6.31-fold with two-hop) and 6.18-fold (HCT116) mean top-1% enrichment, alongside 3.33- to 3.56-fold top-5% enrichment.

We also ran a four-arm structural cascade over the 29 unrecorded HSP90*β* IP-MS hits and 29 length-matched controls using Boltz-2 and MSA-conditioned ESMFold2 across monomeric 1-to-1 heterodimers and physiological HSP90*β* homodimeric 2-to-1 complexes (**Supplementary Table S22**, **Supplementary Fig. S10**, Methods) (22, 23). Heterologous interface confidence was null across all four arms (0 unrecorded hits reaching partner ipTM ≥ 0.50, all one-sided Mann–Whitney *p* ≥ 0.10), even though the HSP90*β* homodimer folded cleanly in every 2-to-1 Boltz-2 complex (56 of 56 ipTM ≥ 0.50, mean 0.69 to 0.71).

As a stoichiometry control, the direct HSP90 paralog Q58FF8 (rank 10 pair-only, rank 8 under Dated Rigorous two-hop) formed the sole *<* 5 Å binary interface in both 1-to-1 arms (3.87 Å Boltz-2, 3.31 Å ESMFold2) and was displaced in both 2-to-1 arms (21.55 and 28.08 Å) once the HSP90*β* homodimer occupied its dimerization site. By contrast, unrecorded hits showed higher local complex ipLDDT than matched controls across all four arms (raw *p* ≤ 2.3 × 10^−3^), surviving family collapse of the 11 H2A histone isoforms and five immunoglobulin chains (family *p* ≤ 2.6 × 10^−3^). Co-immunoprecipitated hits are therefore better-folded complex-associated proteins rather than obligate binary HSP90*β* binders. Head-to-head on these same 58 proteins, Synteract separates unrecorded hits from matched controls directly from sequence (ROC AUC 0.836 for Generalized + two-hop at *p* = 5.8 × 10^−6^ and 0.761 for Dated Rigorous + two-hop at *p* = 3.3 × 10^−4^, family-collapsed *p* ≤ 0.023), whereas all four Boltz-2 and ESMFold2 3D interface metrics remain null (ROC AUC 0.37 to 0.60, *p* ≥ 0.10, **Supplementary Table S22**).

### Neighborhood geometry and reference retrieval expand vector inference

Cached vectors enable sub-second neighborhood inference over unlabeled proteomes and positive-only reference banks without retraining (**Fig. 5A**, **Supplementary Tables S23** and **S24**, Methods), computing 24 corpus-geometry statistics for 84,280 pairs against 78,212 proteins in 0.67 s on one GH200 GPU. Without fitting, same-taxon symmetric corpus *z*-scoring (*z*_sym_) lifts 10-to-1 realistic C3 PR AUC across every split (Rigorous gold 0.22 to 0.29, Dated Rigorous gold 0.20 to 0.27, and Generalized temporal 0.26 to 0.40), cutting 12-feature metadata *R*^2^ by 26% to 45% and yielding the highest residual PR AUC on every Rigorous realistic holdout (**Supplementary Figs. S11**-**S12**). On cardiac HSP90*β*, two-hop corpus diffusion (*s*_50_^(2)^) lifts Rigorous unrecorded top-5% recovery from 14 to 15 of 29 (10.3-fold) and cuts median rank 55% from 1,073 to 483, whereas heavy hubness subtraction (*α* ≥ 0.50) harms this chaperone hub (3 of 29 at *α* = 1.0) (**Fig. 5B**). Across 20 matched STRING (≥ 700) screens, neighborhood operators lift Rigorous on all 19 bacterial pathogens (0.78 to 0.80 mean ROC AUC, unseen C3 0.76 to 0.79) and Generalized on 18 of 19 (0.84 to 0.86, **Fig. 5C**) (20).

Cached vectors also support positive-only reference-bank retrieval without curated negatives (**Fig. 5A**, Methods); precomputing mean partner prototypes across 264,000 positive edges takes 0.057 s and factorizes 1-hop lookup for 84,280 pairs into one GPU matrix product in 0.141 s (96-fold faster than pairwise loops). Unseen validation banks beat size-matched and 119-fold larger training banks (0.83 versus 0.80 on Generalized temporal C2, from 0.70 raw), while positive-only banks match full banks on realistic splits (**Supplementary Table S24**). On held-out *E. coli* (100-to-1, zero *E. coli* proteins or taxa in the bank), partial Cross-domain Similarity Local Scaling (CSLS, *α* = 0.35) plus positive-only bank lookup lifts general Rigorous from 0.32 to 0.37 PR AUC (exceeding the dedicated per-protein *E. coli* model at 0.308; Recall@10 0.57 to 0.62) (45). On FlashPPI’s split, partial CSLS raises ROC AUC (0.899 to 0.917) and balanced MCC (0.615 to 0.670) while slightly lowering PR AUC (0.501 to 0.485, **Table 1C**, **Supplementary Table S24**) (8).

For unseen pathogens, asymmetric mimicry against 912,514 human positive PPIs (zero viral proteins) lifts virus-withheld SARS-CoV-2 PR AUC on Szymborski from 0.030 to 0.047 and more than doubles PR AUC on the 246k curated test (0.039 to 0.085, ROC 0.587 to 0.759), with partner shuffling lowering ROC AUC on both tests (**Table 1D**, **Fig. 5D**, **Supplementary Tables S17** and **S24**) (17). The strictly human-only checkpoint reproduces this pattern: the pair-plus-mimicry blend lifts Szymborski PR AUC from 0.031 to 0.057 and 246k curated PR AUC from 0.051 to 0.119 (ROC 0.639 to 0.753), while mimicry alone reaches 0.050 and 0.157 PR AUC (0.875 curated ROC, though partner shuffling retains 0.840 ROC from host-degree enrichment, **Table 1D**, **Supplementary Tables S17** and **S24**). Zero-training blends also lift Rigorous on orthogonal binary CCSB human (0.75 to 0.76) and yeast (0.81 to 0.83) assays (46).

Leak-free meta-reranking and calibration extend the rigor-versus-utility split to inference time (**Supplementary Table S23**, **Supplementary Fig. S12C**). Fitted on unseen validation splits under homology-cluster-grouped cross-validation, one degree-free gradient-boosted decision tree (GBDT) recipe lifts Bernett v1 to 0.736 ROC and PR AUC (0.335 balanced MCC), exceeding ProteomeLM-PPI (0.73 ROC and PR) in the matched extra-context category where both use unlabeled proteome context beyond the query pair (**Table 1A**) (9, 15). The same recipe lifts realistic PR AUC on Bernett v2 to 0.29 (0.28 full bank), Rigorous gold to 0.38, and Generalized temporal to 0.61 (**Table 1B**, **Supplementary Table S23**) (16). On matched C3 holdouts, this cuts metadata reliance while raising residual PR AUC (Rigorous gold *R*^2^ 0.30 to 0.13; Generalized temporal C3 PR 0.63 to 0.84, *R*^2^ 0.36 to 0.21). On strictly controlled Rigorous realistic splits, however, unmatched 10-to-1 GBDTs raise metadata *R*^2^ from 0.19 to 0.28 via corpus-shape priors, whereas zero-training *z*_sym_ (0.18) and hard-negative-weighted universal GBDTs (0.20) preserve de-biasing (**Supplementary Fig. S12C**). Inductive Venn-Abers calibration with Bayes prior-odds adjustment achieves 0.8% to 1.5% expected calibration error (ECE) on locked realistic holdouts, while split conformal sets (*α* = 0.10) maintain near-nominal 90% coverage and sharp selective prediction (**Supplementary Fig. S13**, **Supplementary Note 4**) (47, 48).

**Fig. 5.**
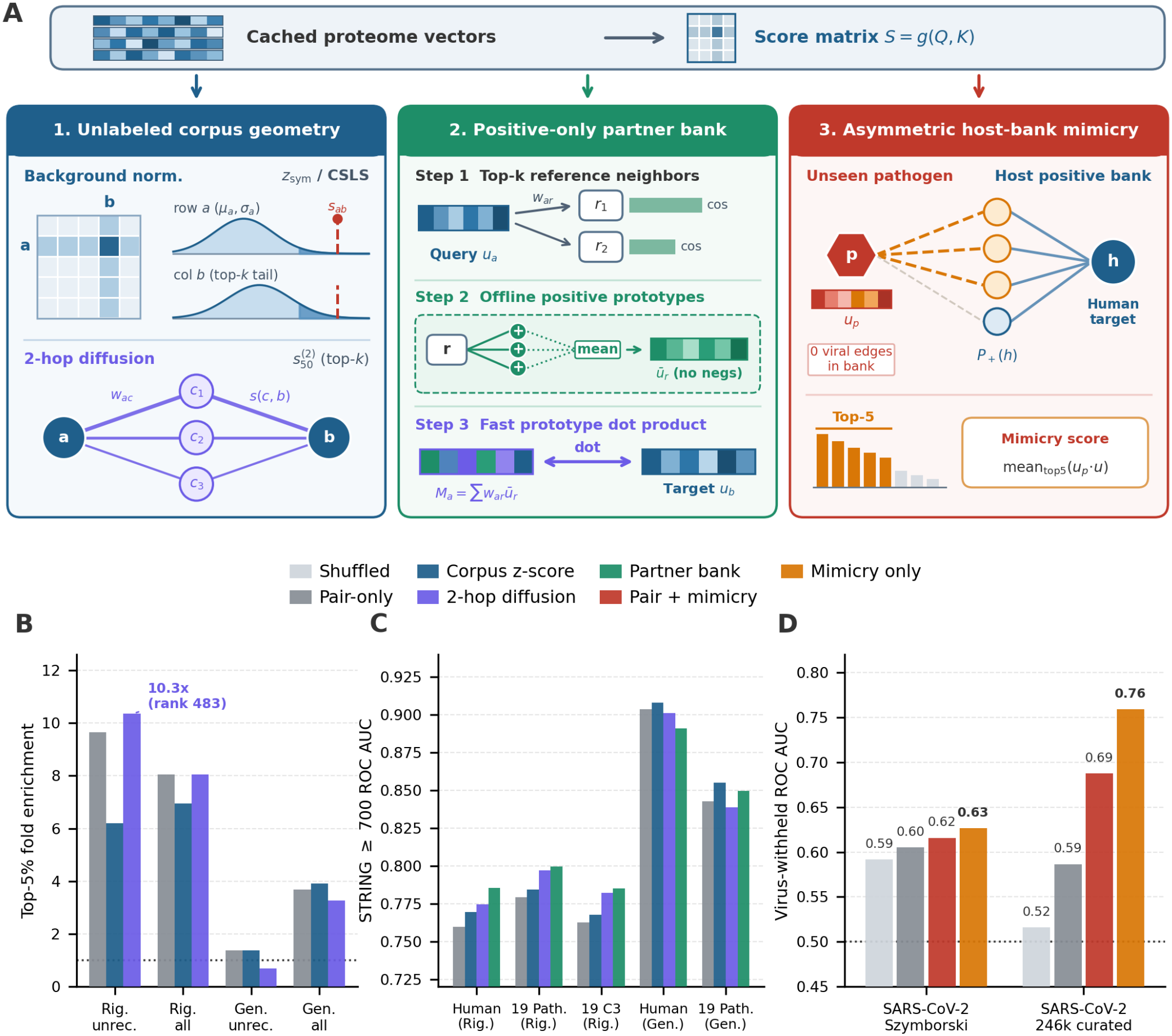
Zero-retraining neighborhood operators generalize across cardiac IP-MS, 20-proteome STRING screens, and virus-withheld SARS-CoV-2 transfer. **(A)** Overview of the three zero-retraining neighborhood operators over cached 2,048-unit Synteract vectors (*v_p_*) and frozen ESMC-6B embeddings (*h_p_*) scored in one matrix product *S* = *g*(*Q*, *K*): unlabeled corpus geometry (row and column normalization and two-hop diffusion), positive-only partner-bank prototypes (zero curated negatives), and asymmetric host-bank mimicry for unseen pathogens. **(B)** Cardiac HSP90β IP-MS top-5% fold enrichment across 20,584 unique reviewed human sequences for the 29 unrecorded partners, showing two-hop diffusion (violet) increasing Rigorous unrecorded recovery to 15 of 29 (10.3-fold; median rank 483 versus 1,073 pair-only) while Generalized focuses on cataloged interactors. **(C)** Matched STRING (*≥* 700) ROC AUC across human and 19 bacterial pathogen proteomes (all and unseen C3 pairs), where zero-organism positive-only partner prototypes (green) and two-hop diffusion (violet) lift Rigorous on all 19 pathogens and symmetric corpus *z*-scoring (blue) lifts Generalized on 18 of 19 (20). **(D)** Virus-withheld human–SARS-CoV-2 ROC AUC on Szymborski and 246k curated tests, where asymmetric mimicry against human-only positive partners (red and amber) lifts ROC AUC over pair-only logits (gray) and partner shuffled controls (light gray) (17).

Two negative controls bound neighborhood deployment (**Supplementary Table S24**). On Negatome PDB co-complex non-contacting pairs versus BioGRID multi-validated positives, full CSLS (*α* = 1.0) raises ROC AUC by 0.03 to 0.09, yet every method stays below 0.50 on Negatome PDB, confirming a training-label conflict that hubness correction cannot fix (34, 35). On Overath *de novo* mini-binders (3,669 pairs), neither corpus normalization nor natural banks lift PR AUC beyond 0.15, yet median out-of-reference closeness (*c*_ref_) falls from 1.00 on natural CCSB pairs to 0.90 on Overath binders, supplying an automatic trigger to abstain from bank lookup and revert to pair-only scoring (49).

## Discussion

Synteract demonstrates that independent single-vector retrieval over a frozen sequence-only pLM matches pairwise probing on leakage-controlled benchmarks while collapsing cached proteome-wide scoring to one matrix product (**Fig. 1**, **Table 1**) (19, 26). Storing one compact 2,048-unit vector per protein removes candidate pre-selection and unlocks sub-second, zero-retraining corpus normalization, positive-only partner-bank retrieval, asymmetric host mimicry, and Venn-Abers probability calibration (**Fig. 5**) (47). Across current proteome-scale retrieval peers, Synteract uniquely combines single-vector symmetric caching with matched-backbone C3 accuracy, standardized control audits, and sub-second neighborhood inference (**Supplementary Note 2**) (8–12). These properties position Synteract as a fast, reusable first-stage filter across whole proteomes, emerging pathogens, and off-target screens whose top candidates can feed atomic-structure predictors or targeted biochemical assays.

Equally important, our confounder ladder, retrospective temporal holdouts, cardiac HSP90*β* IP-MS screen, and neighborhood shortcut audits prove that benchmarking rigor and practical utility diverge at both training time and inference time. Because Rigorous and Generalized differ jointly in corpus scope, family-power sampling, and offset anchoring, their contrast characterizes complete operating regimes rather than isolating one prior causally (**Supplementary Fig. S4**). Because stringent confounder control exposes shortcut reliance without raising unrelated-pair generalization, no single model or post-processing rule fits every biological task. Practitioners should instead match model selection and neighborhood operator to the experimental objective within a fixed candidate budget, pairing Generalized with corpus *z*-scoring or positive-only partner banks to expand established networks, Rigorous with two-hop corpus diffusion to surface unrecorded partners of hub proteins without study bias, asymmetric host-bank mimicry to screen emerging pathogens without viral training data, and *c*_ref_ abstention to revert to pair-only scoring on synthetic out-of-distribution binders.

An application-aligned evaluation standard should verify four complementary dimensions regardless of architecture. First, rigor evaluations should pair homology- and structure-controlled holdouts with matched negatives, standardized sequence-blind metadata and composition controls, degree-preserving Maslov–Sneppen partner shuffles, and experimentally observed non-interactors, while explicitly separating pair-only scoring from corpus- and reference-aware inference (9, 13, 16, 50). Second, generalization evaluations should span strictly dated temporal splits, held-out organisms, and synthetic out-of-distribution binders to test discovery bias, domain shift, and abstention. Third, practical utility should prioritize cumulative top-*k* proteome recovery across untouched experimental panels, calibrated uncertainty, and honest structural-folding cascades over balanced accuracy alone (21, 22, 47). Fourth, computational utility should report encoding cost, cached GPU and CPU throughput, and quadratic output cost separately. Although demonstrated here for PPIs, separating interaction-specific assessment from application-aligned inference applies equally to protein–nucleic acid and protein–small-molecule prediction.

Important limitations remain. Matched negatives suppress linear shortcuts rather than removing all nonlinear metadata cues (as shown by residual GO imbalance on Bernett v2 and FlashPPI *E. coli*). Below-chance ranking on Negatome PDB co-complex non-contacting pairs highlights the need to separate direct physical contact from co-complex association in training corpora (34). Temporal tests are retrospective over a non-time-frozen encoder, top-5% enrichment on the 131 unrecorded literature pairs was not significant, and virus-withheld SARS-CoV-2 precision remains modest because 90%-identity removal does not exclude distant viral homology. On cardiac HSP90*β*, enrichment is not prospective precision, the IP-MS panel informed one tuning round for undated Rigorous even though that checkpoint independently achieved the highest validation PR AUC (0.572, **Supplementary Table S14**, Methods), and IP-MS measures complex association rather than obligate binary binding, consistent with our 1-to-1 and 2-to-1 structural nulls outside the direct dimerizing paralog Q58FF8 (22, 23). Prospective registration of proteome-wide rankings before biochemical binding assays and contact-resolved training corpora represent the clearest priorities for strengthening sequence-based interactomics.

## Methods

### Sequence representation and Synteract architecture

Proteins are indexed by the SHA-256 hash of their amino acid sequence, and pairs are unordered with self-pairs permitted. Sequence identity is MMseqs2 (release 18-8cc5c) aligned identity unless coverage is specified (51). Every model reads frozen per-residue features cached once from ESMC-6B (esmc-6b-2024-12, revision 0d579cce), combining layer-60 hidden states (2,560 units) with ESMFold2 structure-module mixture states (256 units) over the CLS token and up to 2,046 residues (19, 23, 24). Unless noted otherwise, all models train and evaluate on full-length sequences (up to 2,046 residues) from one random seed; only hyperparameter searches, the 20-condition confounder ladder, and the loss-control and SARS-recipe ablations use a 512-residue prefix crop for speed. Replicated evaluations (Dated Rigorous, Generalized, Bernett v1 and v2, FlashPPI *E. coli*, virus-withheld SARS-CoV-2, loss-side controls, backbone-scale and structural-stream ablations, and standardized neural controls) train three seeds and report mean ± SD (or range where noted); Maslov–Sneppen partner rewiring averages five random rewirings.

Synteract applies one shared tower over the frozen per-residue features (**Fig. 1**, **Supplementary Fig. S1**). Concatenated residue features are projected to trunk width *d*_model_, passed through 1 to 4 pre-norm transformer blocks (64-wide heads), pooled to one vector, and mapped by an output MLP to a *d*-unit interaction representation *v*. Pair scoring uses one of two symmetric inner-product forms so all proteome pairs reduce to one matrix product, namely a signed dot product assigning +1 and −1 to the two halves of *v* or the symmetric query-key form selected for our general models, *s*(*a*, *b*) = *γ*(*q_a_* · *k_b_* + *q_b_* · *k_a_*)*/*2 + *β*, with learned scale *γ* (initialized to 1*/*0.07) and bias *β* (8). When unit normalization is active, each half is normalized independently.

### Architecture selection and hyperparameter optimization

Searches shared one architecture and optimization space covering fusion, activation, normalization, transformer depth and width, pooling, output MLP dimensions, vector size, scoring form, dropout, AdamW schedule, and batch size (**Supplementary Table S25**) (25, 52). For each public benchmark, one Optuna (version 5.0.0) Gaussian-process study (12 Sobol startup trials, 512-residue crop) maximized validation PR AUC with early stopping after six non-improving evaluations. Bernett v1 and v2 used their published splits, whereas FlashPPI *E. coli* was searched on our stricter per-protein split before retraining on FlashPPI’s pair split (8, 13, 15, 16).

Studies stopped once a trial crossed a preset test bar (Bernett v1 MCC 0.33, *E. coli* PR AUC 0.34, Bernett v2 PR and ROC AUC 0.60) or hit the time budget, making crop-level selection on Bernett v1 and *E. coli* slightly optimistic. Selected designs were retrained from scratch without cropping (**Supplementary Table S26**, **Supplementary Fig. S2**). On Bernett v2, no pair-loss trial reached the bar within 8 hours, so the final model uses the combined configuration with contrastive loss alongside the best pair-loss run (**Supplementary Table S27**). A preset merge rule took architecture choices from *E. coli* and optimization settings from Bernett v1 wherever studies differed, yielding a 30.2M-parameter tower with linear fusion, one 1,024-wide SwiGLU transformer block (16 heads), mean pooling, a SwiGLU output MLP, and unit-normalized 2,048-unit symmetric query-key scoring (full hyperparameters in **Supplementary Table S25**) (15).

### Training objectives, batch sampling, and general model releases

Models trained with either class-balanced binary cross-entropy on labeled pairs (Bernett v1, Bernett v2 search, and pair-loss variants) or symmetric in-batch InfoNCE over all proteins in a 1,024-pair batch (FlashPPI, general releases, ladder, and final Bernett v2) (8, 15, 16, 33). For each positive (*i,j*) in both orders, InfoNCE minimizes 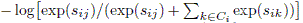, where negative candidates *C_i_* are in-batch proteins from the anchor’s taxon in a different 40%-identity family with no known interaction at any tier and no 90%-identity cluster conflict (20). Because InfoNCE leaves score offset unanchored, Generalized adds a weight-1 class-balanced BCE term over the batch matrix, whereas Rigorous omits anchoring because it lowered HSP90*β* recovery during tuning (**Supplementary Table S14**). Batches sample 40%-identity families within species proportional to family pair count raised to *α*, using *α* = 1 for Generalized to retain degree priors and *α* = 0.5 for Rigorous to flatten hub sampling, plus clipped five-bin GO Jaccard negative weighting per aspect on Rigorous.

All general releases share the 30.2M-parameter tower trained on frozen ESMC-6B states (AdamW, learning rate 2.5 × 10^−4^, weight decay 0.1, 1,024 positives per step, validation PR AUC checkpoint selection) (19, 52). Undated Rigorous trained on the structure-controlled pool (78,212 proteins across 34,692 families, 0.99 epochs, 0.8 h on one GH200). To eliminate the 1,419 post-cutoff temporal overlaps in that pool, Dated Rigorous trained strictly on pre-cutoff structure-controlled positives through August 2, 2022 (200,096 positives, comprising 141,579 dated experimental pairs and 58,517 STRING v11.5 pairs, zero temporal test overlap). Generalized trained on all pre-cutoff corpus positives (159,234 proteins across 69,014 families excluding 90%-identity test near-duplicates, 0.75 to 1.0 epochs). ESMC-600M releases trained the identical 30.2M-parameter tower over frozen ESMC-600M embeddings (169,503 corpus proteins) on the Dated Rigorous and Generalized pools. Cached human latency was benchmarked directly on the reviewed human proteome matrix (20,656 × 2,048) across 16 CPU threads and one NVIDIA GH200 GPU. Anchoring weight and *α* were set in one tuning round using validation splits, proteome screens, and HSP90*β*, leaving gold, temporal, Bernett, FlashPPI, BioPlex 3.0, and SARS-CoV-2 tests untouched (**Supplementary Table S14**). Public benchmarks used dedicated benchmark-trained models to prevent overlap with Generalized training (**Supplementary Tables S6** and **S13**) (15, 16).

### Unified interaction corpus, held-out splits, and temporal dating

The unified corpus merged physical interactions from BioGRID 5.0.253, IntAct (MIscore ≥ 0.6), PINDER (2024–02), HomodimerDB, HIPPIE 2.4 (≥ 0.73), and intra-species STRING v12.0 physical links (≥ 900), masking lower-confidence edges from negatives (20, 35). Filtering to reviewed UniProt entries left 215,581 proteins across 4,167 non-viral species, with validation and test sets restricted to direct and structural interactions. A 16% test set was split along 30%-identity (50% coverage) components into a gold half (zero training relatives) and a leak half (relatives retained unless controlled). Approximate structural neighbors used a Foldseek-trained classifier over ESMC-300 embeddings (top 1,000 per protein, verified against exact 3Di scores) (19). Both halves pair positives with 1-to-1 degree-, taxon-, and self-pair-matched negatives, a 10-to-1 same-taxon realistic split, and an easy band of 30%-identity relatives. Cross-fitted five-fold logistic and GBDT readers on held-out pair features bounded residual metadata signal, whereas the sequence-blind metadata baseline in **Supplementary Table S12** was fit on uncontrolled training pairs.

Corpus positives were dated by earliest PubMed date, initial PDB date, or IntAct creation date (1,628,147 pairs), while undated STRING-only pairs used STRING v11.5 (2021-08-12) for training and dropped v12.0-only and undated links (20, 35). Cutoffs August 2, 2022 and June 14, 2023 separated 1,558,546 training, 13,124 validation, and 6,222 test positives (zero 90%-identity pair overlap), paired with degree-preserving rewired negatives plus 7.7-to-1 realistic same-taxon negatives. Because Rigorous preceded temporal dating and contains 1,419 temporal positives, those overlaps were removed with prevalence restored in Rigorous temporal evaluations and excluded across all models on the shared subset (**Supplementary Tables S12** and **S15**).

### Confounder control ladder and loss-side conditioning

The 20-condition ladder trained the Rigorous contrastive recipe (batch 256, *α* = 0.5, 512-residue crop) on a nested 10% subsample while adding sequence, structure, taxon, degree, and GO controls cumulatively across multi-species and human corpora, plus nine single-change perturbations at full rigor (**Supplementary Tables S8** and **S7**). All conditions were evaluated identically on gold, leak, easy, and realistic splits alongside held-out score *R*^2^ on pair metadata.

Loss-side controls ran at a 512-residue crop on the full Rigorous and Generalized pools, comparing cluster-sampled and uniform 1,024-pair batches. A frozen two-layer 64-unit SiLU metadata network *g* over 12 pair features (shared taxon, log degree and length sums and differences, GO Jaccard and co-annotation indicators, and self-pair indicator) supplied training-only logits *B* = *g*(*F*) added to batch scores as *Z* = *S* + *λB* (default *λ* = 1) inside InfoNCE, suppressing gradients from negatives already rejected by metadata while scoring by *S* alone at test time (33). We also tested residualization, variance penalties, *λ* sweeps, and validation-fitted post-hoc linear subtraction (**Supplementary Tables S9**, **S10**, **S11**, and **S19**), with paired differences assessed by 1,000-replicate protein-and-seed bootstraps.

### External benchmarks, host-pathogen transfer, and evaluation controls

Comparator metrics come from published reports except FlashPPI *E. coli*, where we scored raw author-supplied probabilities on the 65,647 unique pairs (**Table 1**) (5, 8, 9, 12, 15, 16, 26). Ablations across frozen ESMC-300M, ESMC-600M, and ESMC-6B and hidden-only versus fused ESMFold2 streams are compiled in **Supplementary Table S4**, alongside full ESMC-600M releases in **Supplementary Table S5** (19, 23). On Bernett v1 we ran both the validation-selected configuration (Trial 0) and the crop-selected configuration (Trial 1), confirming identical test performance, and on Bernett v2 we ran the combined contrastive configuration on the unaltered splits (15, 16). On FlashPPI *E. coli*, models trained on FlashPPI’s pair-decontaminated PPI+DDI split (stopping at 0.56 epochs), alongside per-protein (zero 30%-identity test relatives) and strict decontamination runs (**Supplementary Table S2**) (8). Across Bernett v1, Bernett v2, FlashPPI *E. coli*, and SARS-CoV-2, we evaluated one standardized control suite (**Supplementary Table S3**), comprising a 12-feature sequence-blind metadata model (logistic regression or GBDT selected on validation over shared taxon, degree and length sums and differences, GO biological-process, molecular-function, and cellular-component Jaccard and annotation indicators, and self-pair, plus a degree-and-length ablation without taxon and GO), a symmetric 256-wide One-hot amino-acid-composition MLP, a randomly initialized ESMC-300 encoder, Gaussian Random vectors, and a layer-60 frozen ESMC-6B pairwise MLP probe (complementing the layer-tuned probe of Hallee and Gleghorn) (26).

For unseen-virus transfer, we retrained Generalized after removing all SARS-CoV-2 sequences, test viral baits, and 90%-identity relatives (plus a human-only control) and evaluated on the Szymborski–Emad list (18,301 pairs, 280 positives) and our 246,463-pair curated test (**Supplementary Table S17**) (17). Orthogonal binary CCSB human (587 pairs) and yeast (306 pairs) panels and Overath *de novo* mini-binders (3,669 pairs) tested assay transfer and out-of-distribution abstention (**Supplementary Tables S24** and **S28**) (46, 49). Following PPIShift, two-class evaluations included partner-shuffled controls and ESMC-300 nearest-neighbor negatives (**Supplementary Table S18**) (50). Experimentally observed negatives merged Negatome manual (1,660), Negatome PDB co-complex non-contacting (2,708, 56%), and IntAct curated (447) negatives against degree-balanced and node-matched BioGRID multi-validated positives (**Supplementary Table S28**) (34, 35).

### Proteome screens, interaction maps, and retrospective validation

Proteome screens scored all unordered STRING v12.0 pairs (lengths 30 to 2,000) across human and 19 bacterial pathogens, reporting ROC AUC against STRING high-confidence links (≥ 990 human, ≥ 900 pathogens, plus ≥ 700 for matched neighborhood screens) on all pairs, exact-unseen held-out pairs (**Table 2**), and stricter 30%-identity C3 held-out pairs (**Supplementary Table S20**) (9, 20, 39). To separate interaction specificity from hub degree, every proteome was evaluated under degree-preserving Maslov–Sneppen edge rewiring of the positive graph, reporting rewired ROC AUC against the clean background, specificity margin (Δ_pair_ = Raw − Shuf.), and direct true-versus-rewired ROC AUC (TVR) beside an in-graph STRING degree oracle (sum of log degrees) and a sequence-length control (40). Public FlashPPI and FlashPPI 2 checkpoints were scored identically using their official plain-sequence dynamic-RoPE inference path (maximum length 1,024) (8, 27). Proteome maps shifted scores by the 0.95 quantile before sigmoid scaling, clustered 50-PC profiles via silhouette-selected *k*-means (*k* = 8 human, *k* = 20 *E. coli*), embedded 20-nearest-neighbor graphs with TMAP, and tested Benjamini–Hochberg-corrected STRING enrichment (**Supplementary Note 3**) (36). For HSP90*β* (P08238), all 20,656 reviewed human entries (20,584 unique sequences) were ranked by unclipped logits and tested at top 1%, 5%, 10%, and 20% cutoffs via Wilson 95% intervals and two-proportion *z*-tests across Picard, STRING, BioGRID, and cardiac IP-MS sets (35, 43, 44).

For untouched AP-MS validation across BioPlex 3.0 (HEK293T and HCT116 networks), we selected the top 50 baits per cell line absent from Dated Rigorous training (0 of 50 baits in Dated Rigorous, 8,187 edges in HEK293T and 7,855 in HCT116, auditing Generalized overlap separately at 48 of 50 baits) and computed mean top-1%, top-5%, and top-20% fold enrichment across all 20,584 unique reviewed human sequences (**Supplementary Table S22**) (21). For the four-arm structural cascade, Boltz-2 (version 2.2.1 with greedy-paired MSA server, 3 recycles, 200 diffusion steps) and MSA-conditioned ESMFold2 (3 loops, 50 diffusion steps, consuming the identical paired-plus-unpaired Boltz-2 MSAs) folded human HSP90*β* (724 residues) with all 29 unrecorded cardiac IP-MS hits and 29 length-matched non-interacting human controls (partner sequences truncated at 1,500 residues only for the two pairs exceeding 1,500 residues) in both monomeric 1-to-1 heterodimer and physiological HSP90*β* homodimer 2-to-1 stoichiometries on one GH200 GPU (**Supplementary Fig. S10**) (22, 23). In 2-to-1 stoichiometry, heterologous partner interface metrics (maximum across A–C and B–C chain pairs) were isolated separately from the HSP90*β* A–B homodimer, Boltz-2 completed 56 of 58 complexes (skipping one ultra-long 2,947-to-2,948-residue matched pair, P35573 and Q9Y4G8, due to GPU memory limits), and ESMFold2 completed 58 of 58 in both 1-to-1 and 2-to-1 stoichiometries using row-chunked confidence scoring, chunked MSA profile accumulation, and host-offloaded pair states on the four 2,947-to-2,948-residue complexes. Group comparisons used one-sided Mann–Whitney *U* tests both over all folded proteins and after family collapse of the 11 H2A histone isoforms and five immunoglobulin chains into one family mean each.

Exact sequence matching mapped 72,840 human pairs dated between June 15, 2023 and December 4, 2025 onto the human map (63,428 lacking STRING links), testing top-5% and same-module enrichment against 2,000 frequency-preserving partner shuffles (20). For literature validation, we queried Europe PMC (November 10, 2026) for 1,087 post-cutoff non-review human abstracts reporting physical interactions (**Supplementary Note 5**). Eight Claude Haiku 5.5 reader agents extracted candidate pairs, eight verifier agents checked shuffled claims for verbatim abstract quotes, and scripts resolved STRING gene symbols, leaving 203 post-cutoff pairs absent from Generalized training (131 lacking STRING links) evaluated identically against 2,000 partner shuffles. Named heterodimers were manually verified against source abstracts.

### Human cardiac tissue HSP90***β*** immunoprecipitation-mass spectrometry

De-identified human left-ventricular samples from 24 individuals across four cohorts (six non-failing controls and six each of ischemic, LMNA-mutant, and FLNC-mutant dilated cardiomyopathy, obtained from the University of Colorado Biobank and stored at −80^◦^C) were homogenized (≈30 mg in 1 mL lysis buffer containing 20 mM Tris-HCl pH 7.5, 150 mM NaCl, 1 mM Na_2_EDTA, 1 mM EGTA, 1% Triton X-100, 2.5 mM sodium pyrophosphate, 1 mM *β*-glycerophosphate, 1 mM Na_3_VO_4_, 1 *µ*g/mL leupeptin, and 1× Halt protease and phosphatase inhibitor cocktail, Thermo Fisher Scientific cat. no. 78446) with 1 mm zirconia/silica beads (BioSpec Products, cat. no. 11079110z) at 3,500 rpm on a BeadBug microtube homogenizer (Benchmark Scientific) on ice, clarified at 3,000 rpm (≈ 845 × *g*, Eppendorf 5420 microcentrifuge, standard FA-24×2 rotor) for 5 min at 4^◦^C, and quantified with the Pierce BCA Protein Assay Kit (Thermo Fisher Scientific, cat. no. 23225).

Lysates (500 *µ*g) were pre-cleared overnight at 4^◦^C with 5 *µ*L rabbit IgG isotype-control antibody (5 mg/mL, 25 *µ*g, Novus Biologicals, cat. no. NB810-56910-10mg) and 100 *µ*L Protein G PLUS-Agarose bead slurry (25% v/v, 0.5 mL agarose per 2 mL, Santa Cruz Biotechnology, cat. no. sc-2002) with 6 h rotation, then incubated overnight with 15 *µ*L anti-HSP90AB1 antibody (Abcam, cat. no. ab203085) and captured on 100 *µ*L of the same protein G agarose bead slurry (6 h). After four detergent-free washes (20 mM Tris base, 150 mM NaCl, 1 mM EDTA) and confirmation by Coomassie staining and immunoblotting, we subjected eluates (≈90 *µ*L) and matched lysates to on-bead trypsin digestion and label-free DIA proteomics at the IDeA National Resource for Quantitative Proteomics (UAMS). Two-sided *t*-tests and log_2_ fold changes across IP-versus-lysate and inter-cohort contrasts identified 92 HSP90*β*-associated proteins, including 29 absent from Hsp90Int (Picard), STRING, and BioGRID (20, 35, 43).

### Neighborhood corpus geometry, reference retrieval, and calibration

Neighborhood operators act on frozen Synteract vectors *v_p_* and mean-pooled ESMC-6B embeddings *h_p_* without retraining (19). Against a same-taxon background corpus *C*, letting *µ_a_* and *σ_a_* denote the mean and standard deviation of *s*(*a*, *c*) over *c* ∈ *C* and *r_k_*(*a*) the mean top-*k* score, Stage 1 computes symmetric corpus *z*-scoring, partial CSLS (*α* ∈ [0.20, 0.35]), and softmax-weighted two-hop diffusion as

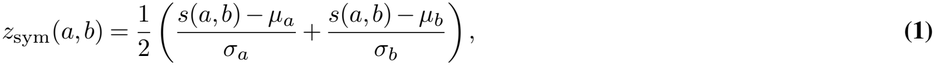

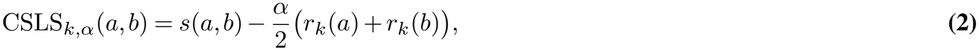

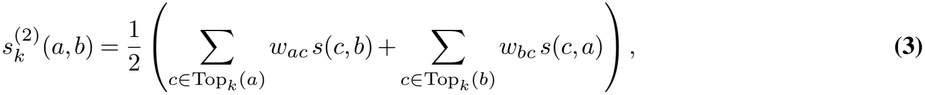

with *w_ac_* = softmax*_c_*_∈Top_*_k_*_(_*_a_*_)_(*s*(*a*, *c*)) (45).

In Stage 2, each reference protein *r* with known positive partners *P*_+_(*r*) is summarized once offline by its mean unit-normalized partner vector 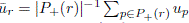. Aggregating top-*k* reference neighbors of each query into 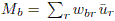 (excluding exact query pairs and, where specified, same-family or same-organism proteins) reduces 1-hop positive-only bank retrieval to one matrix product, 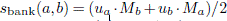. For unseen pathogens, asymmetric host-bank mimicry queries only host *h*’s human positive partners *P*_+_(*h*) (912,514 human PPIs across 20,729 proteins, zero viral proteins), 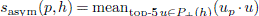

In Stage 3, all XGBoost (version 3.4.1) GBDTs, linear blends, and reference-metric rerankers fit strictly on unseen validation splits under homology-cluster-grouped 5-fold cross-validation (or 10-fold (^5^_2_) pair-block C3 folds on dense graphs), with locked models and thresholds scored once on test splits and 95% intervals from 200 cluster bootstraps. Shortcut audits fit 5-fold GBDTs predicting scores from the 12 metadata features to measure *R*^2^ and metadata-removed residual PR AUC. Inductive Venn-Abers calibration yields probability intervals [*p*_0_, *p*_1_] adjusted for prevalence shift via logit(*p*_adj_) = logit(*p*) + logit(*π*_target_) − logit(*π*_cal_), paired with split conformal sets (*α* = 0.10) and out-of-reference cosine closeness *c*_ref_ for abstention (47, 48).

## Use of large language models

Large language model agents (Claude, Anthropic, and Gemini, Google) assisted with coding, job execution, figure generation, and drafting under author supervision, while the authors designed the study, verified every reported metric against source records, and take full responsibility for all claims. Abstract extraction is documented above (Methods).

## DATA AND CODE AVAILABILITY

All datasets, splits, and evaluation tables generated in this study are publicly available on the Hugging Face Hub in the Synteract dataset repository, including the unified 4,167-species interaction corpus, held-out gold and leak splits, dated temporal splits and dating tables, the 20-condition control-ladder tables, hyperparameter search records, loss-control readings, cardiac HSP90*β* IP-MS summary tables and proteome rankings, and the 131 unrecorded post-cutoff literature pairs. Curated source benchmarks and reference databases are gathered in the Synthyra PPI Datasets collection (including Bernett v1, Bernett v2, BioGRID 5.0.253, Negatome, PINDER, and STRING v12 sequences).

All training, data-curation, evaluation, and figure-generation code is publicly available on GitHub at Gleghorn-Lab/PPI. All released Synteract model checkpoints, configurations, and training logs, including the Rigorous, Dated Rigorous, Generalized, and ESMC-600M releases, pair-loss variants, benchmark-specific models, human proteome vector caches, and control-ladder checkpoints, are publicly available on the Hugging Face Hub in the Synteract model repository.

## AUTHOR CONTRIBUTIONS

LH, JPG, and CKL conceived the study. LH designed the model architecture, objective, searches, and training code, curated the corpus, held-out test, and temporal split, and built evaluation pipelines with NR and TP assistance. RR performed cardiac HSP90*β* immunoprecipitation, sample preparation, and DIA proteomics submission with SS and HE, under wet-lab supervision and clinical-tissue access from CKL. RR, SS, HE, and CKL analyzed IP-MS data, LH and RR cross-walked IP-MS partners against Synteract predictions, and LH and JPG analyzed model results. LH and JPG wrote the manuscript, all authors reviewed and edited it, JPG and CKL supervised the work, and LH, JPG, and CKL acquired funding to support the work.

## ACKNOWLEDGEMENTS

This work was partly supported by the University of Delaware Graduate College through the Unidel Distinguished Graduate Scholar Award (LH), a postdoctoral fellowship from the Institute for Engineering Driven Health at the University of Delaware and the National Science Foundation Accelerating Research Translation program 2331440 (LH), and the National Institutes of Health through NIGMS T32GM142603 (LH, NR), R01HL133163 (JPG), and R01HL178817 (JPG, CKL). We gratefully thank Drs. Luisa Mestroni and Matthew RG Taylor for providing the human cardiac tissues through the University of Colorado Biobank. Mass spectrometry was performed at the IDeA National Resource for Quantitative Proteomics core (UAMS) with technical guidance from Samuel Mackintosh, PhD. Preliminary mass-spectrometry workflow validation was performed at the Johns Hopkins University Mass Spectrometry Core. We thank Andre Cornman and the FlashPPI authors for sending us the raw results on the *E. coli* holdout set for comparison (8).

## Supplementary Material

**Fig. S1.**
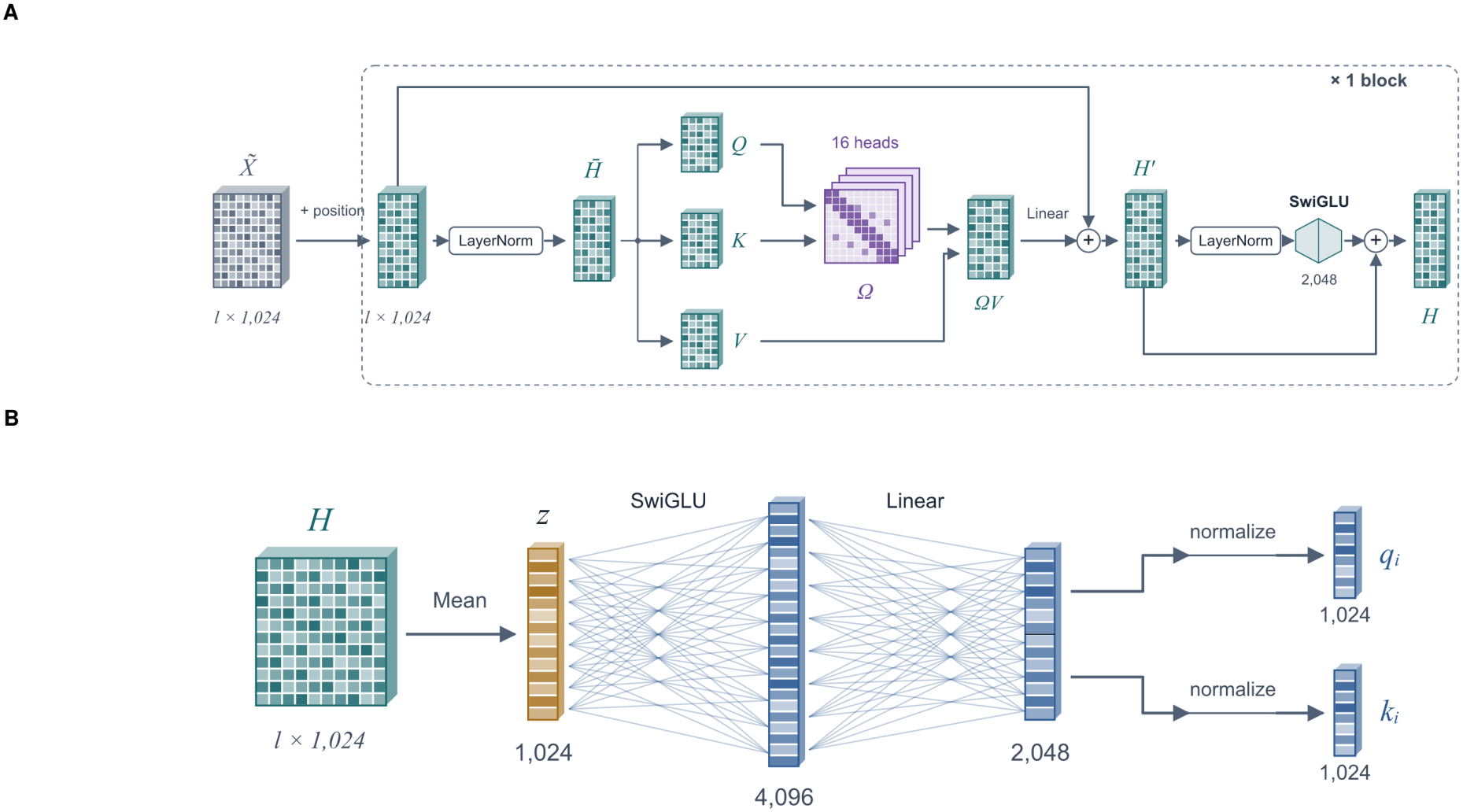
Transformer block and output head of the combined Synteract tower. Architecture details expanding the single-tower overview in **Fig. 1**. **(A)** One pre-norm attention block of width 1,024 over the fused residue tokens with sinusoidal positional encodings, comprising a layer norm, 16 heads of width 64, a linear projection, a residual connection, a second layer norm, a SwiGLU feed-forward layer of width 2,048, and a residual connection. **(B)** Mean pooling of output tokens into *z* (1,024 units), a SwiGLU output MLP (4,096 hidden units) producing the 2,048-unit representation, and independent unit normalization of the 1,024-unit query (*q_i_*) and key (*k_i_*) halves, which score any pair (*i*, *j*) via *s_ij_* = γ(*q_i_ · k_j_*+ *q_j_· k_i_*)*/*2 + β. This combined configuration merges the selections of our three hyperparameter searches (Methods) from the unified search space in **Supplementary Table S25**.

**Fig. S2.**
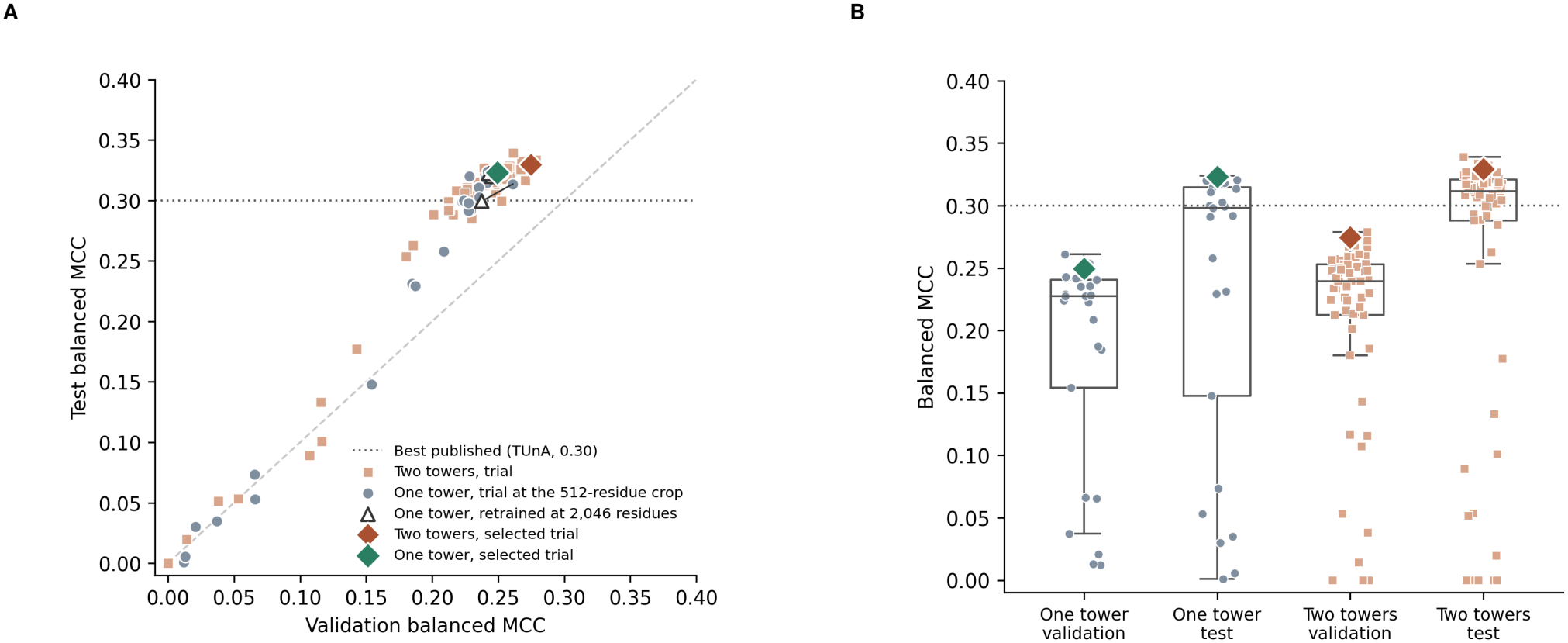
Test balanced MCC follows validation balanced MCC across the hyperparameter searches on Bernett v1, with one tower and with two. Each point is one completed trial, evaluated at the checkpoint and threshold selected on its validation split (15). Circles are the 25 trials of the one-tower search at the 512-residue crop, every one of which that trained scores higher on the test than on validation, with the selected trial as a green diamond and the three uncropped retrained trials as hollow triangles, each joined to its cropped search result. Squares are the 62 trials of a search over a two-tower variant (Supplementary Note 1), which keeps two vectors per protein and was trained on the representations of a different protein language model, with the trial selected by its validation objective as a brown diamond (0.330 on the test, the best trial reaching 0.339). The dotted line is TUnA’s 0.30, the best balanced MCC published for an interaction model on this benchmark (5). (A) Test against validation balanced MCC, with the identity in gray. (B) Validation and test balanced MCC of each search as strips over box plots. The values at the crop are those of the search and not of the final runs (Supplementary Table S26).

**Table S1.**
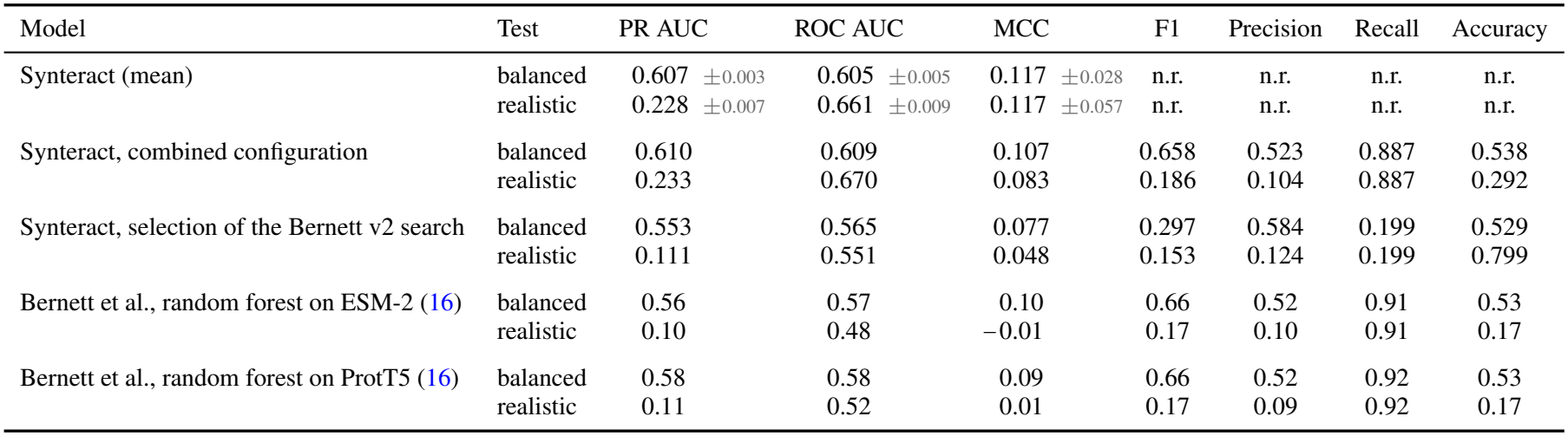
On Bernett v2 Synteract exceeds the benchmark’s own models on the balanced test and on the realistic test. Every metric that the benchmark’s paper reports, on the balanced test and on the realistic test, where one pair in eleven is positive and chance for PR AUC is 0.09. The rows of Bernett et al. are the random forests on ESM-2 and on ProtT5 embeddings that their paper reports for the same split and sampler (3, 16, 32). Synteract reports mean *±* SD of the combined contrastive configuration (balanced MCC 0.117 *±* 0.028 on balanced and 0.182 *±* 0.040 on realistic, rising to 0.248 *±* 0.002 realistic PR AUC with *z*_sym_ and 0.249 *±* 0.004 with neighborhood combination), beside the full operating-point breakdown and the pair-loss search selection (**Supplementary Table S27**, Methods). MCC is computed at each test’s own share of positives as in Bernett et al. (unbalanced MCC on realistic), whereas Table 1**B** reports balanced MCC across all newly evaluated models.

| Model | Test | PR AUC | ROC AUC | MCC | F1 | Precision | Recall | Accuracy |
|---|---|---|---|---|---|---|---|---|
| Synteract (mean) | balanced | 0.607 ±0.003 | 0.605 ±0.005 | 0.117 ±0.028 | n.r. | n.r. | n.r. | n.r. |
|  | realistic | 0.228 ±0.007 | 0.661 ±0.009 | 0.117 ±0.057 | n.r. | n.r. | n.r. | n.r. |
| Synteract, combined configuration | balanced | 0.610 | 0.609 | 0.107 | 0.658 | 0.523 | 0.887 | 0.538 |
|  | realistic | 0.233 | 0.670 | 0.083 | 0.186 | 0.104 | 0.887 | 0.292 |
| Synteract, selection of the Bernett v2 search | balanced | 0.553 | 0.565 | 0.077 | 0.297 | 0.584 | 0.199 | 0.529 |
|  | realistic | 0.111 | 0.551 | 0.048 | 0.153 | 0.124 | 0.199 | 0.799 |
| Bernett et al., random forest on ESM-2 (16) | balanced | 0.56 | 0.57 | 0.10 | 0.66 | 0.52 | 0.91 | 0.53 |
|  | realistic | 0.10 | 0.48 | –0.01 | 0.17 | 0.10 | 0.91 | 0.17 |
| Bernett et al., random forest on ProtT5 (16) | balanced | 0.58 | 0.58 | 0.09 | 0.66 | 0.52 | 0.92 | 0.53 |
|  | realistic | 0.11 | 0.52 | 0.01 | 0.17 | 0.09 | 0.92 | 0.17 |

**Table S2.** Trained on FlashPPI’s own training split, validation-selected Synteract exceeds FlashPPI on its *E. coli* K12 test. Every number is computed on the same 65,647 pairs (650 positives, 64,997 degree-preserving negatives). Both Synteract columns report means *±* SD trained with checkpoints selected strictly on validation PR AUC (zero test-set stopping) on FlashPPI’s pair-decontaminated training split (+0.208 PR AUC and +0.037 ROC AUC over FlashPPI) and on the stricter per-protein no-relatives split (zero 30%-identity training relatives of test proteins), beside within-class partner-shuffled scores and FlashPPI scored from the raw author-supplied predictions (with 0.34 PR AUC separately announced for FlashPPI 2) (8, 27). Public Hub weights for FlashPPI and FlashPPI 2 include *E. coli* K12 in training (0.967 and 0.963 PR AUC on this split), confirming that Table 1**C** must retain the authors’ held-out predictions. At the optimistic best threshold on the test itself, Synteract reaches 0.671 *±* 0.008 balanced MCC (0.566 *±* 0.026 with no relatives) against 0.581 for FlashPPI (Methods).

| Metric | Synteract | Synteract (no relatives) | Partner-shuffled | FlashPPI |
|---|---|---|---|---|
| PR AUC | 0.501 ±0.012 | 0.308 ±0.020 | 0.010 ±0.000 | 0.293 |
| ROC AUC | 0.899 ±0.003 | 0.845 ±0.013 | 0.484 ±0.007 | 0.862 |
| Balanced MCC | 0.615 ±0.009 | 0.511 ±0.020 | 0.031 ±0.008 | 0.329 |

**Table S3.** Standardized control suite across Bernett v1, Bernett v2, FlashPPI *E. coli*, and human–SARS-CoV-2. Every control was trained and selected strictly on each benchmark’s own training and validation splits (Methods). Metadata fits 12 pair features (shared taxon, degree and length sums and differences, GO biological-process, molecular-function, and cellular-component Jaccard and annotation indicators, and self-pair) with logistic regression or GBDT chosen on validation, beside a degree-and-length ablation removing taxon and GO. Neural controls report mean *±* SD for a 256-wide symmetric One-hot amino-acid-composition MLP, a randomly initialized ESMC-300 encoder, Gaussian Random vectors, and a fixed layer-60 frozen ESMC-6B pairwise MLP probe (omitted on the 1M-sequence bacterial *E. coli* pools). Balanced MCC and native-prevalence unbalanced MCC are evaluated at each model’s validation threshold.

| Benchmark | Control | ROC AUC | PR AUC | Balanced MCC | Unbal. MCC |
|---|---|---|---|---|---|
| Bernett v1 (52,048 pairs) | Metadata (logistic) | 0.669 | 0.679 | 0.238 | 0.238 |
|  | Metadata (degree + length) | 0.536 | 0.536 | 0.055 | 0.055 |
|  | ESMC-6B probe (layer 60) | 0.659 ±0.003 | 0.674 ±0.002 | 0.224 ±0.008 | 0.224 |
|  | ESMC-300 random init | 0.618 ±0.003 | 0.623 ±0.001 | 0.159 ±0.003 | 0.159 |
|  | One-hot | 0.608 ±0.001 | 0.615 ±0.001 | 0.160 ±0.003 | 0.160 |
|  | Random vectors | 0.499 ±0.002 | 0.500 ±0.003 | −0.001 ±0.001 | −0.001 |
| Bernett v2 balanced (112,402 pairs) | Metadata (GBDT) | 0.627 | 0.611 | 0.229 | 0.229 |
|  | Metadata (degree + length) | 0.518 | 0.521 | 0.025 | 0.025 |
|  | ESMC-6B probe (layer 60) | 0.578 ±0.006 | 0.562 ±0.005 | 0.109 ±0.014 | 0.109 |
|  | One-hot | 0.555 ±0.001 | 0.553 ±0.001 | 0.056 ±0.001 | 0.056 |
|  | ESMC-300 random init | 0.541 ±0.008 | 0.542 ±0.008 | 0.059 ±0.003 | 0.059 |
|  | Random vectors | 0.503 ±0.012 | 0.504 ±0.009 | −0.002 ±0.009 | −0.002 |
| Bernett v2 realistic (618,211 pairs) | Metadata (GBDT) | 0.475 | 0.113 | −0.185 | −0.157 |
|  | Metadata (degree + length) | 0.474 | 0.088 | 0.016 | 0.011 |
|  | ESMC-6B probe (layer 60) | 0.557 ±0.003 | 0.102 ±0.002 | 0.090 ±0.016 | 0.050 |
|  | One-hot | 0.565 ±0.006 | 0.109 ±0.002 | 0.039 ±0.003 | 0.025 |
|  | ESMC-300 random init | 0.541 ±0.005 | 0.102 ±0.003 | 0.057 ±0.009 | 0.033 |
|  | Random vectors | 0.487 ±0.013 | 0.087 ±0.003 | −0.003 ±0.005 | −0.002 |
| FlashPPI *E. coli* (65,647 pairs) | Metadata (logistic) | 0.789 | 0.417 | −0.049 | −0.010 |
|  | Metadata (degree + length) | 0.516 | 0.012 | 0.025 | 0.004 |
|  | One-hot | 0.750 ±0.002 | 0.037 ±0.001 | 0.330 ±0.007 | 0.061 |
|  | ESMC-300 random init | 0.738 ±0.003 | 0.041 ±0.003 | 0.313 ±0.014 | 0.057 |
|  | Random vectors | 0.500 ±0.002 | 0.010 ±0.000 | 0.008 ±0.020 | 0.002 |
| *E. coli* no-relatives (65,647 pairs) | Metadata (logistic) | 0.770 | 0.424 | −0.124 | −0.043 |
|  | Metadata (degree + length) | 0.518 | 0.010 | 0.020 | 0.003 |
|  | One-hot | 0.751 ±0.004 | 0.036 ±0.002 | 0.332 ±0.005 | 0.061 |
|  | ESMC-300 random init | 0.736 ±0.006 | 0.041 ±0.001 | 0.292 ±0.010 | 0.051 |
|  | Random vectors | 0.497 ±0.017 | 0.010 ±0.001 | −0.004 ±0.012 | −0.001 |
| Human–SARS-CoV-2 (18,301 pairs) | Metadata (GBDT) | 0.359 | 0.011 | 0.008 | 0.002 |
|  | Metadata (degree + length) | 0.504 | 0.020 | 0.095 | 0.030 |
|  | ESMC-6B probe (layer 60) | 0.472 ±0.016 | 0.015 ±0.000 | −0.020 ±0.016 | −0.005 |
|  | One-hot | 0.525 ±0.004 | 0.017 ±0.000 | 0.009 ±0.016 | 0.002 |
|  | ESMC-300 random init | 0.511 ±0.028 | 0.015 ±0.001 | 0.024 ±0.038 | 0.007 |
|  | Random vectors | 0.445 ±0.023 | 0.013 ±0.001 | 0.000 ±0.000 | 0.000 |

**Table S4.**
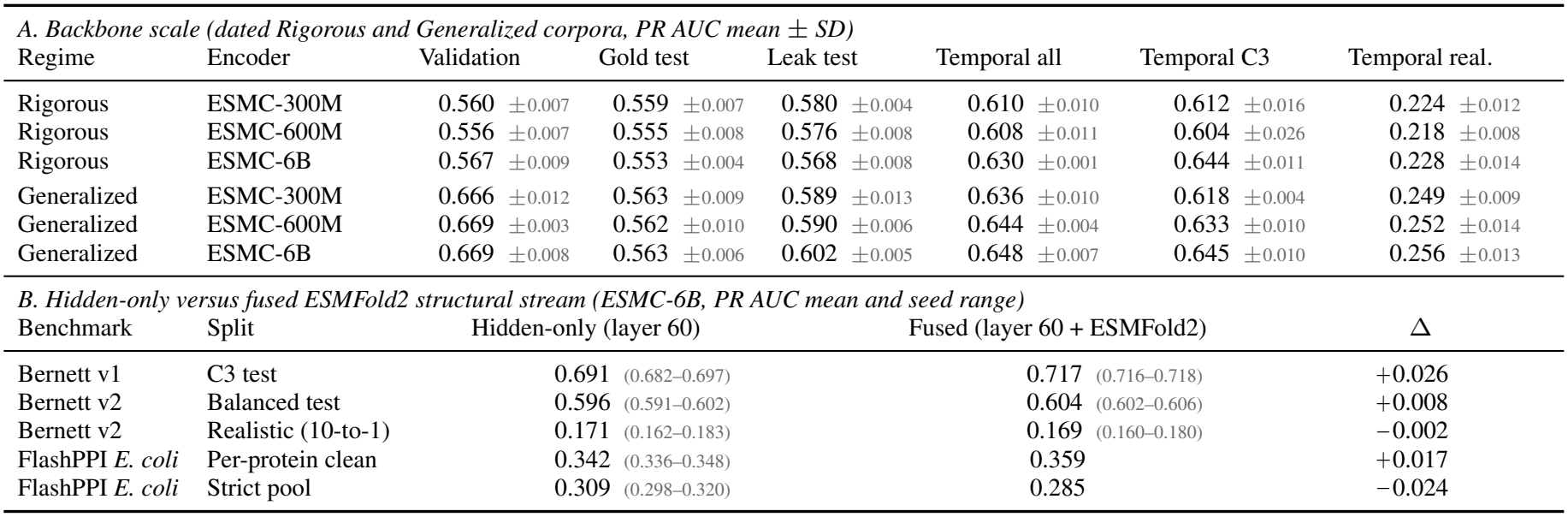
Ablations across frozen ESMC backbone scale and structural-stream fusion. Top block compares frozen ESMC-300M (layer 23), ESMC-600M, and ESMC-6B (layer 60) under a fixed union head on the dated Rigorous and Generalized corpora (PR AUC mean *±* SD, where Rigorous temporal rows are upper readings because 1,419 temporal positives overlap Rigorous training at all three sizes, whereas Generalized and gold rows have zero overlap) (19). Held-out gold C3 remains within one seed spread across all three encoder sizes, while ESMC-6B adds 0.01 to 0.03 PR AUC on unseen temporal C3 pairs. Bottom block compares PR AUC (mean and range) with and without the 256-unit ESMFold2 structural stream under matched in-batch contrastive objectives on Bernett v1, Bernett v2, and per-protein or strict decontaminated FlashPPI *E. coli* (bag-of-residues raw layer-60 model versus fused retrieval path on Bernett or final one-tower model on *E. coli*) (8, 15, 16, 23).

| *A. Backbone scale (dated Rigorous and Generalized corpora, PR AUC mean ± SD)* |  |  |  |  |  |  |  |
| Regime | Encoder | Validation | Gold test | Leak test | Temporal all | Temporal C3 | Temporal real. |
|---|---|---|---|---|---|---|---|
| Rigorous | ESMC-300M | 0.560 ±0.007 | 0.559 ±0.007 | 0.580 ±0.004 | 0.610 ±0.010 | 0.612 ±0.016 | 0.224 ±0.012 |
| Rigorous | ESMC-600M | 0.556 ±0.007 | 0.555 ±0.008 | 0.576 ±0.008 | 0.608 ±0.011 | 0.604 ±0.026 | 0.218 ±0.008 |
| Rigorous | ESMC-6B | 0.567 ±0.009 | 0.553 ±0.004 | 0.568 ±0.008 | 0.630 ±0.001 | 0.644 ±0.011 | 0.228 ±0.014 |
| Generalized | ESMC-300M | 0.666 ±0.012 | 0.563 ±0.009 | 0.589 ±0.013 | 0.636 ±0.010 | 0.618 ±0.004 | 0.249 ±0.009 |
| Generalized | ESMC-600M | 0.669 ±0.003 | 0.562 ±0.010 | 0.590 ±0.006 | 0.644 ±0.004 | 0.633 ±0.010 | 0.252 ±0.014 |
| Generalized | ESMC-6B | 0.669 ±0.008 | 0.563 ±0.006 | 0.602 ±0.005 | 0.648 ±0.007 | 0.645 ±0.010 | 0.256 ±0.013 |
| *B. Hidden-only versus fused ESMFold2 structural stream (ESMC-6B, PR AUC mean and seed range)* |  |  |  |  |  |  |  |
| Benchmark | Split | Hidden-only (layer 60) |  | Fused (layer 60 + ESMFold2) |  |  | Δ |
| Bernett v1 | C3 test | 0.691 (0.682–0.697) |  | 0.717 (0.716–0.718) |  |  | +0.026 |
| Bernett v2 | Balanced test | 0.596 (0.591–0.602) |  | 0.604 (0.602–0.606) |  |  | +0.008 |
| Bernett v2 | Realistic (10-to-1) | 0.171 (0.162–0.183) |  | 0.169 (0.160–0.180) |  |  | −0.002 |
| FlashPPI *E. coli* | Per-protein clean | 0.342 (0.336–0.348) |  | 0.359 |  |  | +0.017 |
| FlashPPI *E. coli* | Strict pool | 0.309 (0.298–0.320) |  | 0.285 |  |  | −0.024 |

**Table S5.** ESMC-600M general releases match or track ESMC-6B counterparts across held-out and temporal splits. Both ESMC-600M releases train the identical 30.2M-parameter Synteract tower on the pre-cutoff Dated Rigorous and Generalized pools (zero temporal test overlap), shown beside ESMC-6B means for direct comparison (Methods) (19).

| Model | Gold C3 PR | Gold real. PR | Leak PR | Temp. all PR (ROC) | Temp. C3 PR | Temp. real. PR (ROC) |
|---|---|---|---|---|---|---|
| Dated Rigorous, ESMC-600M | 0.562 | 0.227 | 0.580 | 0.642 (0.664) | 0.660 | 0.240 (0.712) |
| Dated Rigorous, ESMC-6B | 0.554 | 0.200 | 0.548 | 0.621 (0.642) | 0.632 | 0.218 (0.692) |
| Generalized, ESMC-600M | 0.573 | 0.241 | 0.606 | 0.636 (0.685) | 0.631 | 0.251 (0.766) |
| Generalized, ESMC-6B | 0.608 | 0.304 | 0.618 | 0.643 (0.692) | 0.630 | 0.260 (0.774) |

**Table S6.**
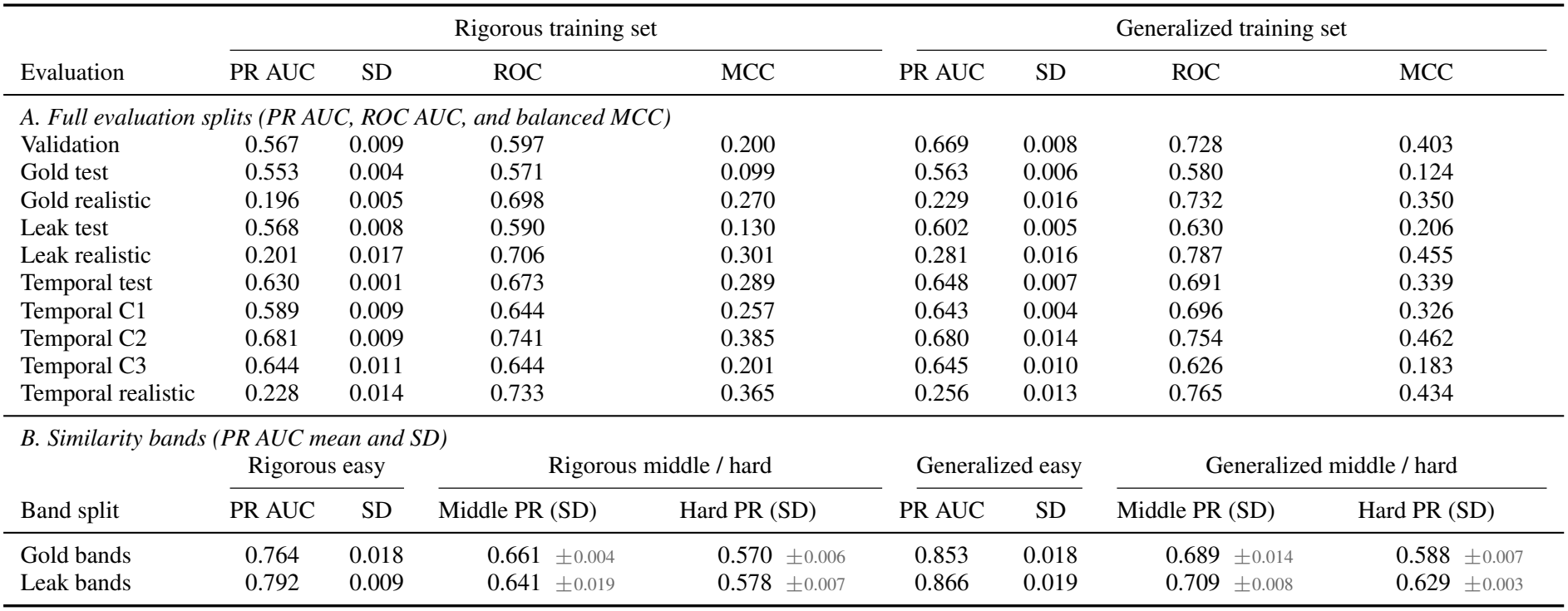
The spread between seeds, from a deeper variant. Mean PR AUC *±* SD, alongside mean ROC AUC and balanced MCC on all full-metric splits (top block) and PR AUC *±* SD on similarity bands where only PR AUC was logged (bottom block), for the two-block variant trained on each corpus (Methods).

**Table S7.** The controls of the sampler lower the share of the score that pair metadata explains, and the gain of the post hoc correction falls with it. The 20 runs of the ladder (Supplementary Table S8). Linear *R*^2^ is the variance share of held-out scores explained by least-squares regression on eleven pair features, and tree *R*^2^ is the out-of-fold *R*^2^ of gradient-boosted trees on the same features. Post-hoc Δ PR AUC is the change after subtracting the unlabeled validation-fitted linear metadata score, with 95% protein-bootstrap confidence intervals (1,000 replicates), and the final column gives corrected leak-test PR AUC. Across all 20 runs, post-hoc gain and linear *R*^2^ on the leak test correlate at *r* = 0.65.

|  | Linear *R*<sup>2</sup> |  | Tree *R*<sup>2</sup> | Gold post-hoc |  | Leak post-hoc |  | Leak |
| Run | Gold | Leak | Leak | Δ PR | 95% CI | Δ PR | 95% CI | corrected |
|---|---|---|---|---|---|---|---|---|
| *Multi-species ladder, one control added at each step* |  |  |  |  |  |  |  |  |
| none (naive) | 0.32 | 0.32 | 0.55 | −0.014 | (−0.025, −0.003) | +0.031 | (+0.015, +0.046) | 0.567 |
| + sequence | 0.43 | 0.48 | 0.65 | −0.008 | (−0.020, +0.005) | +0.037 | (+0.019, +0.058) | 0.588 |
| + structure | 0.39 | 0.42 | 0.60 | −0.013 | (−0.025, 0.000) | +0.014 | (0.000, +0.030) | 0.523 |
| + taxon | 0.39 | 0.40 | 0.55 | −0.009 | (−0.019, +0.001) | +0.033 | (+0.019, +0.047) | 0.536 |
| + degree | 0.25 | 0.34 | 0.51 | −0.005 | (−0.012, +0.002) | +0.031 | (+0.017, +0.044) | 0.549 |
| + GO | 0.07 | 0.16 | 0.31 | −0.008 | (−0.014, −0.002) | +0.009 | (−0.001, +0.019) | 0.554 |
| *Human ladder, one control added at each step* |  |  |  |  |  |  |  |  |
| none (naive) | 0.42 | 0.53 | 0.67 | +0.002 | (−0.007, +0.012) | +0.053 | (+0.037, +0.068) | 0.600 |
| + sequence | 0.39 | 0.52 | 0.67 | +0.001 | (−0.008, +0.011) | +0.043 | (+0.029, +0.058) | 0.573 |
| + structure | 0.27 | 0.40 | 0.55 | −0.007 | (−0.014, 0.000) | +0.010 | (−0.001, +0.021) | 0.537 |
| + degree | 0.16 | 0.37 | 0.51 | −0.003 | (−0.010, +0.005) | +0.017 | (+0.007, +0.028) | 0.522 |
| + GO | 0.16 | 0.16 | 0.37 | 0.000 | (−0.005, +0.004) | +0.006 | (0.000, +0.013) | 0.516 |
| *Variants at full rigor* |  |  |  |  |  |  |  |  |
| structure control removed | 0.09 | 0.09 | 0.34 | −0.006 | (−0.010, 0.000) | +0.018 | (+0.010, +0.026) | 0.594 |
| GO matched on cellular component alone | 0.13 | 0.32 | 0.47 | −0.013 | (−0.022, −0.006) | +0.023 | (+0.008, +0.037) | 0.562 |
| GO matched on process and function | 0.05 | 0.12 | 0.27 | −0.010 | (−0.016, −0.004) | +0.001 | (−0.009, +0.010) | 0.558 |
| positives direct and structural only | 0.19 | 0.22 | 0.36 | −0.008 | (−0.013, −0.003) | +0.004 | (−0.004, +0.011) | 0.535 |
| positives plus co-complex | 0.10 | 0.19 | 0.35 | −0.003 | (−0.008, +0.001) | +0.026 | (+0.018, +0.033) | 0.529 |
| positives plus physical leads | 0.04 | 0.08 | 0.29 | −0.005 | (−0.012, +0.002) | +0.023 | (+0.011, +0.035) | 0.558 |
| positives plus IntAct below the gate | 0.04 | 0.07 | 0.27 | −0.003 | (−0.006, 0.000) | +0.011 | (+0.005, +0.016) | 0.548 |
| human ladder, structure control removed | 0.11 | 0.11 | 0.32 | −0.006 | (−0.011, −0.001) | +0.015 | (+0.007, +0.024) | 0.561 |
| human ladder, positives direct and structural only | 0.25 | 0.30 | 0.45 | −0.003 | (−0.007, 0.000) | +0.007 | (+0.001, +0.014) | 0.545 |

**Table S8.**
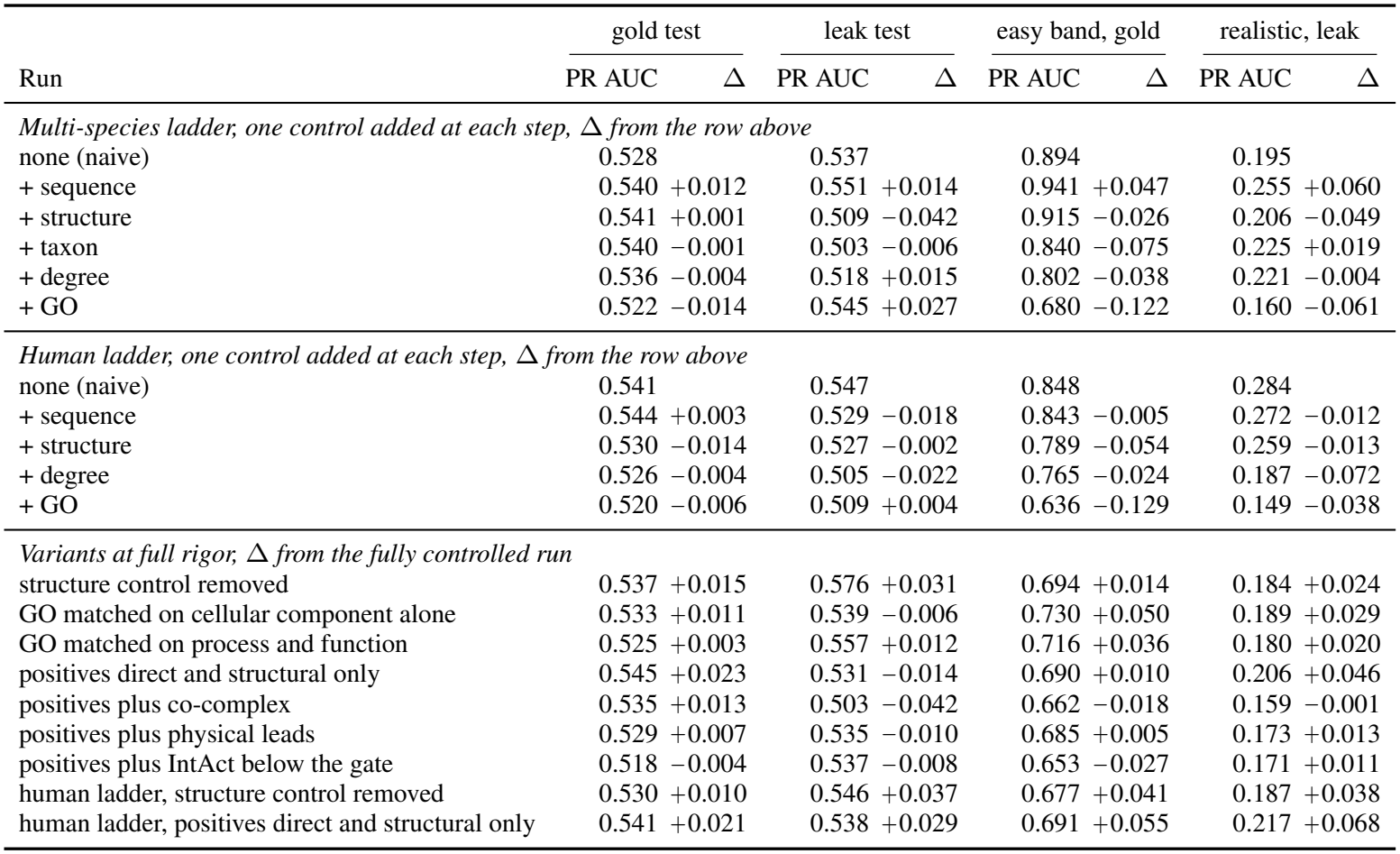
The ladder in full. PR AUC of every run at 10% of its positives with the recipe of the Rigorous model (the contrastive loss over batches of 256 pairs) on ESMC-6B, on the gold and leak tests, the easy band of the gold test and the realistic test of the leak test, and beside each value its change Δ from the row above within a ladder, or from the fully controlled run (the last run of the human ladder for the human variants) (19). The spread across seeds on the gold and leak tests is about 0.015 (from the replicated deeper variant with this encoder), so a Δ within it on those tests is not a step. Each run selected its checkpoint by validation patience over three epochs, and the fully controlled runs selected within their first epoch.

**Fig. S3.**
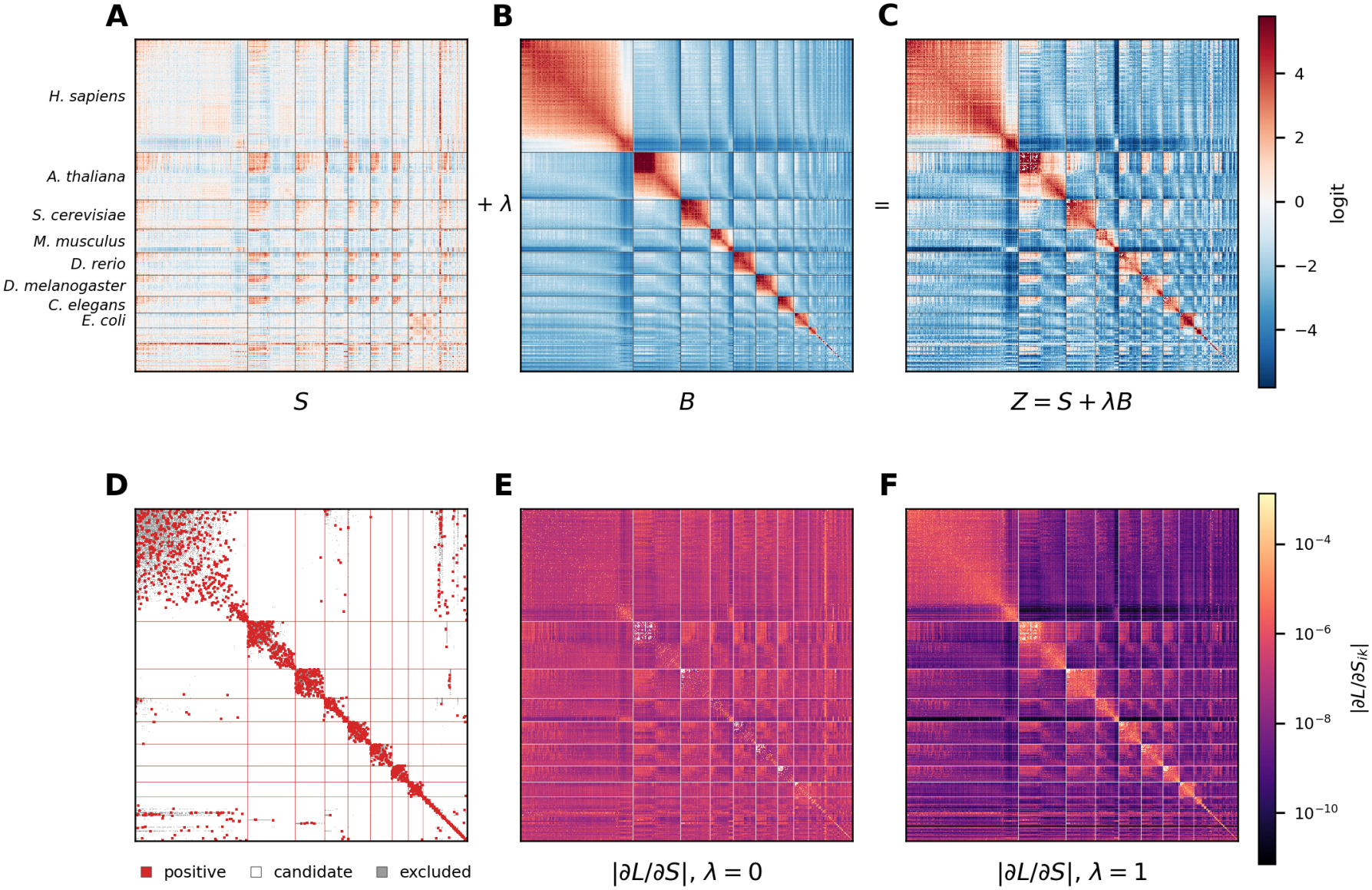
A frozen metadata network inside the loss moves the gradient onto the negatives that only sequence can separate. One training batch of the conditional recipe on the Rigorous training set (1,024 positive pairs over 1,734 proteins), with taxa as blocks and proteins ordered by degree within a taxon. **(A)** The model’s scores *S*. **(B)** The scores *B* of the metadata network, computed from pair features alone, with the taxon feature carrying the most (a standard deviation of 1.69 logits across candidates, compared with 0.67 for GO overlap and 0.60 for degree). **(C)** The sum on which the loss is computed, *Z* = *S* + λ*B* at λ = 1, on the color scale of A and B. **(D)** The mask of the batch, with positives in red and the entries excluded from the loss in gray. Every other entry is a candidate negative, and 15% of the candidates share the anchor’s taxon. **(E, F)** The magnitude of the gradient on the model’s scores without the metadata network (E) and with it (F), on one logarithmic scale. Without the network, 89% of the gradient on candidates falls on cross-taxon entries, and with it 18% (Methods).

**Table S9.** Controls in the loss lower a model’s reliance on metadata without raising its accuracy, and a correction after training raises the leak test. PR AUC as the mean of three runs of each training recipe on the Rigorous training set at a 512-residue crop (Methods), including residual-projection and metadata-variance penalty variants moved from the main text. Metadata share is the fraction of the variance of the leak-test scores that eleven metadata features of a pair explain. Corrected is the leak test after subtracting the metadata component of the scores, fitted on validation pairs without their labels. Every recipe, the Generalized training set, intervals, ROC AUC, and balanced MCC are in Supplementary Table S10.

| Training recipe | Gold test | Leak test | Metadata share | Leak test, corrected |
|---|---|---|---|---|
| Cluster sampler (the models’ recipe) | 0.560 | 0.573 | 0.31 | 0.596 |
| Conditional contrastive learning | 0.540 | 0.548 | 0.10 | 0.554 |
| Uniform sampler, no metadata network | 0.545 | 0.529 | 0.34 | 0.542 |
| Residual loss | 0.560 | 0.571 | 0.27 | 0.589 |
| Metadata penalty | 0.558 | 0.569 | 0.15 | 0.581 |

**Table S10.** Every recipe with a control in the loss on the two halves of the held-out test, with the share of its score that the pair features explain. Seed means of PR AUC, ROC AUC, and balanced MCC at the validation threshold on the gold test and the leak test, of PR AUC on the easy band of each half, and of the linear and boosted share of the variance of the score on each half (least-squares *R*^2^ and five-fold out-of-fold gradient-boosted tree *R*^2^ on the eleven pair features). Every recipe runs at a 512-residue crop on the training set named (Methods). When seeds and test proteins are both resampled, three differences from the cluster sampler reach zero, namely the cluster sampler with the metadata network on both halves (*−*0.029 to +0.008 and *−*0.032 to +0.008), the annealed weight on the gold test (*−*0.027 to 0.000), and the conditional recipe on the Generalized training set on the gold test (*−*0.037 to 0.000). Unreplicated runs on the Generalized training set behave as their Rigorous counterparts and are not tabulated.

|  | the gold test |  |  | the leak test |  |  | easy band |  | linear share |  | boosted share |  |
| Recipe | PR | ROC | MCC | PR | ROC | MCC | gold | leak | gold | leak | gold | leak |
|---|---|---|---|---|---|---|---|---|---|---|---|---|
| *Rigorous training set* |  |  |  |  |  |  |  |  |  |  |  |  |
| cluster sampler | 0.560 | 0.560 | 0.082 | 0.573 | 0.575 | 0.099 | 0.811 | 0.819 | 0.28 | 0.31 | 0.39 | 0.50 |
| Conditional, λ = 1 | 0.540 | 0.544 | 0.060 | 0.548 | 0.561 | 0.072 | 0.732 | 0.743 | 0.14 | 0.10 | 0.27 | 0.33 |
| Conditional, λ = 0.5 | 0.541 | 0.544 | 0.044 | 0.527 | 0.539 | 0.052 | 0.859 | 0.827 | 0.24 | 0.26 | 0.36 | 0.48 |
| Conditional, λ annealed 1 to 0.5 | 0.546 | 0.549 | 0.074 | 0.545 | 0.558 | 0.075 | 0.784 | 0.790 | 0.16 | 0.15 | 0.28 | 0.37 |
| Conditional, metadata network without GO | 0.542 | 0.545 | 0.047 | 0.550 | 0.573 | 0.104 | 0.804 | 0.799 | 0.18 | 0.16 | 0.33 | 0.38 |
| Cluster sampler with the metadata network | 0.549 | 0.556 | 0.077 | 0.561 | 0.577 | 0.120 | 0.745 | 0.777 | 0.17 | 0.20 | 0.31 | 0.44 |
| Uniform sampler, no metadata network | 0.545 | 0.544 | 0.061 | 0.529 | 0.537 | 0.033 | 0.921 | 0.899 | 0.36 | 0.34 | 0.49 | 0.56 |
| Uniform sampler, residual | 0.538 | 0.536 | 0.051 | 0.532 | 0.539 | 0.044 | 0.806 | 0.783 | 0.30 | 0.35 | 0.46 | 0.52 |
| Uniform sampler, penalty | 0.539 | 0.540 | 0.043 | 0.517 | 0.523 | 0.022 | 0.903 | 0.871 | 0.32 | 0.34 | 0.46 | 0.54 |
| Cluster sampler, residual | 0.560 | 0.561 | 0.094 | 0.571 | 0.574 | 0.105 | 0.767 | 0.785 | 0.25 | 0.27 | 0.36 | 0.48 |
| Cluster sampler, penalty | 0.558 | 0.559 | 0.084 | 0.569 | 0.576 | 0.097 | 0.720 | 0.764 | 0.15 | 0.15 | 0.29 | 0.37 |
| *Generalized training set* |  |  |  |  |  |  |  |  |  |  |  |  |
| cluster sampler | 0.567 | 0.577 | 0.104 | 0.595 | 0.598 | 0.128 | 0.836 | 0.850 | 0.26 | 0.31 | 0.39 | 0.50 |
| Conditional, λ = 1 | 0.549 | 0.561 | 0.080 | 0.574 | 0.582 | 0.109 | 0.793 | 0.798 | 0.20 | 0.19 | 0.32 | 0.39 |

**Table S11.**
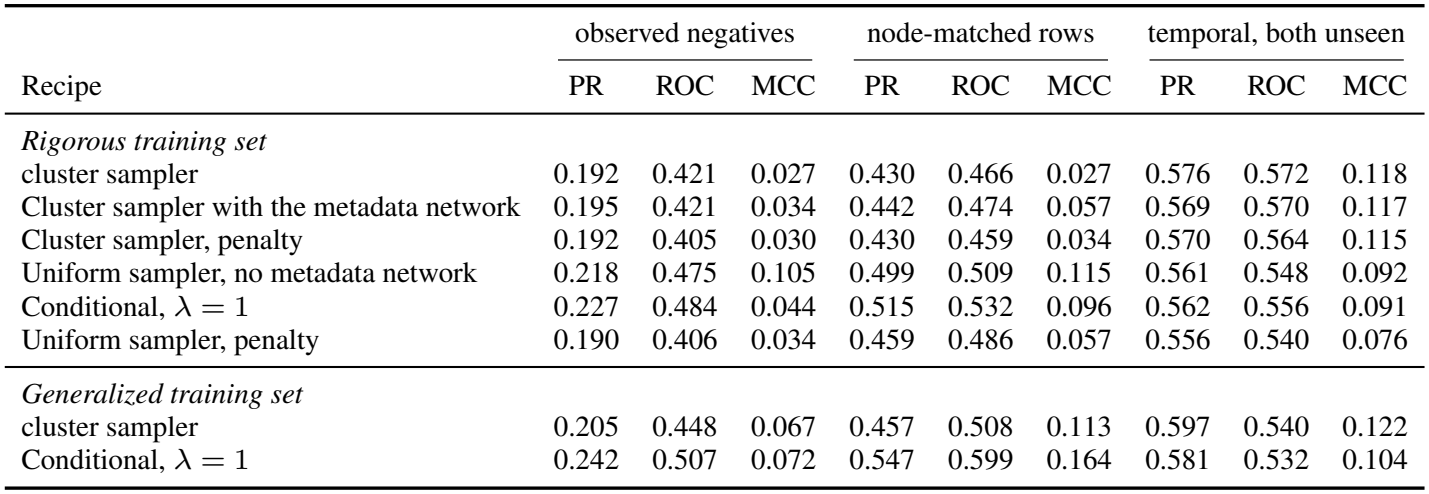
On observed negatives the recipes trained on uniform batches score near chance and the cluster sampler below it, with or without the metadata network, and no recipe differs on the unseen proteins of the temporal test. PR AUC, ROC AUC, and balanced MCC (seed means, raw on all pairs of each test) at a 512-residue crop (Methods). The observed negatives are the 6,000-pair set (1,415 positives) of Methods, the node-matched rows are its 1,628 pairs whose two proteins each appear with both labels, and the temporal stratum is the pairs of the temporal test with neither protein in the training split of the run (5,468 pairs on Rigorous and 1,719 on Generalized). Balanced MCC is at the optimistic best threshold on the test itself and is reported for completeness. Reflecting the Negatome PDB co-complex label conflict (56% of observed negatives share a solved complex without direct contact), the cluster-sampled Rigorous and Generalized models assign higher median post-sigmoid scores to BioGRID multi-validated positives (0.84 for Rigorous and 0.96 for Generalized) than to manual literature negatives (0.76 and 0.80), while scoring Negatome PDB same-complex non-contacting pairs highest (0.99 and 0.999) (34, 35).

**Table S12.**
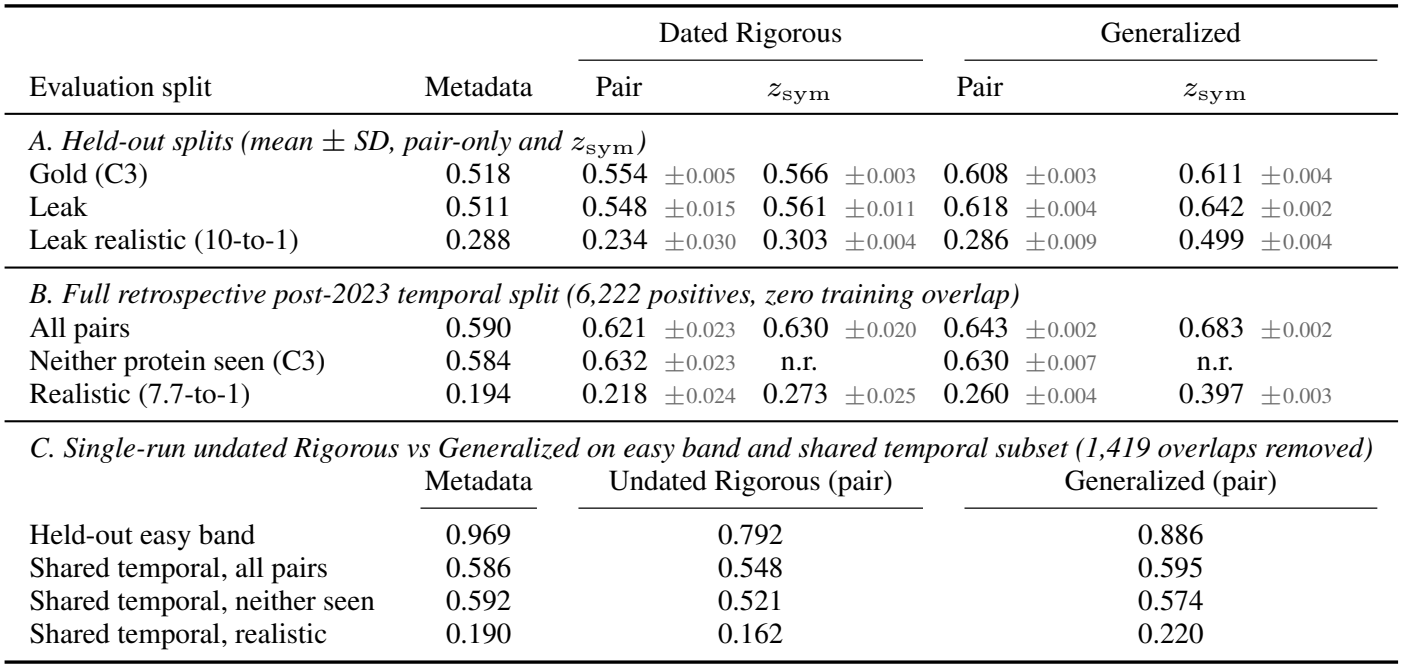
Benchmarking rigor and retrospective temporal utility favor different training regimes, and strict pre-cutoff dating lets Dated Rigorous surpass metadata on every full temporal split. PR AUC of Dated Rigorous (pre-cutoff training through August 2, 2022, zero temporal overlap) and Generalized models beside the sequence-blind metadata baseline (Fig. 2F, Methods). Top block evaluates matched held-out splits (gold C3, leak, and 10-to-1 leak realistic) under pair-only scoring and zero-training symmetric corpus *z*-scoring (*z*_sym_). Middle block evaluates both dated regimes against the metadata baseline on the full post-June 2023 temporal split (6,222 positives, zero overlap for either model, while validation-fitted degree-free GBDTs reach 0.825 temporal all, 0.843 temporal C3, and 0.607 temporal realistic on Generalized). Bottom block compares undated Rigorous and Generalized on the easy band and on the shared held-out temporal subset with undated Rigorous’s 1,419 overlaps removed and prevalence restored (Supplementary Tables S13 and S15).

|  |  | Dated Rigorous |  | Generalized |  |
| Evaluation split | Metadata | Pair | *z*<sub>sym</sub> | Pair | *z*<sub>sym</sub> |
|---|---|---|---|---|---|
| *A. Held-out splits (mean ± SD, pair-only and z<sub>sym</sub>)* |  |  |  |  |  |
| Gold (C3) | 0.518 | 0.554 ±0.005 | 0.566 ±0.003 | 0.608 ±0.003 | 0.611 ±0.004 |
| Leak | 0.511 | 0.548 ±0.015 | 0.561 ±0.011 | 0.618 ±0.004 | 0.642 ±0.002 |
| Leak realistic (10-to-1) | 0.288 | 0.234 ±0.030 | 0.303 ±0.004 | 0.286 ±0.009 | 0.499 ±0.004 |
| *B. Full retrospective post-2023 temporal split (6,222 positives, zero training overlap)* |  |  |  |  |  |
| All pairs | 0.590 | 0.621 ±0.023 | 0.630 ±0.020 | 0.643 ±0.002 | 0.683 ±0.002 |
| Neither protein seen (C3) | 0.584 | 0.632 ±0.023 | n.r. | 0.630 ±0.007 | n.r. |
| Realistic (7.7-to-1) | 0.194 | 0.218 ±0.024 | 0.273 ±0.025 | 0.260 ±0.004 | 0.397 ±0.003 |
| *C. Single-run undated Rigorous vs Generalized on easy band and shared temporal subset (1,419 overlaps removed)* |  |  |  |  |  |
|  | Metadata | Undated Rigorous (pair) |  | Generalized (pair) |  |
| Held-out easy band | 0.969 | 0.792 |  | 0.886 |  |
| Shared temporal, all pairs | 0.586 | 0.548 |  | 0.595 |  |
| Shared temporal, neither seen | 0.592 | 0.521 |  | 0.574 |  |
| Shared temporal, realistic | 0.190 | 0.162 |  | 0.220 |  |

**Table S13.** The Rigorous and Generalized models on every evaluation. PR AUC, ROC AUC, and balanced MCC at the validation threshold for the Rigorous model, Generalized model, and Generalized pair-loss variant (sequence-blind metadata baselines appear in **Supplementary Tables S12** and **S15**). Held-out bands follow 30%-identity training reach (easy, middle, hard), C1 to C3 are temporal strata at 90% identity, and realistic rows evaluate at native 10-to-1 prevalence. Rigorous temporal rows here use the test as constructed (containing 1,419 training positives), whereas **Supplementary Table S15** reports the held-out subset without them.

|  | Rigorous model |  |  | Generalized model |  |  | Generalized, pair-loss variant |  |  |
| Evaluation | PR | ROC | MCC | PR | ROC | MCC | PR | ROC | MCC |
|---|---|---|---|---|---|---|---|---|---|
| Validation | 0.572 | 0.595 | 0.148 | 0.686 | 0.727 | 0.364 | 0.712 | 0.757 | 0.401 |
| Gold test | 0.563 | 0.573 | 0.116 | 0.602 | 0.615 | 0.150 | 0.573 | 0.582 | 0.112 |
| easy band | 0.792 | 0.767 | 0.423 | 0.886 | 0.887 | 0.615 | 0.813 | 0.793 | 0.387 |
| middle band | 0.677 | 0.685 | 0.289 | 0.743 | 0.757 | 0.353 | 0.710 | 0.702 | 0.257 |
| hard band | 0.588 | 0.602 | 0.159 | 0.637 | 0.657 | 0.211 | 0.608 | 0.618 | 0.169 |
| realistic | 0.219 | 0.695 | 0.302 | 0.289 | 0.772 | 0.372 | 0.253 | 0.702 | 0.261 |
| Leak test | 0.559 | 0.574 | 0.096 | 0.622 | 0.660 | 0.234 | 0.652 | 0.676 | 0.256 |
| easy band | 0.813 | 0.800 | 0.456 | 0.899 | 0.905 | 0.643 | 0.862 | 0.851 | 0.472 |
| middle band | 0.663 | 0.685 | 0.273 | 0.706 | 0.770 | 0.444 | 0.798 | 0.788 | 0.358 |
| hard band | 0.582 | 0.601 | 0.137 | 0.631 | 0.685 | 0.303 | 0.684 | 0.712 | 0.301 |
| realistic | 0.234 | 0.715 | 0.312 | 0.286 | 0.816 | 0.494 | 0.379 | 0.784 | 0.351 |
| Temporal test | 0.644 | 0.666 | 0.238 | 0.644 | 0.694 | 0.302 | 0.684 | 0.728 | 0.339 |
| C1 | 0.622 | 0.648 | 0.207 | 0.645 | 0.701 | 0.301 | 0.675 | 0.714 | 0.307 |
| C2 | 0.677 | 0.720 | 0.328 | 0.689 | 0.765 | 0.408 | 0.730 | 0.803 | 0.496 |
| C3 | 0.667 | 0.640 | 0.184 | 0.630 | 0.637 | 0.182 | 0.649 | 0.651 | 0.196 |
| realistic | 0.229 | 0.712 | 0.316 | 0.264 | 0.776 | 0.432 | 0.278 | 0.767 | 0.396 |

**Table S14.** Selection of the training recipe. Runs of the combined architecture on each training set under the stratum rule for candidates, scored on the validation split (PR AUC), the held-out and temporal tests (PR AUC), the 1+19 proteome screens (ROC AUC on human and the mean over the pathogens), and the HSP90β reference sets at the rank threshold of the proteome (the share of the STRING partners and of the IP-MS list called, and the number of the 29 novel partners called), with the share of the human proteome that the validation threshold calls against HSP90β (20). The sampler is the cluster sampler with family power α (0 for uniform sampling of families, 1 for the degree prior of the pairs within the stratum), and the anchor is the weight of the offset anchor beside the contrastive loss (Methods). The first row of each training set is the run with uniform sampling of families and no anchor, and the shaded row is the released model. The recipes were judged on the validation split, the screens, and the HSP90β sets, and the held-out and temporal columns are reported and were not consulted. Notably, the selected Rigorous configuration (α = 0.5, anchor 0) also achieved the highest validation PR AUC (0.5724) independently of HSP90β.

|  |  |  |  |  | PR AUC |  |  | screens |  | HSP90*β* at the rank rule |  |  |  |
| Training set | sampler | anchor | epochs | valid. | the gold test | the leak test | temporal | human | pathogens | STRING | IP-MS | novel | called |
|---|---|---|---|---|---|---|---|---|---|---|---|---|---|
| Rigorous | cluster, *α* = 0 | 0 | 3 | 0.567 | 0.553 | 0.538 | 0.630 | 0.803 | 0.850 | 0.290 | 0.370 | 7 | 0.067 |
| Rigorous | cluster, *α* = 0 | 1 | 3 | 0.572 | 0.554 | 0.543 | 0.629 | 0.779 | 0.842 | 0.219 | 0.228 | 6 | 0.192 |
| Rigorous | cluster, *α* = 0 | 0.25 | 3 | 0.568 | 0.554 | 0.540 | 0.628 | 0.794 | 0.846 | 0.251 | 0.272 | 5 | 0.091 |
| Rigorous | cluster, *α* = 1 | 0 | 3 | 0.566 | 0.556 | 0.559 | 0.651 | 0.837 | 0.850 | 0.314 | 0.478 | 14 | 0.358 |
| Rigorous | cluster, *α* = 1 | 0.25 | 3 | 0.564 | 0.557 | 0.562 | 0.651 | 0.835 | 0.851 | 0.296 | 0.489 | 15 | 0.242 |
| Rigorous | cluster, *α* = 0.5 | 0 | 3 | 0.572 | 0.563 | 0.559 | 0.644 | 0.849 | 0.855 | 0.282 | 0.620 | 18 | 0.270 |
| Generalized | cluster, *α* = 0 | 0 | 2 | 0.695 | 0.605 | 0.633 | 0.671 | 0.983 | 0.929 | 0.305 | 0.250 | 3 | 0.738 |
| Generalized | cluster, *α* = 0.5 | 1 | 1 | 0.687 | 0.611 | 0.639 | 0.650 | 0.991 | 0.936 | 0.414 | 0.478 | 14 | 0.575 |
| Generalized | cluster, *α* = 1 | 0.25 | 1 | 0.688 | 0.609 | 0.618 | 0.647 | 0.990 | 0.935 | 0.448 | 0.641 | 17 | 0.361 |
| Generalized | cluster, *α* = 1 | 1 | 1 | 0.686 | 0.602 | 0.622 | 0.644 | 0.989 | 0.931 | 0.447 | 0.728 | 18 | 0.273 |

**Fig. S4.**
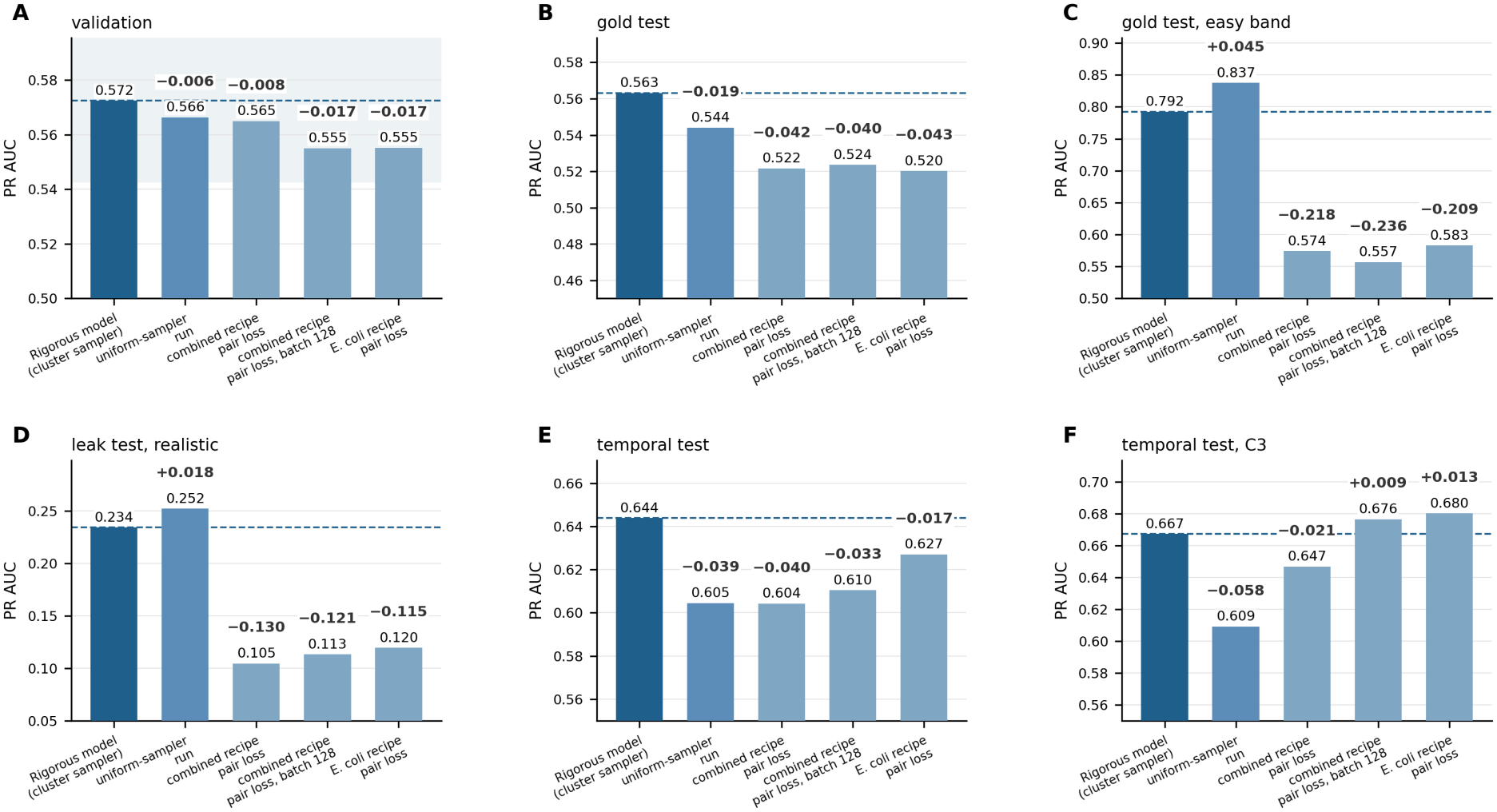
The contrastive loss raises the easy band and the realistic tests over the pair loss, and the gold and leak tests are unchanged, with one panel per test. PR AUC of the combined architecture on the Rigorous training set at the checkpoint selected on the validation split, for the Rigorous model with the contrastive loss and the cluster sampler (the first bar, and the dashed line in every panel), the uniform-sampler run with the recipe selected on *E. coli*, the combined recipe with the pair loss, the same recipe at the batch size of 128 for which the Bernett v1 search tuned it, and the *E. coli* recipe with the pair loss (15). The change of each other run from the model is printed above its bar. **(A)** The validation split, on which runs are selected. The shaded band is the spread between seeds of the deeper variant (0.03), within which every run falls, so the validation split does not separate the losses. **(B)** The gold test and **(C)** its easy band, the pairs with a training relative at 90% identity. **(D)** The realistic test of the leak test at its prevalence. **(E)** The temporal test and **(F)** its C3 stratum, where neither protein has a training relative. The loss is what separates the runs. The contrastive loss gains on the easy band and the realistic test. With the uniform sampler it lost on C3 (0.609 against 0.647 to 0.680 for the pair-loss runs), and the model, with the cluster sampler, gives back part of the easy band (0.792 against 0.837) and reaches C3 within the range of the pair-loss runs (0.667). The temporal panels use the test as constructed, with training positives of this training set in the test (**Supplementary Table S15**).

**Table S15.**
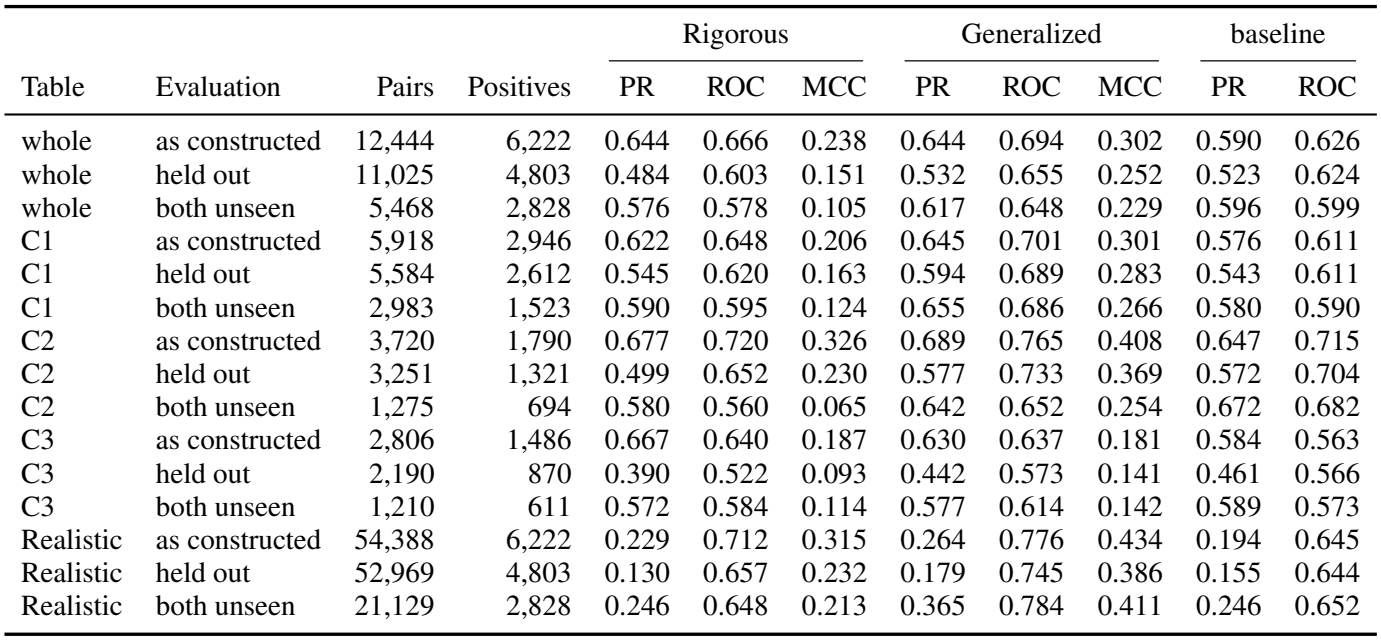
Without the training positives of the Rigorous training set, the Rigorous model falls below the metadata baseline on the temporal test, and the Generalized model keeps a margin. Each temporal table evaluated in three ways. As constructed is the test of Methods. Held out removes the 1,419 positives that are training positives in the Rigorous training set and keeps every negative. Both unseen keeps the pairs with neither protein in the Rigorous training split. PR AUC is computed at the prevalence of each row, so the held-out rows are lower than the columns of Supplementary Table S12, which weight the remaining positives back to the test count as constructed. Balanced MCC is at each model’s validation threshold. The baseline is the metadata-only logistic model of the temporal test, refitted on the test as constructed and reproducing its recorded value within 10*^−^*^6^. The Generalized model training set contains none of the removed pairs, so its rows on the test as constructed are its reported results, and its other rows show how much easier the removed pairs are for a model that never trained on them.

**Fig. S5.**
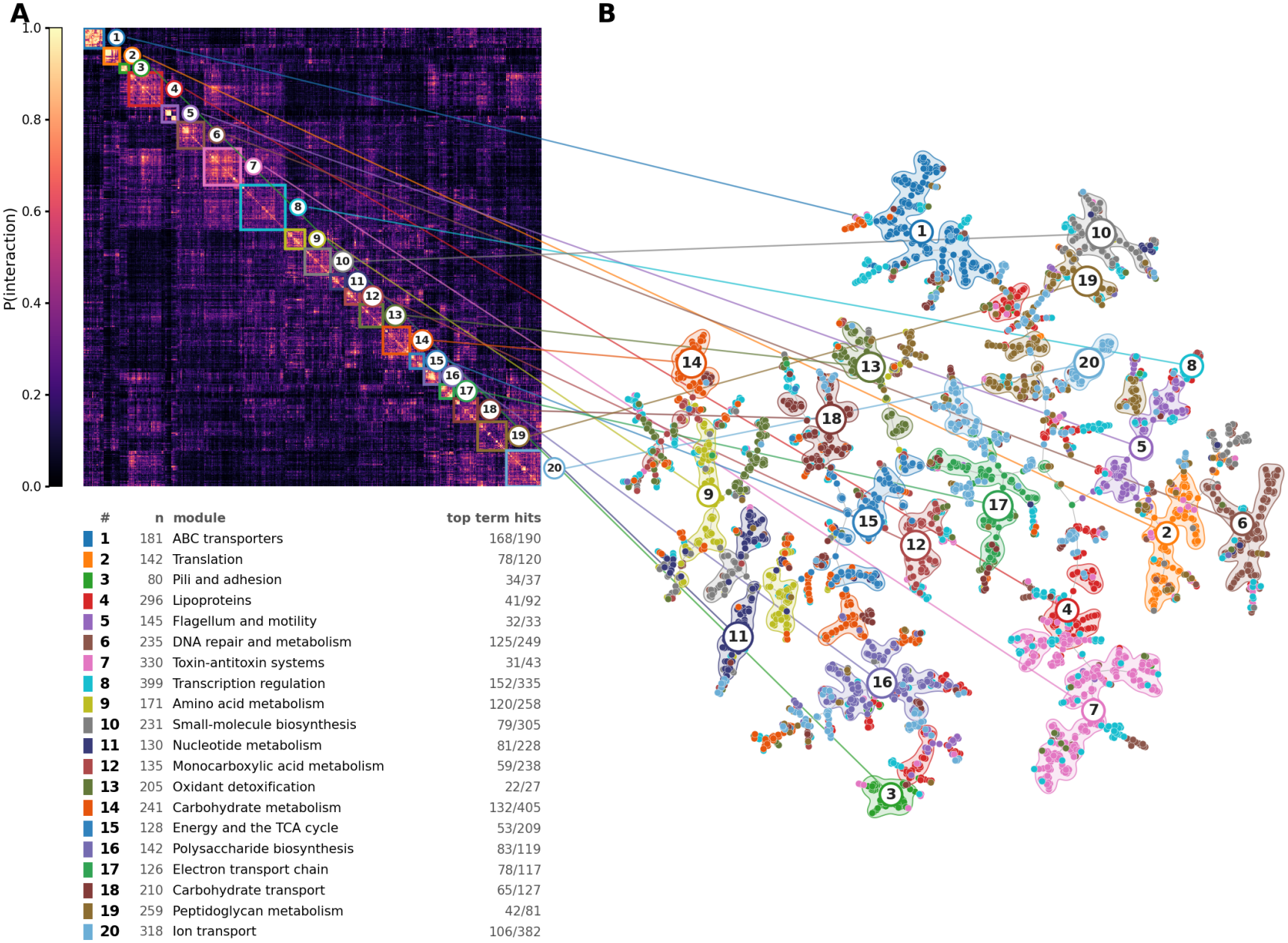
Every module of the Generalized model’s *E. coli* K12 map is enriched for a known function. As **Fig. 3A,B**, for 4,104 *E. coli* K12 proteins in *k* = 20 clusters (silhouette 0.15), drawn at the model’s 0.95-quantile shift of 1.59 (the mean pair at 0.17). The top term of every cluster has an FDR below 10*^−^*^20^, and the clusters include the ABC transporters (168 of 190), the flagellum (32 of 33), pili (34 of 37), translation, DNA repair, and the electron transport chain. Of the tree’s edges 0.69 join two proteins of one cluster, and the most listed protein of the 20-nearest-neighbor graph is listed by 148.

**Table S16.** Interactions read from the literature that no database records. Of the 203 confirmed literature pairs absent from the corpus (Methods), 131 also have no STRING v12.0 link at any score (20). They come from 121 abstracts published in 2023 (16 pairs), 2024 (30), 2025 (37), and 2026 (48), and the abstracts name co-immunoprecipitation for 98 pairs, mass spectrometry for 39, a pull-down or affinity purification for 22, proximity labeling for 14, a biophysical binding assay for 4, and a yeast two-hybrid screen for 2, a pair often naming several. The Generalized model places 8% of them in the top 5% of all human pairs (6% after shuffling) and 15% in the top 10%, their median pair sits at the 62nd percentile (58th after shuffling), 24% join two proteins of one module (19% after shuffling), and the new partner ranks within a protein’s top 500 of 19,225 candidates for 11 pairs and within the top 1,000 for 16. The eight pairs that the model ranks best are shown, with the rank of the new partner in the better of the pair’s two directions, and the full list with every score is released with the code.

| Pair | Year | Method named in the abstract | Rank | Percentile | DOI |
|---|---|---|---|---|---|
| GIPC1, MACC1 | 2023 | Yeast two-hybrid, mass spectrometry, co-immunoprecipitation | 43 | 98.2 | 10.3389/fonc.2023.1280977 |
| RAB25, DENND6A | 2024 | Proximity labeling (APEX2) | 121 | 98.0 | 10.1101/2024.11.05.621850 |
| TOP3A, NDUFAF7 | 2025 | Tandem affinity purification and mass spectrom-etry | 186 | 98.9 | 10.1016/j.mcpro.2025.101082 |
| BHLHE40, AR | 2024 | Co-immunoprecipitation | 195 | 98.3 | 10.1186/s13046-024-03097-6 |
| HSPA8, GEMIN5 | 2026 | Proximity labeling, co-immunoprecipitation, pull-down | 243 | 97.8 | 10.1186/s13046-026-03645-2 |
| CCDC47, ORAI1 | 2023 | Not named for this pair | 249 | 99.0 | 10.1101/2023.09.13.557610 |
| PDCD1, SCN8A | 2023 | Co-immunoprecipitation | 285 | 98.4 | 10.1111/cns.14504 |
| RRP9, JUN | 2024 | Co-immunoprecipitation | 295 | 98.1 | 10.1186/s13062-024-00578-8 |

**Fig. S6.**
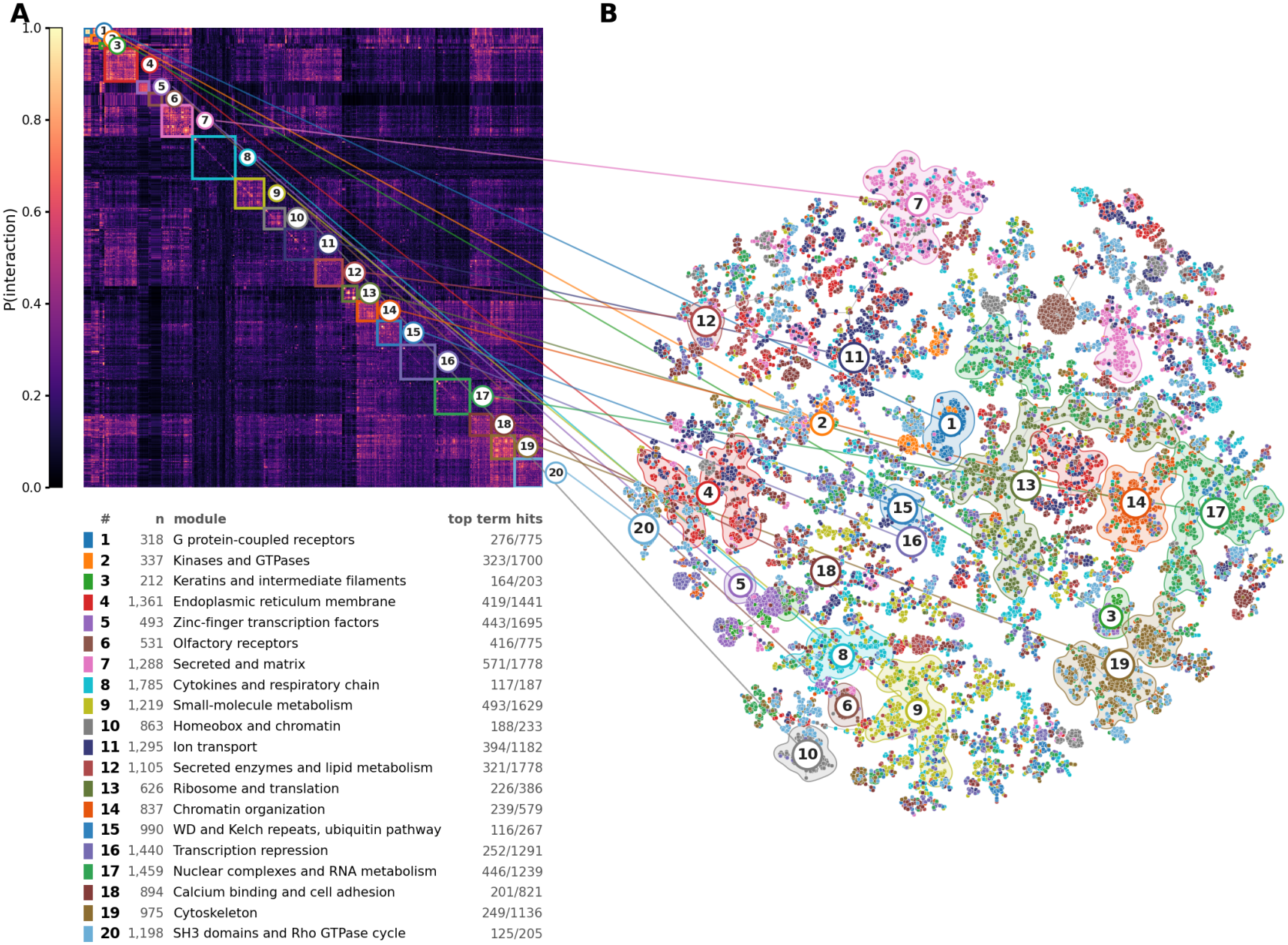
The Rigorous model’s human map separates protein families and complexes. As **Fig. 3A,B**, for the Rigorous model’s scores among the same 19,226 proteins in *k* = 20 clusters (silhouette 0.09), drawn at the model’s own 0.95-quantile shift of 2.45 (one pair in twenty above 0.5, the mean pair at 0.18). The top term of every cluster has an FDR below 10*^−^*^40^, and single clusters hold 387 of the 398 olfactory receptors, 142 of the 144 keratins, 165 of the 175 ribosomal proteins, and 188 of the 233 homeobox proteins. Of the tree’s edges 0.44 join two proteins of one cluster. In the 20-nearest-neighbor graph, the most listed protein is listed by 576 (the Generalized model by 450), and the top 1% of proteins account for 0.13 of the edges.

**Fig. S7.**
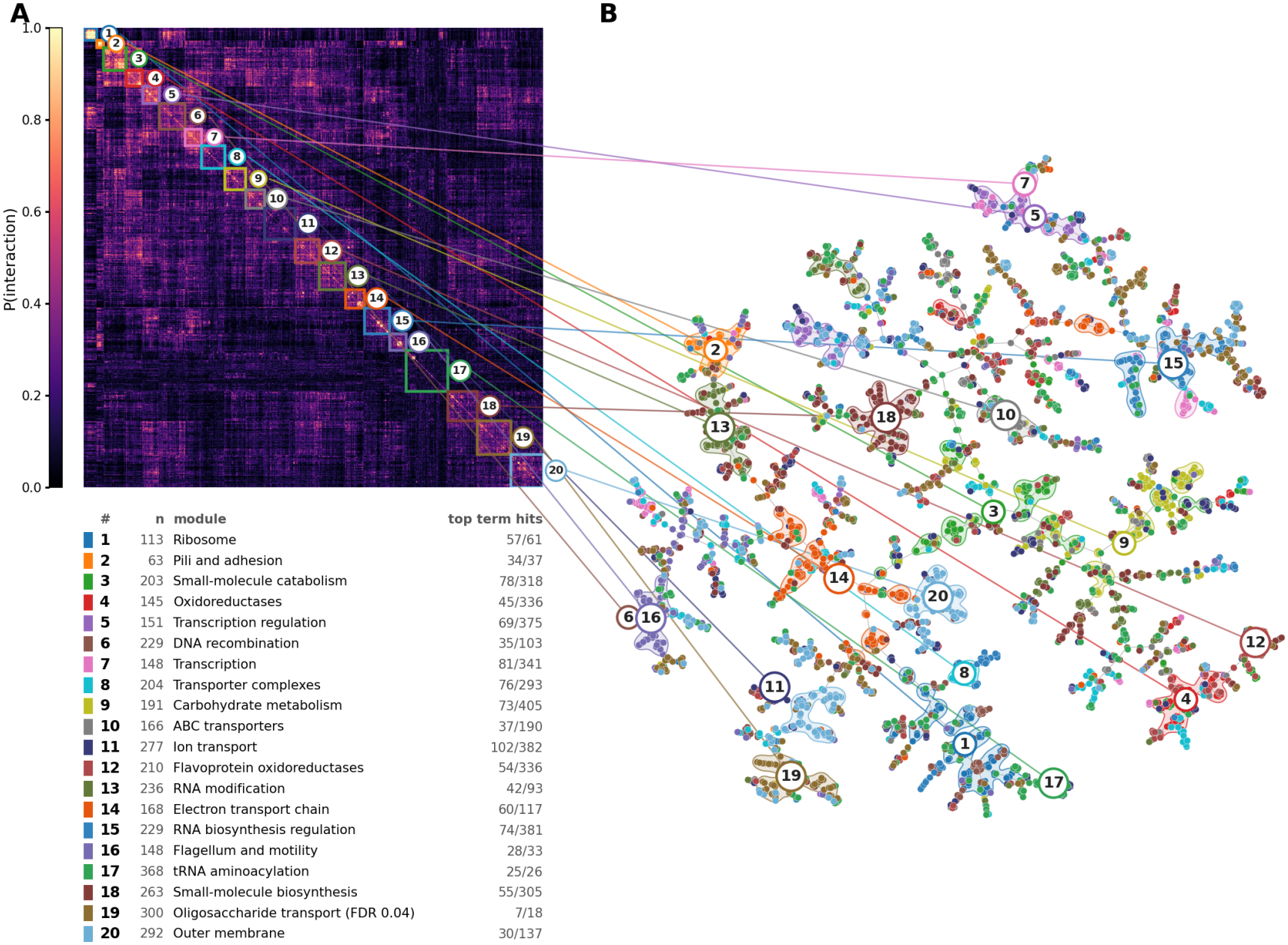
The Rigorous model’s *E. coli* K12 map is enriched in every module, less sharply than the Generalized model’s. As Supplementary Fig. S5, for the Rigorous model’s scores among the 4,104 proteins in *k* = 20 clusters (silhouette 0.08), drawn at the model’s 0.95-quantile shift of 2.46 (the mean pair at 0.17). Nineteen clusters have a top term with an FDR below 10*^−^*^6^: ribosome (57 of 62), pili (34 of 37), the flagellum (28 of 33), and tRNA aminoacylation (24 of 25); the twentieth has 0.04. Of the tree’s edges, 0.49 join two proteins of one cluster, and the most listed protein of the 20-nearest-neighbor graph is listed by 165.

**Table S17.**
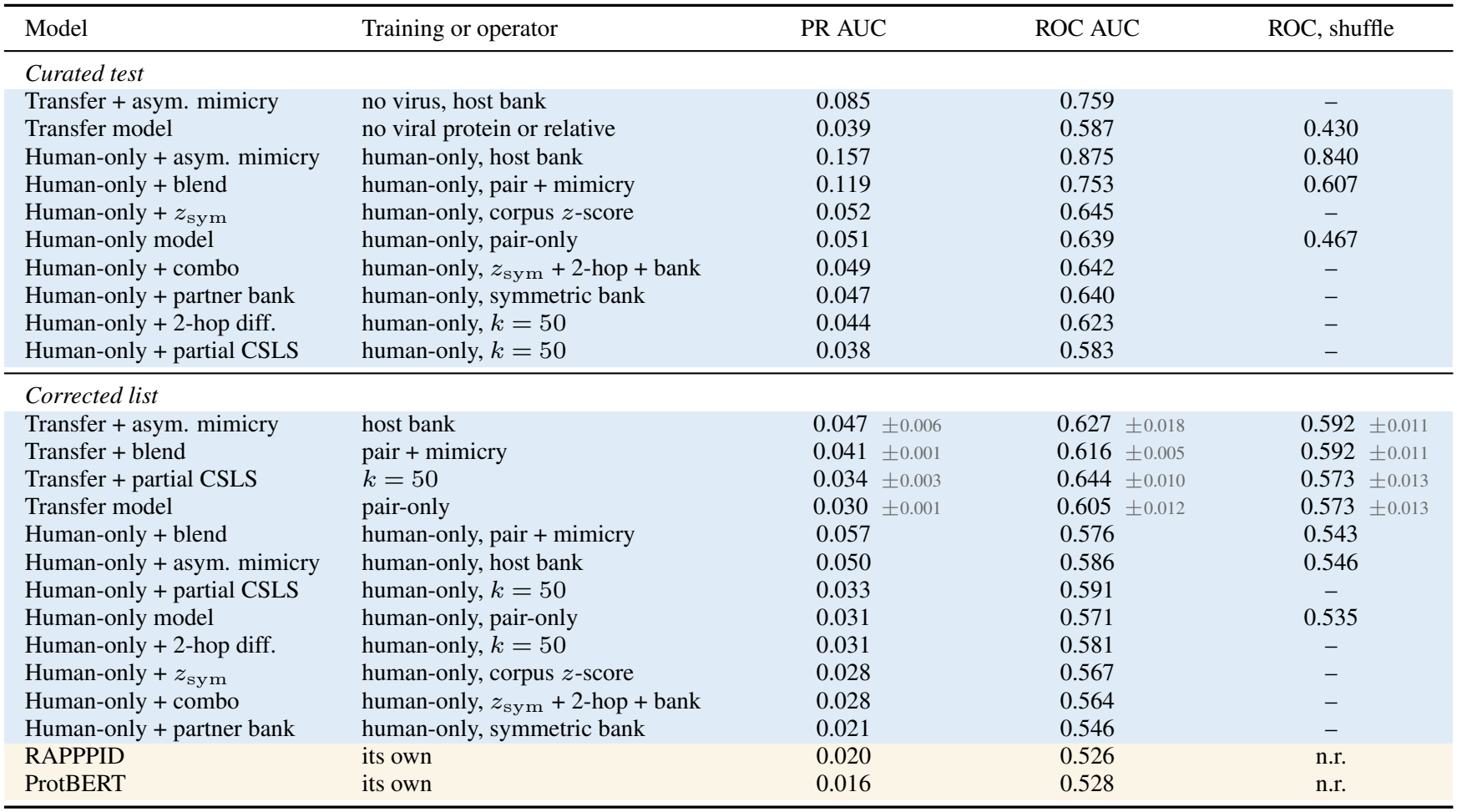
Trained without the virus or strictly on human pairs, Synteract ranks human–SARS-CoV-2 interactors above chance on both tests and above every published method on the published list. The transfer model is the Generalized recipe retrained with every SARS-CoV-2 protein and every relative at 90% identity removed from training and validation, and the human-only model keeps only human-human pairs (852,719 positives, zero non-human or viral proteins in training or reference bank). On the corrected Szymborski–Emad list (18,301 pairs, 280 positives, prevalence 0.015), transfer rows report mean *±* SD for pair-only, asymmetric host-bank mimicry, pair-plus-mimicry blend, and partial CSLS (balanced MCC 0.172, 0.242, 0.228, and 0.186 respectively), beside human-only scores across every neighborhood operator (balanced MCC 0.238 blend, 0.249 asym. and 0.226 at validation threshold, 0.133 partial CSLS, 0.126 pair-only, 0.168 2-hop diffusion, 0.099 *z*_sym_, 0.008 combo, and 0.097 symmetric partner bank) and the top two published methods (17, 31). On the 246k curated test (246,463 pairs, 6,488 positives, prevalence 0.026), human-only balanced MCC reaches 0.655 for asymmetric mimicry (0.370 at validation threshold, 0.620 shuffled), 0.389 for the blend (0.130 shuffled), 0.218 for *z*_sym_, 0.208 for pair-only (*−*0.047 shuffled), 0.140 for combo, 0.202 for partner bank, 0.209 for 2-hop diffusion, and 0.112 for partial CSLS (n.r. denotes not reported, and dashes mark operators without separate shuffle runs). Row shading matches Table 1 (blue for Synteract, cream for published comparators).

**Table S18.** Two controls on every evaluation. ROC AUC as scored and after the partner shuffle (the second protein of every pair permuted within its class), their difference Δ_pair_ on all pairs and on the C3 view, and PR AUC and ROC AUC of the positives against their representation-matched negatives (one matched negative per positive, prevalence 0.5). The rows are the tests on which a model is evaluated without its own training positives, each model with the pair-loss variant of the same training set below it, and the transfer and human-only models on the two human–SARS-CoV-2 tests, whose C3 views are too small to evaluate. The Bernett and FlashPPI benchmarks are evaluated with models trained on their own splits (Table 1, **Supplementary Table S1**, and **Supplementary Table S2**) (8). A model scores the pair and not the two proteins separately where Δ_pair_ is large and the matched result is above 0.5.

|  |  |  |  |  |  | matched negatives |  |
|---|---|---|---|---|---|---|---|
| Test | Model | ROC AUC | shuffled | Δ<sub>pair</sub> | Δ<sub>pair</sub>, C3 | PR AUC | ROC AUC |
|---|---|---|---|---|---|---|---|
| Human–SARS-CoV-2 | Transfer model | 0.587 | 0.430 | +0.157 | too few | 0.504 | 0.508 |
|  | Human-only model | 0.639 | 0.460 | +0.179 | too few | 0.528 | 0.529 |
| Corrected list | Transfer model | 0.618 | 0.549 | +0.069 | too few | 0.527 | 0.529 |
|  | Human-only model | 0.571 | 0.497 | +0.074 | too few | 0.539 | 0.529 |
| Human–SARS-CoV-2 | Rigorous | 0.651 | 0.636 | +0.015 | −0.002 | 0.527 | 0.526 |
|  | Rigorous, pair-loss variant | 0.637 | 0.582 | +0.055 | +0.041 | 0.519 | 0.518 |
|  | Generalized | 0.793 | 0.762 | +0.031 | no pair | 0.561 | 0.572 |
|  | Generalized, pair-loss variant | 0.794 | 0.594 | +0.199 | no pair | 0.563 | 0.567 |
| Observed negatives, degree-matched | Rigorous | 0.410 | 0.605 | −0.195 | −0.194 | 0.529 | 0.530 |
|  | Rigorous, pair-loss variant | 0.439 | 0.643 | −0.204 | −0.206 | 0.521 | 0.519 |
|  | Generalized | 0.422 | 0.616 | −0.193 | no pair | 0.545 | 0.562 |
|  | Generalized, pair-loss variant | 0.524 | 0.660 | −0.136 | no pair | 0.534 | 0.550 |
| Observed negatives, node-matched | Rigorous | 0.457 | 0.497 | −0.040 | −0.005 | 0.561 | 0.556 |
|  | Rigorous, pair-loss variant | 0.453 | 0.574 | −0.121 | −0.133 | 0.550 | 0.541 |
|  | Generalized | 0.517 | 0.546 | −0.029 | no pair | 0.586 | 0.614 |
|  | Generalized, pair-loss variant | 0.529 | 0.568 | −0.039 | no pair | 0.565 | 0.589 |

**Table S19.**
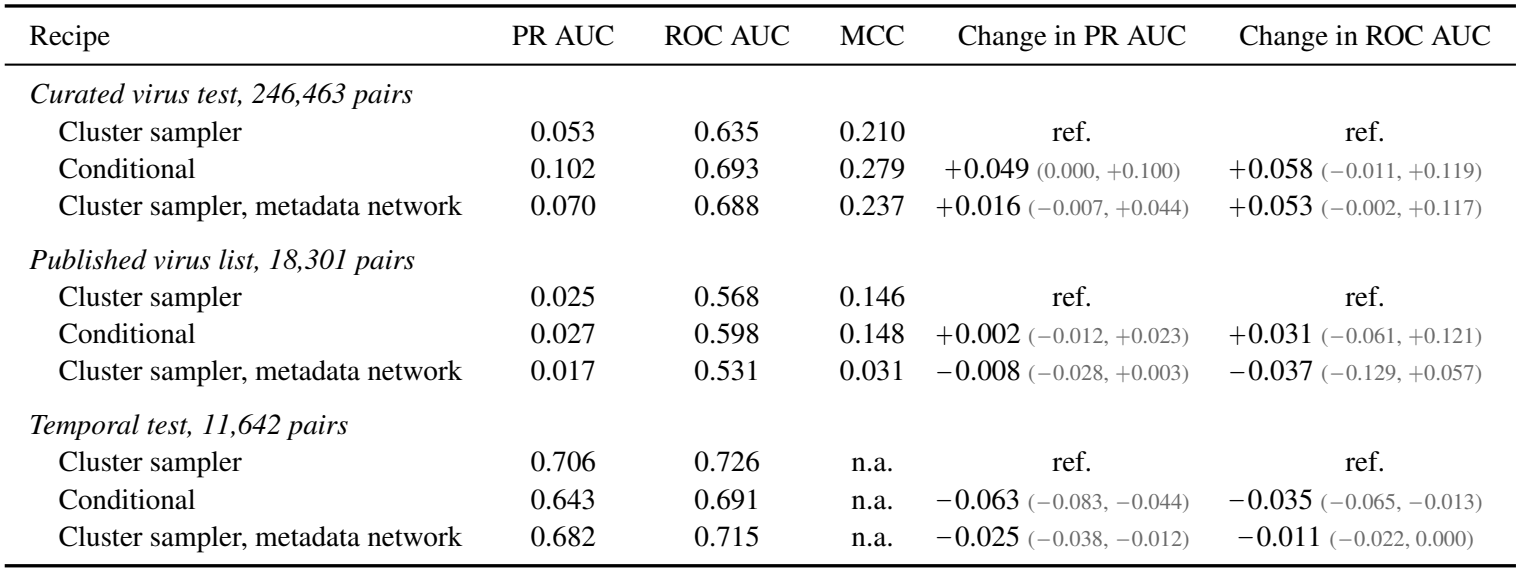
With SARS-CoV-2 withheld from training, no recipe with a control in the loss clearly improves on the cluster sampler. Seed means at a 512-residue crop on the training set that withholds SARS-CoV-2 (Methods), on all pairs of each test, with balanced MCC at each run’s validation threshold (not available for the temporal test). Each change is the recipe minus the cluster sampler on the same pairs, with a 95% bootstrap interval that resamples the test proteins and seeds (1,000 replicates). Conditional training nearly doubles PR AUC on the curated virus test with an interval that reaches zero, leaves the published list unchanged, and lowers the temporal test, which is that of this training set.

**Table S20.**
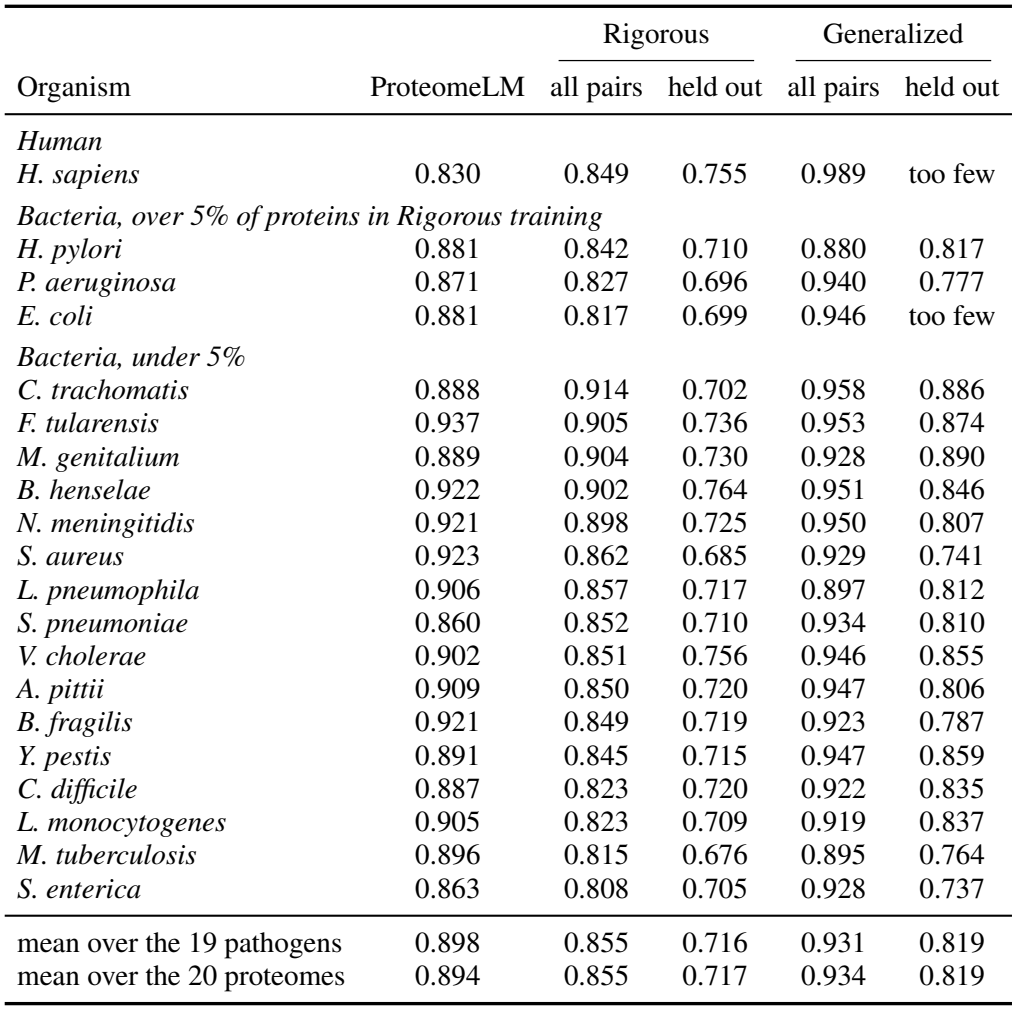
Per-organism proteome-wide STRING ROC AUC across all pairs and stricter 30%-identity C3 held-out subsets. ROC AUC of the STRING interactions of each proteome against all of its other pairs, one organism per row, complementing the exact-unseen and Maslov–Sneppen partner-shuffle specificity audit in Table 2 (20). ProteomeLM is as published (9). Each model is scored on every pair and on the stricter 30%-identity C3 held-out pairs with neither protein nor a 30%-identity relative in its training set; “too few” denotes fewer than 10 held-out interactions. Human is scored at STRING *≥* 990 and the pathogens at *≥* 900. The rows are human, then the bacteria with more than 5% of their proteins in the Rigorous training set, then the rest, each group ordered by the ROC AUC of the Rigorous model.

**Fig. S8.**
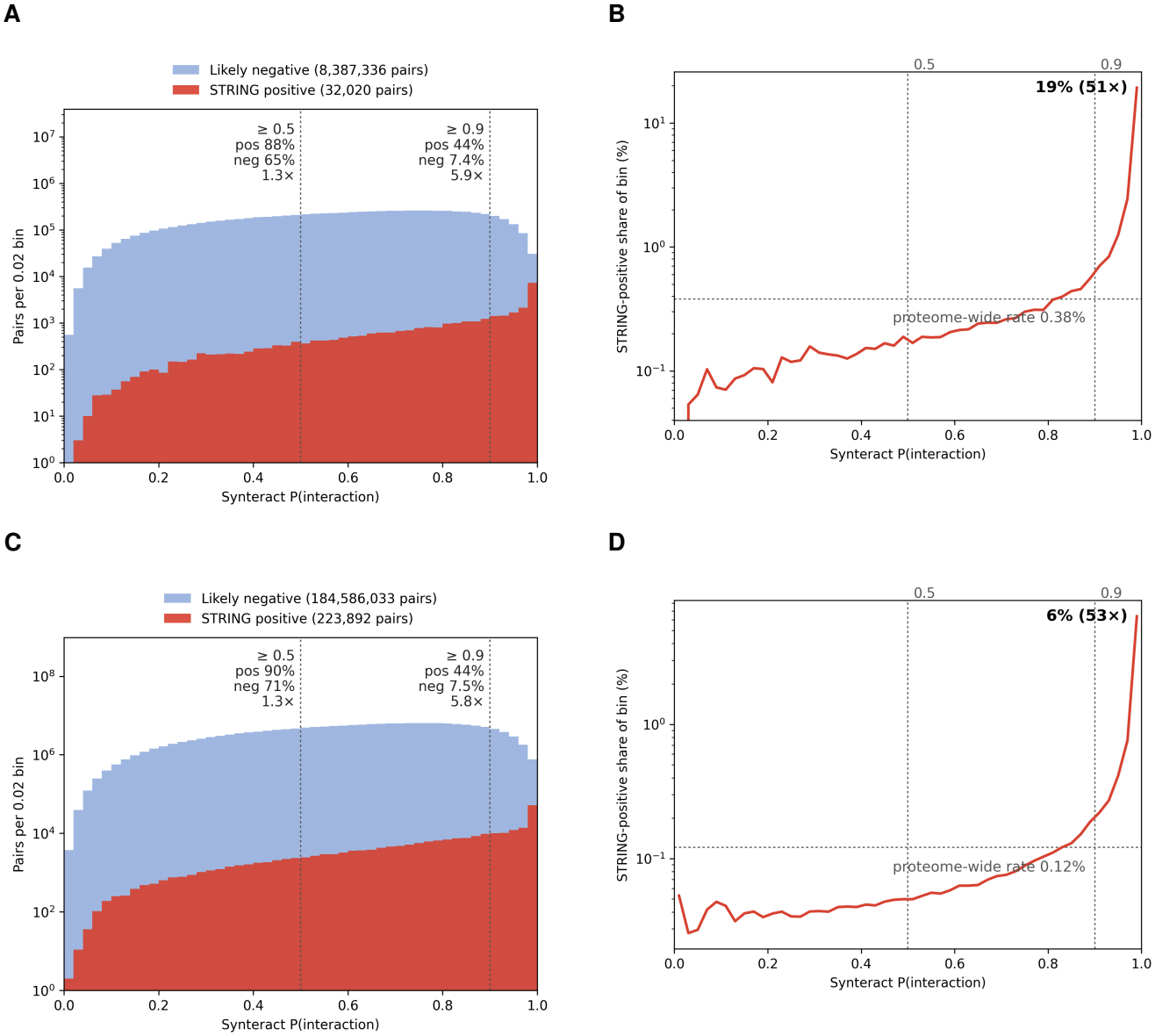
Score distributions of the Rigorous model’s intra-actome screens. A pair is positive at a STRING combined score of 700 or more and a likely negative otherwise, pairs absent from STRING included, so the negatives are not confirmed. (**A**, **C**) Pairs per 0.02-wide bin of the model’s probability by class on a shared logarithmic axis for *E. coli* K12 **(A)** and human **(C)**, with the share of each class at or above 0.5 and 0.9 and the ratio of the two shares. (**B**, **D**) The positive share of each bin against the proteome-wide rate (dotted) (20). No decision threshold is drawn, because the model’s validation threshold, set on a balanced table, calls over half of the pairs of each proteome, so the screening protocol sets its operating point by a quantile of the proteome instead (Methods). The class imbalance is 262-fold in *E. coli* and 824-fold in human.

**Fig. S9.**
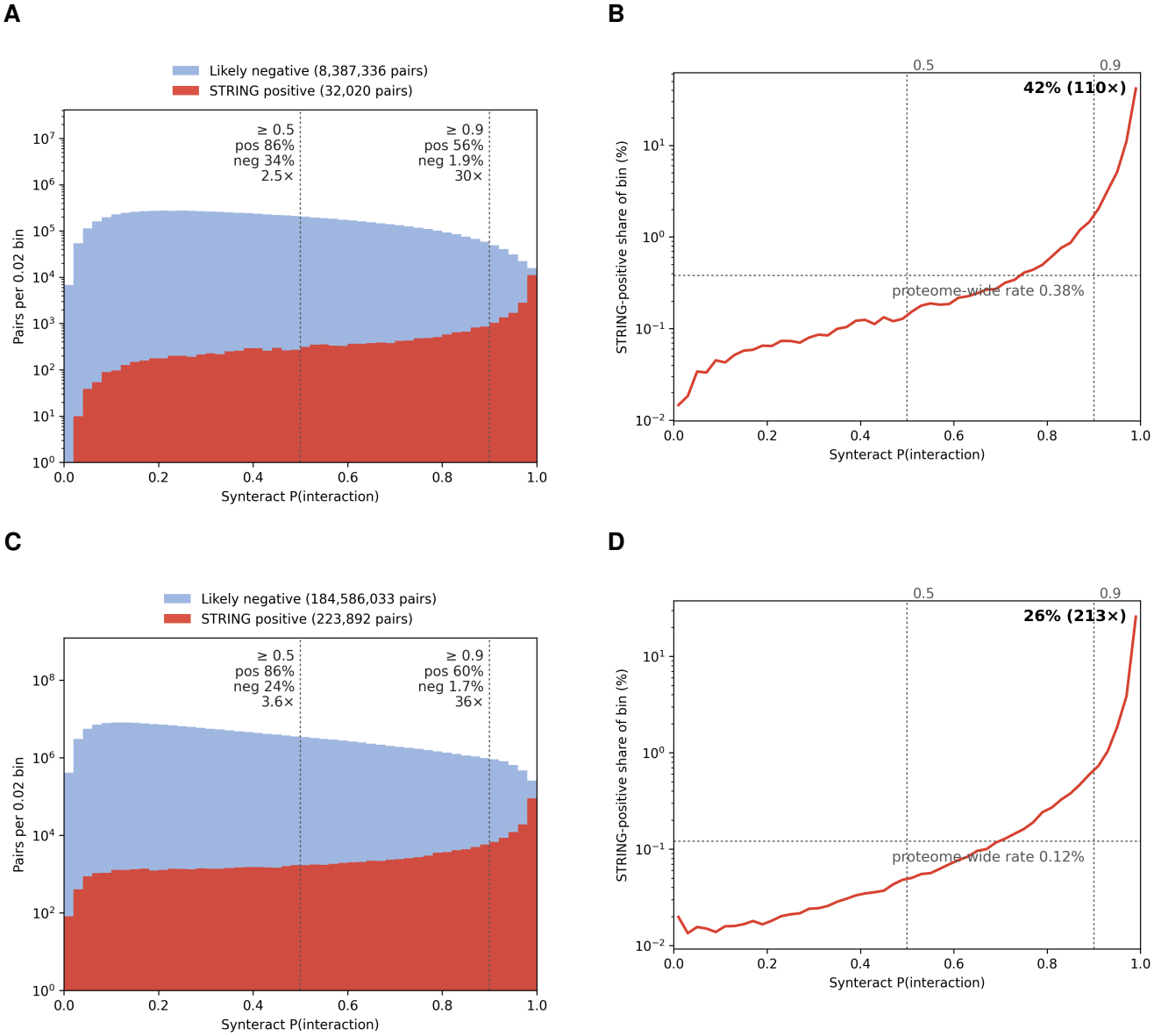
Score distributions of the Generalized model’s intra-actome screens. As **Supplementary Fig. S8**, for the Generalized model, with pairs per probability bin by class (**A**, **C**) and the positive share of each bin (**B**, **D**) for *E. coli* K12 and human.

**Fig. S10.**
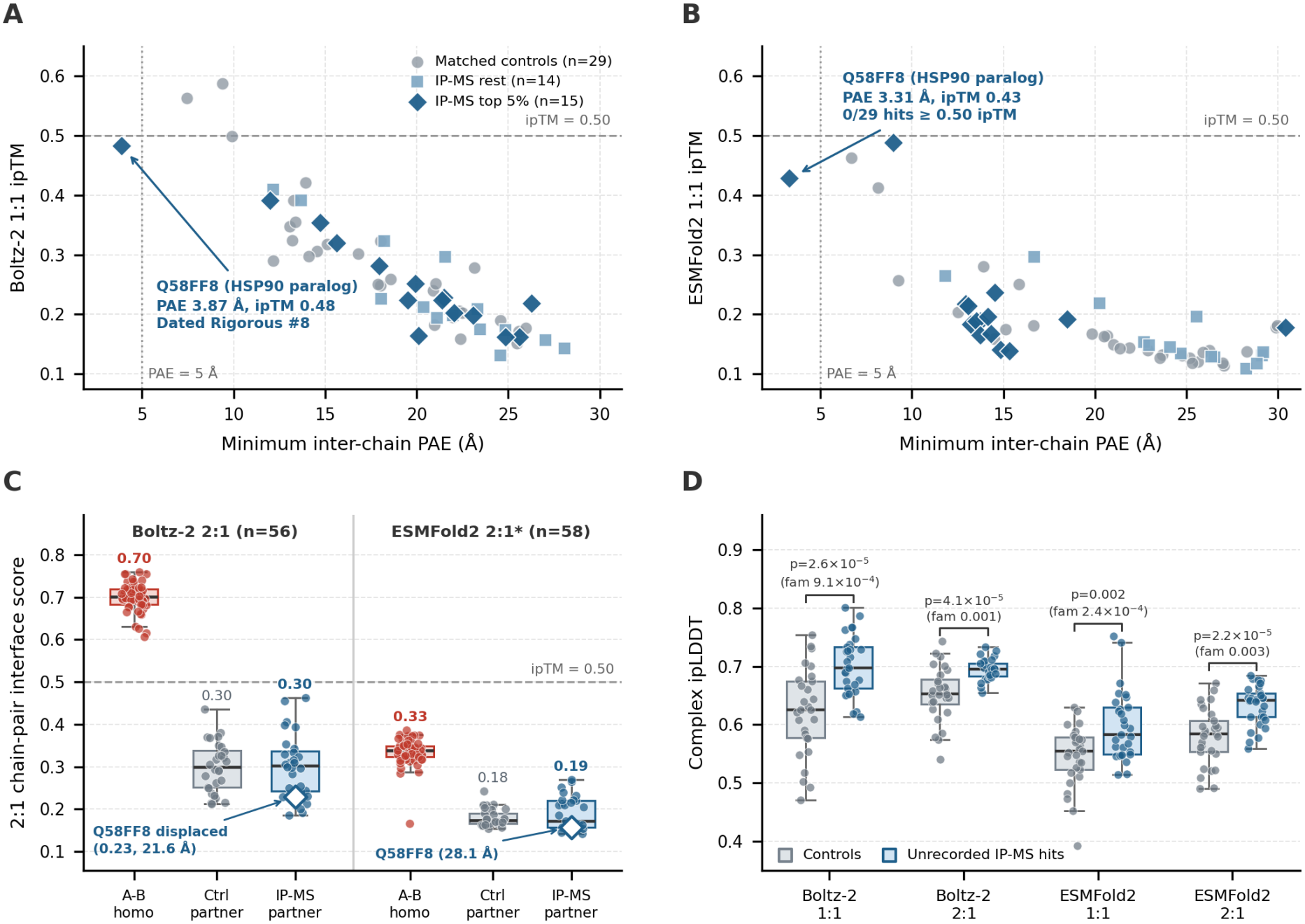
Four-arm structural cascade (Boltz-2 and MSA-conditioned ESMFold2 in 1-to-1 and 2-to-1 stoichiometries) over 29 unrecorded cardiac HSP90β IP-MS hits and 29 length-matched human controls. All arms used identical paired-plus-unpaired MSAs (Methods) (22, 23). (A) Boltz-2 monomeric 1-to-1 interface confidence (ipTM) versus minimum inter-chain PAE (Å, 58 of 58 folded), separating unrecorded IP-MS hits in Rigorous top 5% (dark diamonds, *n* = 15), remaining unrecorded IP-MS hits (light squares, *n* = 14), and length-matched human controls (gray circles, *n* = 29). No hit reaches ipTM *≥* 0.50 (mean 0.245 versus 0.293 controls, *p* = 0.955), and only the direct HSP90 paralog Q58FF8 (Dated Rigorous rank 8) forms a *<* 5 Å binary interface (3.87 Å, ipTM 0.483). (B) MSA-conditioned ESMFold2 monomeric 1-to-1 ipTM versus minimum inter-chain PAE (58 of 58 folded), replicating the null (0 of 29 hits *≥* 0.50, mean 0.194 versus 0.180, *p* = 0.104) and identifying Q58FF8 as the sole *<* 5 Å binary interface (3.31 Å, ipTM 0.428). (C) Physiological HSP90β homodimer 2-to-1 stoichiometry for Boltz-2 (56 of 58 folded, skipping matched pair P35573 and Q9Y4G8) and ESMFold2 (58 of 58 folded, where the asterisk denotes ESMFold2’s block-mean chain-pair TM convention versus Boltz-2’s row-maximum chain-pair ipTM), contrasting the HSP90β A–B homodimer (red, Boltz-2 mean 0.700, 56 of 56 *≥* 0.50) against heterologous partner scores for controls (gray) and IP-MS hits (blue, 0 reaching *≥* 0.50 in either model, with open diamonds marking Q58FF8 displaced to 21.55 Å in Boltz-2 and 28.08 Å in ESMFold2 once the homodimer forms). (D) Local complex ipLDDT across all four arms, showing consistent elevation for unrecorded IP-MS hits over matched controls both raw and after collapsing the 11 H2A histone isoforms and five immunoglobulin chains into one family mean each (one-sided Mann–Whitney *p* values shown above each bracket). Head-to-head on the exact same 58 proteins (Supplementary Table S22 Part D), Synteract separates unrecorded IP-MS hits from matched controls directly from sequence (Generalized + 2-hop ROC 0.836, PR 0.877, *p* = 5.8 *×* 10*^−^*^6^, family-collapsed 0.793, *p* = 8.3 *×* 10*^−^*^4^, and leak-free Dated Rigorous + 2-hop ROC 0.761, *p* = 3.3 *×* 10*^−^*^4^, family-collapsed *p* = 0.023), whereas Boltz-2 and ESMFold2 interface metrics stay null across all four arms and only local complex ipLDDT matches Synteract’s separation.

**Table S21.** Both models call every HSP90β **reference set above the proteome’s rate, the Rigorous model with no HSP90**β **pair in training.** Each model calls the top 20% of the 20,656 reviewed human entries (20,584 unique sequences) against HSP90β (4,131 entries, where the 0.8 quantile is a probability of 0.824 for the Rigorous model and 0.615 for the Generalized). Rate is the share of the reference set called at that rank threshold and lift its difference from the proteome’s 0.200. Valid. is the share called at each model’s own validation threshold, the balanced-MCC optimum of its validation split (a probability of 0.779, calling 0.270 of the proteome, for the Rigorous model and 0.534, calling 0.273, for the Generalized). Picard is the curated interactor list, STRING the partners at any combined score and at 900 or more, BioGRID the partners of that database and its multi-validated subset, and IP-MS the 92 cardiac partners measured here and the 29 of them absent from Picard, STRING, and BioGRID (20, 35). The Rigorous model holds no HSP90β pair in training (its nearest training relative is at 87% identity), and the Generalized model trains on its recorded pairs. Cumulative recovery curves and Wilson 95% intervals appear in **Fig. 4** (44).

|  | Rigorous |  |  | Generalized |  |  |
| Reference set (*n*) | Rate | Lift | Valid. | Rate | Lift | Valid. |
|---|---|---|---|---|---|---|
| Full human proteome (20,656) | 0.200 | 0.000 | 0.270 | 0.200 | 0.000 | 0.273 |
| Picard (749) | 0.246 | +0.046 | 0.326 | 0.698 | +0.498 | 0.764 |
| STRING (5,085) | 0.282 | +0.082 | 0.366 | 0.447 | +0.247 | 0.537 |
| STRING ≥ 900 (109) | 0.431 | +0.231 | 0.523 | 0.936 | +0.736 | 0.945 |
| BioGRID (1,543) | 0.395 | +0.195 | 0.469 | 0.734 | +0.534 | 0.785 |
| BioGRID-MV (651) | 0.452 | +0.252 | 0.498 | 0.894 | +0.694 | 0.929 |
| IP-MS, full list (92) | 0.620 | +0.420 | 0.652 | 0.728 | +0.528 | 0.772 |
| **IP-MS, unrecorded subset (29)** | **0.621** | **+0.421** | **0.655** | **0.621** | **+0.421** | **0.655** |

**Table S22.**
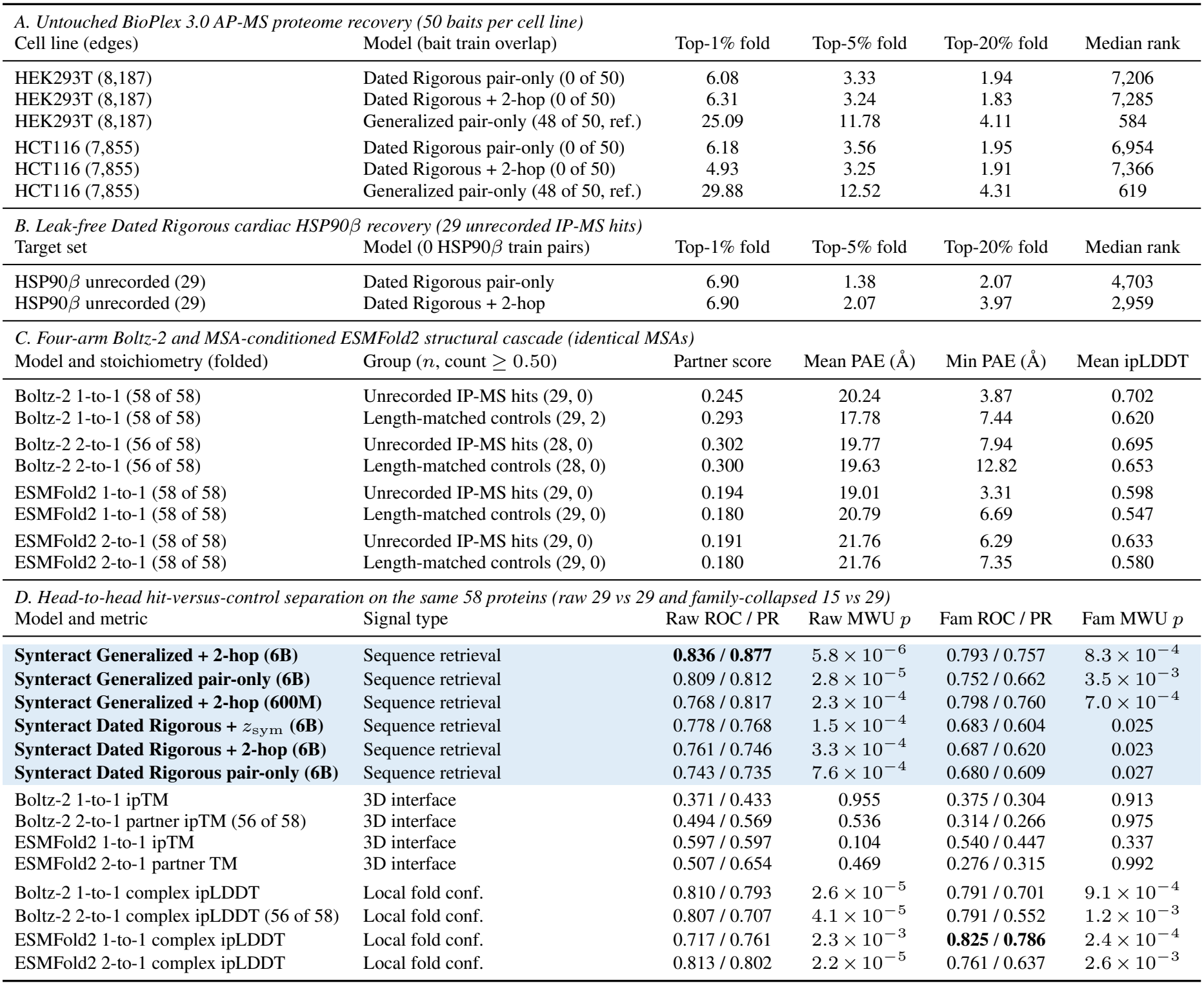
Untouched BioPlex 3.0 AP-MS validation, leak-free Dated Rigorous HSP90β recovery, and four-arm Boltz-2 and ESMFold2 structural cascade. Part A reports mean fold enrichment over chance at top 1%, top 5%, and top 20% and median-of-median partner ranks across 20,584 unique reviewed human sequences for 50 untouched baits each in BioPlex 3.0 HEK293T (8,187 edges) and HCT116 (7,855 edges) where 0 of 50 baits appeared in Dated Rigorous training (Generalized overlaps 48 of 50 baits from pre-2022 BioPlex releases and is listed for reference only) (21). Part B summarizes leak-free Dated Rigorous recovery across the 29 unrecorded cardiac HSP90β IP-MS hits (0 HSP90β training pairs, ranking direct dimerizing paralog Q58FF8 at rank 10 pair-only and rank 8 with two-hop diffusion, recovering 2, 3, and 23 of 29 hits at top 1%, 5%, and 20% with two-hop). Part C reports all four structural cascade arms over the 29 unrecorded hits versus 29 length-matched controls using identical paired-plus-unpaired MSAs (Boltz-2 1-to-1 and ESMFold2 1-to-1 both 58 of 58, Boltz-2 2-to-1 56 of 58 with physiological HSP90β A–B homodimer ipTM 0.692 hits and 0.708 controls, and ESMFold2 2-to-1 58 of 58 with block-mean chain-pair TM scores, Supplementary Fig. S10, Methods) (22, 23). Across all four arms, 0 unrecorded hits reach heterologous partner ipTM *≥* 0.50, Q58FF8 is the sole *<* 5 Å binary interface in both monomeric arms (3.87 and 3.31 Å) and is displaced in 2-to-1 (21.55 and 28.08 Å), and complex ipLDDT remains elevated both raw (*p ≤* 2.3 *×* 10*^−^*^3^) and after collapsing the 11 H2A isoforms and five Ig chains into one family mean each (family *p ≤* 2.6 *×* 10*^−^*^3^). Part D compares Synteract, Boltz-2, and ESMFold2 head-to-head on separating the exact same 29 unrecorded IP-MS hits from the 29 length-matched controls (median length 131 versus 131 residues, Mann–Whitney *p* = 0.981) by ROC AUC, PR AUC, and one-sided Mann–Whitney *U p* value, both raw (29 versus 29, or 28 versus 28 for Boltz-2 2-to-1) and family-collapsed (15 versus 29, or 14 versus 28 for Boltz-2 2-to-1). Synteract Generalized + 2-hop (ESMC-6B) leads raw separation overall (0.836 ROC, 0.877 PR, *p* = 5.8 *×* 10*^−^*^6^) and even leak-free Dated Rigorous retains significant separation raw and family-collapsed, whereas all four Boltz-2 and ESMFold2 3D interface metrics are null (*p ≥* 0.10) and only local complex ipLDDT (led after family collapse by ESMFold2 1-to-1 at 0.825 ROC, *p* = 2.4 *×* 10*^−^*^4^) matches Synteract.

**Table S23.** Neighborhood corpus normalization, positive-only bank reranking, and Bayes-adjusted Venn-Abers calibration across 10-to-1 realistic holdouts. All evaluations operate over frozen Synteract checkpoints with zero retraining (Methods). Columns compare pair-only raw logits, zero-training symmetric corpus *z*-scoring (*z*_sym_), validation-fitted degree-free GBDTs trained with positive-only reference banks (zero curated negatives), full-bank GBDTs, hard-negative-weighted universal GBDTs, and locked Bayes-adjusted Venn-Abers expected calibration error (ECE). Bernett v2 realistic evaluates the 574,104-pair neighborhood subset (PR AUC 0.2324, versus 0.2325 on all 618,211 released pairs in Supplementary Table S1). Twelve-feature metadata reliance (*R*^2^) and metadata-removed residual PR AUC appear in Supplementary Fig. S12C.

| Realistic 10-to-1 holdout | Pair-only | *z*<sub>sym</sub> | Pos-only GBDT | Full GBDT | Universal GBDT | Venn-Abers ECE |
|---|---|---|---|---|---|---|
| Rigorous gold (84k pairs) | 0.219 | 0.292 | **0.381** | 0.368 | 0.330 | 0.009–0.015 |
| Rigorous leak (89k pairs) | 0.234 | 0.306 | **0.375** | 0.371 | 0.336 | 0.021–0.023 |
| Rigorous temporal | 0.229 | 0.327 | 0.326 | 0.326 | **0.334** | 0.038–0.041 |
| Bernett v2 (574k subset) | 0.232 | 0.239 | **0.287** | 0.283 | 0.271 | 0.013–0.015 |
| Generalized temporal | 0.264 | 0.406 | 0.565 | **0.607** | 0.591 | 0.008 |

**Table S24.** Neighborhood biological proofs, replicate stability, negative controls, and secondary ablations. All evaluations operate over frozen Synteract checkpoints with zero retraining (Methods). Top block gives matched STRING (*≥* 700) ROC AUC across human and 19 bacterial pathogen proteomes (distinct from Table 2’s ProteomeLM *≥* 900 panels). Middle block reports unseen-organism transfer, cardiac HSP90β IP-MS (20,584 unique human sequences), and replicate stability (on FlashPPI *E. coli*, optimistic test-threshold balanced MCC rises from 0.707 *±* 0.014 to 0.719 *±* 0.016). Bottom block summarizes explicit negative controls and regime-dependent secondary variants (**Supplementary Note 4**).

| *A. Matched 20-proteome STRING (≥ 700) ROC AUC (all pairs and unseen C3 pairs)* |  |  |  |  |  |
| Model | Evaluation | Pair-only | *z*<sub>sym</sub> | 2-hop diffusion | Partner bank |
|---|---|---|---|---|---|
| Rigorous | Human | 0.760 | 0.770 | 0.775 | **0.785** |
| Rigorous | 19 pathogens (mean) | 0.779 | 0.784 | 0.797 | **0.800** |
| Rigorous | 19 pathogens C3 (mean) | 0.762 | 0.768 | 0.782 | **0.785** |
| Generalized | Human | 0.904 | **0.908** | 0.900 | 0.891 |
| Generalized | 19 pathogens (mean) | 0.843 | **0.855** | 0.852 | 0.850 |
| Generalized | 19 pathogens C3 (mean) | 0.828 | **0.840** | 0.839 | 0.833 |
| *B. Cross-domain transfer, cardiac HSP90β IP-MS, and replicate stability* |  |  |  |  |  |
| Task | Metric | Operator | Pair-only | Neighborhood | Δ |
| *E. coli* 100-to-1 (Rigorous, zero-org bank) | PR AUC | Partial CSLS + bank | 0.324 | **0.370** | +0.046 |
| SARS-CoV-2, Szymborski (virus withheld) | PR AUC | Asymmetric mimicry | 0.030 ±0.001 | **0.047** ±0.006 | +0.017 |
| SARS-CoV-2, Szymborski (virus withheld) | ROC AUC | Partial CSLS (*k* = 50) | 0.605 ±0.012 | **0.644** ±0.010 | +0.039 |
| SARS-CoV-2, 246k curated (virus withheld) | PR AUC | Asymmetric mimicry | 0.039 | **0.085** | +0.046 |
| SARS-CoV-2, 246k curated (virus withheld) | ROC AUC | Asymmetric mimicry | 0.587 | **0.759** | +0.172 |
| SARS-CoV-2, Szymborski (human-only) | PR AUC | Pair + asym. blend | 0.031 | **0.057** | +0.026 |
| SARS-CoV-2, Szymborski (human-only) | ROC AUC | Partial CSLS (*k* = 50) | 0.571 | **0.591** | +0.020 |
| SARS-CoV-2, 246k curated (human-only) | PR AUC | Pair + asym. blend | 0.051 | **0.119** | +0.068 |
| SARS-CoV-2, 246k curated (human-only) | ROC AUC | Pair + asym. blend | 0.639 | **0.753** | +0.114 |
| SARS-CoV-2, 246k curated (human-only) | PR AUC | Asymmetric mimicry | 0.051 | **0.157** | +0.106 |
| Cardiac HSP90*β*, unrecorded (29 partners) | Median rank | 2-hop diffusion | 1,073 | **483** | −590 |
| Dated Rigorous temporal realistic | PR AUC | *z*<sub>sym</sub> | 0.218 ±0.024 | **0.273** ±0.025 | +0.055 |
| Rigorous gold realistic | PR AUC | *z*<sub>sym</sub> | 0.200 ±0.009 | **0.311** ±0.026 | +0.111 |
| FlashPPI *E. coli* K12 (pure val) | ROC AUC | Partial CSLS | 0.899 ±0.003 | **0.917** ±0.003 | +0.018 |
| FlashPPI *E. coli* K12 (pure val) | Balanced MCC | Partial CSLS | 0.615 ±0.009 | **0.670** ±0.007 | +0.055 |
| FlashPPI *E. coli* K12 (pure val) | PR AUC | Partial CSLS | **0.501** ±0.012 | 0.485 ±0.008 | −0.016 |
| *C. Negative controls and regime-dependent secondary variants* |  |  |  |  |  |
| Control or variant | Metric | Operator | Pair-only | Neighborhood | Δ |
| Negatome manual vs BioGRID-MV (pair-loss) | ROC AUC | *z*<sub>sym</sub> | 0.596 | **0.624** | +0.028 |
| Negatome PDB co-complex (Rigorous) | ROC AUC | Full CSLS (*α* = 1) | 0.287 | 0.315 | +0.028 |
| Negatome PDB co-complex (Generalized) | ROC AUC | Full CSLS (*α* = 1) | 0.209 | 0.299 | +0.090 |
| Overath *de novo* mini-binders (3,669) | PR AUC | Corpus / bank | 0.151 | 0.151 | 0.000 |
| Prefix readout (Rigorous gold realistic) | PR AUC | Multi-scale prefix | 0.219 | 0.275 | +0.056 |
| Prefix readout (Generalized leak realistic) | PR AUC | Multi-scale prefix | 0.286 | 0.499 | +0.213 |

**Fig. S11.**
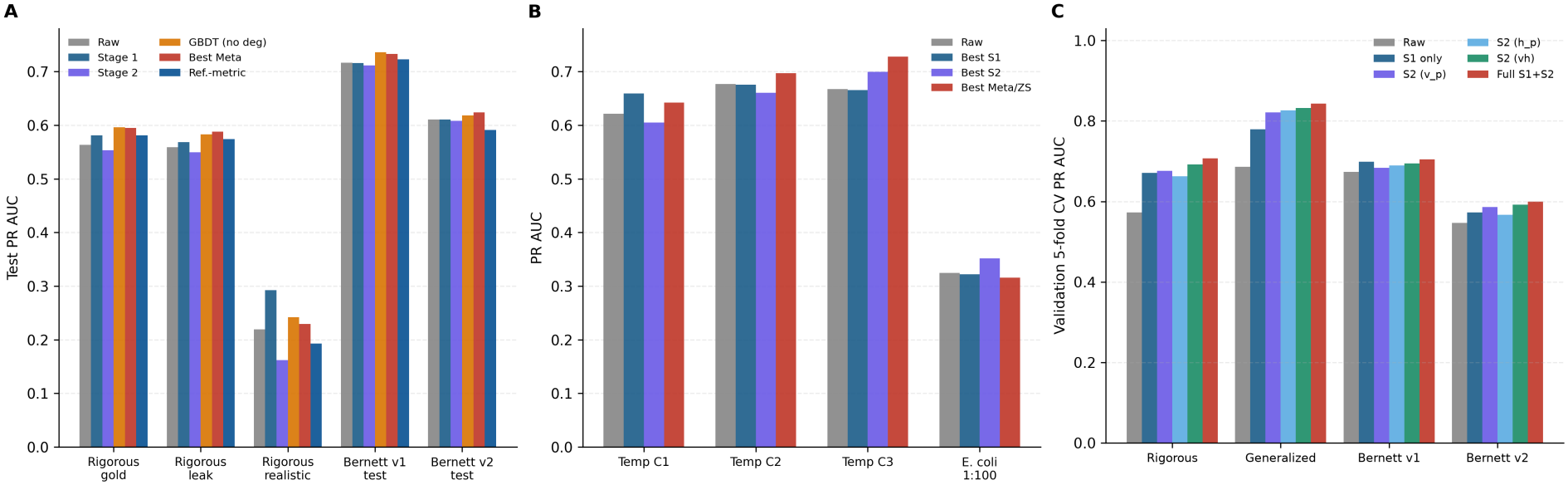
Neighborhood corpus geometry and reference-database retrieval lift frozen Synteract vectors across homology-controlled and proteome-scale regimes without retraining. (A) Locked-test PR AUC across five C3 holdouts (Rigorous gold, leak, and 10-to-1 realistic, plus Bernett v1 and Bernett v2 balanced tests) progressing from pair-only raw logits (gray) through zero-training Stage 1 corpus normalization (blue), Stage 2 reference-bank lookup (violet), balanced-trained degree-free GBDT (amber), validation-selected best meta-learner (red), and a learned reference-metric reranker labeled Ref.-metric (navy, Supplementary Note 4). (B) PR AUC across Rigorous temporal C1, C2, and C3 splits and held-out *E. coli* 100-to-1 retrieval (zero *E. coli* proteins or taxa in the reference bank). (C) Validation homology-cluster-grouped 5-fold CV PR AUC ablating vector space (*v_p_* interaction space in violet, frozen ESMC-6B *h_p_* in sky blue, combined *vh* in green, and full Stage 1 plus Stage 2 in red) across four pairwise benchmarks.

**Fig. S12.**
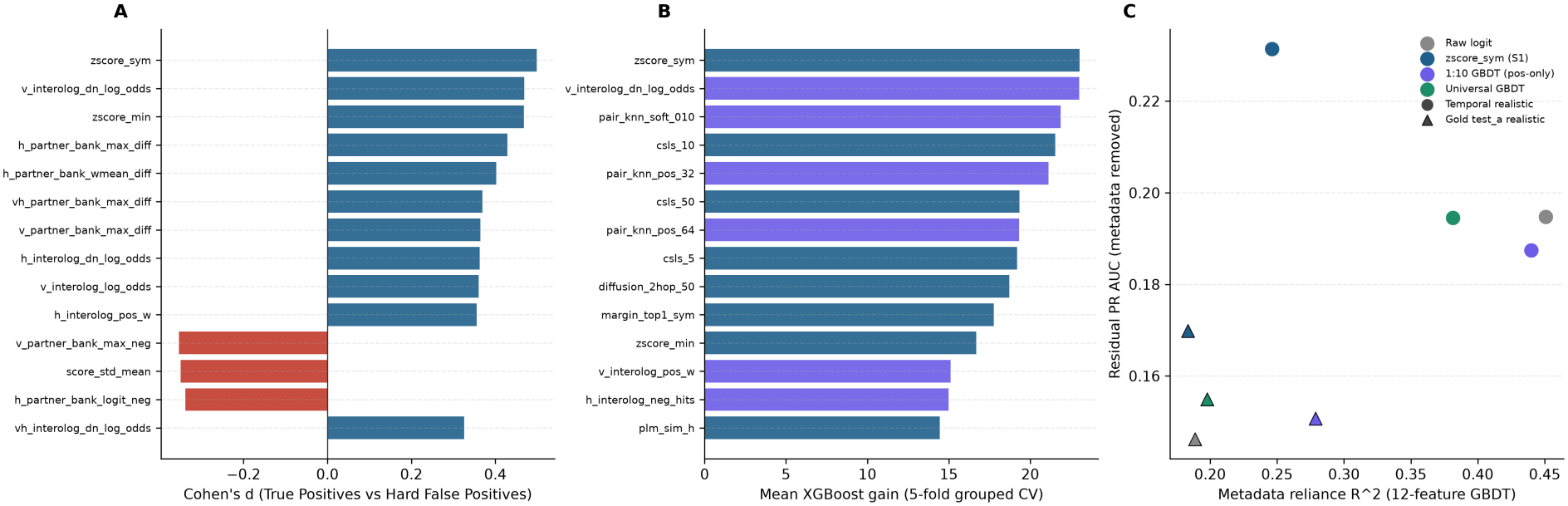
Error attribution and 12-feature shortcut audits distinguish neighborhood de-biasing from prior re-introduction. **(A)** Cohen’s *d* effect sizes separating true positives from high-scoring hard false positives on Rigorous validation, led by symmetric corpus *z*-scoring (*z*_sym_), degree-normalized latent interologs, and ESMC-6B partner-bank contrasts (blue), while negative-partner similarity and background score spread mark false positives (red). **(B)** Top mean XGBoost gain features under homology-cluster-grouped CV on Rigorous, combining Stage 1 corpus geometry (blue) and Stage 2 reference-bank features (violet). **(C)** Twelve-feature metadata shortcut audit on locked Rigorous 10-to-1 realistic holdouts (temporal realistic circles, gold realistic triangles), showing zero-training *z*_sym_ (blue) lowering metadata *R*^2^ while achieving the highest residual PR AUC, hard-negative-weighted universal GBDT (green) staying near the frontier, and unmatched 10-to-1 GBDT (violet) re-introducing metadata reliance from corpus score shapes.

**Fig. S13.**
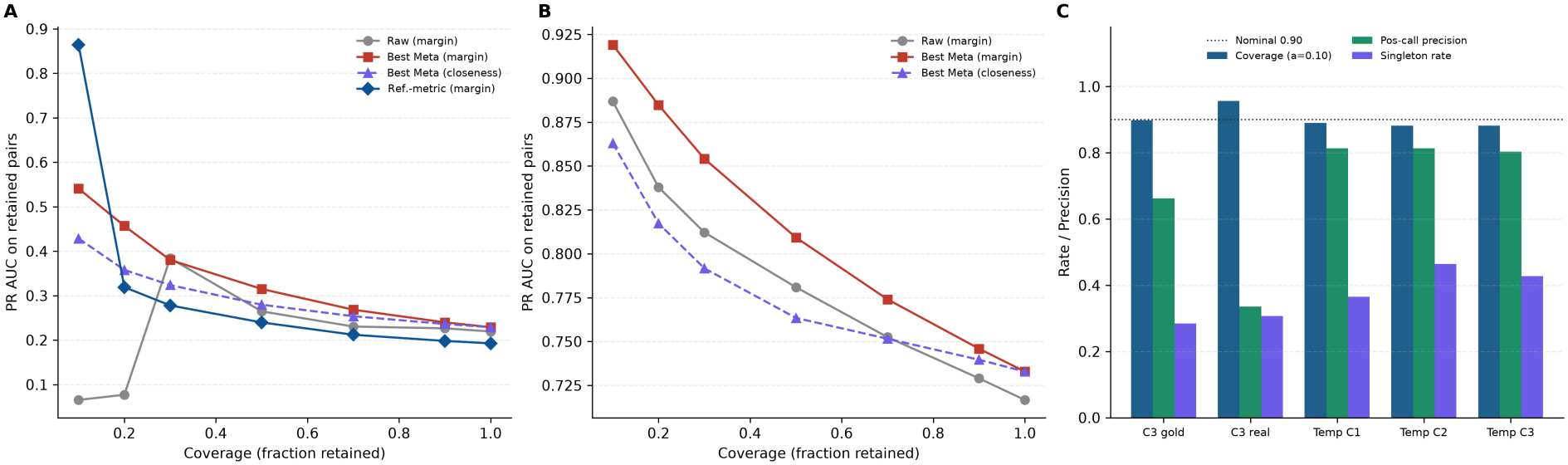
Venn-Abers calibration and split conformal sets enable sharp selective prediction and near-nominal coverage under homology shift. (A) Selective PR AUC versus fraction of pairs retained on locked Rigorous gold realistic comparing raw probability margin (gray), best meta-learner margin (red), out-of-reference closeness (dashed violet), and the learned reference-metric reranker labeled Ref.-metric (navy, reaching 0.865 PR AUC at 10% coverage, Supplementary Note 4). (B) Selective PR AUC versus coverage on locked Bernett v1 test, where the meta-learner maintains a uniform margin over raw logits from 10% to 100% coverage. (C) Split conformal set coverage (blue, dotted line at nominal 0.90), positive-call precision (green), and singleton call rate (violet) at α = 0.10 across Rigorous C3 gold, C3 realistic, and temporal C1, C2, and C3 holdouts (47, 48).

**Table S25.** Hyperparameter search space and selected Synteract configuration. All three benchmark studies (Bernett v1, Bernett v2, and FlashPPI *E. coli*) ran one Optuna (version 5.0.0) Gaussian-process search following 12 Sobol startup trials at a 512-residue prefix crop, maximizing validation PR AUC with early stopping after six evaluations without improvement (Methods). The combined configuration merges the *E. coli* architecture choices with the Bernett v1 optimization choices under a pre-specified rule (30.2 million trained parameters, **Supplementary Fig. S1** and **Supplementary Table S26**). Values in parentheses denote the final optimization settings used for the Rigorous and Generalized releases. Matryoshka nesting was disabled during training of both general releases (the prefix readout check in **Supplementary Table S24** evaluates inference-time truncation without training-time nesting).

| Category / Hyperparameter | Exact Optuna search space | Combined selection (general releases) |
|---|---|---|
| *Input fusion and normalization* |  |  |
| Fusion layer | Linear or 1–2 layer MLP (width 512, 1,024, or 2,048) | Linear projection |
| Activation function (fusion, FFN, head) | GELU, squared-ReLU, or SwiGLU | SwiGLU |
| Input and token norms | Boolean (none or LayerNorm) | None |
| *Transformer trunk and pooling* |  |  |
| Trunk depth (pre-norm blocks) | 1–4 blocks | 1 block |
| Trunk width (*d*<sub>model</sub>; 64-wide heads) | 256, 384, 512, 768, or 1,024 | 1,024 (16 heads) |
| Feed-forward expansion ratio (FFN) | 1, 2, or 4 | 2 (SwiGLU width 2,048) |
| Sequence pooling | Mean alone or mean + 1, 2, 4, or 8 attention queries | Mean pooling |
| *Output head and pair scoring* |  |  |
| Output MLP depth and width | 1–2 hidden layers, width 1, 2, or 4 × *d*<sub>model</sub> | 1-layer SwiGLU MLP (width 4,096) |
| Representation dimension (*d*) | Powers of two, 128–8,192 | 2,048 (1,024 query + 1,024 key) |
| Pair scoring form | Signed inner product or symmetric query-key | Symmetric query-key |
| Vector normalization | Boolean (unit normalization per half) | Unit-normalized query and key halves |
| Matryoshka nesting | Boolean (power-of-two prefix nesting from 128) | Disabled (false) |
| *Regularization* |  |  |
| Fusion, trunk, output, and token dropouts | 0.00–0.50 (step 0.05 each) | 0.20, 0.20, 0.05, and 0.45 |
| *Optimization and batching (AdamW)* |  |  |
| Peak learning rate | 3 × 10<sup>−5</sup>–10<sup>−3</sup> (log-uniform) | 2.6 × 10<sup>−4</sup> (2.5 × 10<sup>−4</sup>) |
| Cosine decay floor | 0.01 or 0.1 | 0.1 |
| Linear warmup fraction | 2%, 5%, or 10% | 5% |
| Weight decay | 10<sup>−3</sup>–1.0 (log-uniform) | 0.6 (0.1) |
| Gradient clipping | None or percentile-adaptive AutoClip (53) | None |
| Weight EMA decay | 0, 0.998, or 0.9995 | 0.998 (0 / none) |
| Batch size and epoch cap | Bernett 128–2,048 (v1 3/5/10/20 ep, v2 1–10 ep), *E. coli* 1,024 (1 or 3 ep, stop 0.56) | 1,024 positives/update (Rig. 0.99 ep, Gen. 0.75 ep) |
| In-batch negative masks (*E. coli* In-foNCE) | Taxon, any, any-with-self, or FlashPPI | FlashPPI (releases use stratum rule) |
| Batch sampling (*E. coli* InfoNCE) | Uniform, endpoint-uniform, or 50/50 DDI–PPI mixture | 50/50 mixture (releases use species-cluster) |

**Table S26.**
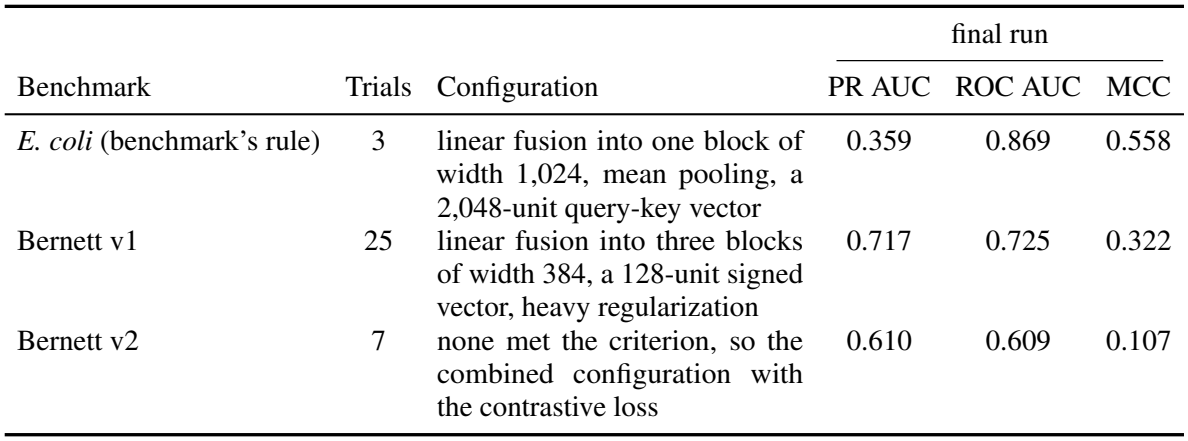
The three searches selected three different configurations, and a fixed rule combined them. One Gaussian-process search per benchmark at a 512-residue crop (Methods), with the number of completed trials, the configuration selected, and the final uncropped run, with balanced MCC at the threshold selected on the validation split. On Bernett v2 no trial met the criterion of the search, so the final run is the combined configuration of **Supplementary Fig. S1** trained with the contrastive loss on the Bernett v2 training split, and the selection of the search itself reaches 0.553 without cropping (**Supplementary Table S27**) (16). The trials on Bernett v1 are in **Supplementary Fig. S2** (15).

|  |  |  | final run |  |  |
| Benchmark | Trials | Configuration | PR AUC | ROC AUC | MCC |
|---|---|---|---|---|---|
| *E. coli* (benchmark's rule) | 3 | linear fusion into one block of width 1,024, mean pooling, a 2,048-unit query-key vector | 0.359 | 0.869 | 0.558 |
| Bernett v1 | 25 | linear fusion into three blocks of width 384, a 128-unit signed vector, heavy regularization | 0.717 | 0.725 | 0.322 |
| Bernett v2 | 7 | none met the criterion, so the combined configuration with the contrastive loss | 0.610 | 0.609 | 0.107 |

**Table S27.** Bernett v1 and Bernett v2 with each loss. PR AUC, ROC AUC, and balanced MCC at the validation threshold on the test, and on Bernett v2 the PR AUC of the realistic test (chance 0.09), for the final run of each benchmark beside the same configuration trained with the other loss, with the checkpoint selected on the validation split of the benchmark (16). On Bernett v1 the final run is the pair-loss model that the search selected and the contrastive row uses the same configuration (15). On Bernett v2 the final run is the combined configuration with the contrastive loss and the pair-loss row is the best trial of the search, retrained without cropping.

| Benchmark | Loss | PR AUC | ROC AUC | Balanced MCC | realistic PR AUC |
|---|---|---|---|---|---|
| Bernett v1 | pair loss (final run) | 0.717 | 0.725 | 0.322 | n.a. |
| Bernett v1 | contrastive loss | 0.692 | 0.689 | 0.278 | n.a. |
| Bernett v2 | contrastive loss (final run) | 0.610 | 0.609 | 0.107 | 0.233 |
| Bernett v2 | pair loss | 0.553 | 0.565 | 0.077 | 0.111 |

**Table S28.** Other benchmarks. PR AUC and ROC AUC on every pair of each benchmark as released, the C3 view (no exact training pair and no training relative of either protein) with its number of pairs, and the number of positives of the benchmark that are training positives of the model. The tables of observed negatives are those of Methods. Orthogonal binary CCSB human and yeast assays and Overath *de novo* binders also serve as neighborhood evaluations in **Supplementary Table S24** (46, 49).

|  | Rigorous |  |  |  | Generalized |  |  |  |
| Benchmark (pairs, positives) | PR AUC | ROC AUC | C3 PR AUC (pairs) | train positives | PR AUC | ROC AUC | C3 PR AUC (pairs) | train positives |
|---|---|---|---|---|---|---|---|---|
| CCSB PRS/RRS human (587, 282) | 0.747 | 0.729 | 0.727 (274) | 24 | 0.910 | 0.895 | no pair | 246 |
| CCSB PRS/RRS yeast (306, 108) | 0.810 | 0.867 | 0.821 (126) | 13 | 0.995 | 0.997 | no pair | 90 |
| PiNUI yeast test (2,500, 807) | 0.470 | 0.604 | 0.425 (1,164) | 32 | 0.640 | 0.744 | 0.583 (3) | 365 |
| CCSB orthogonal assays (6,695, 824) | 0.190 | 0.641 | 0.195 (3,075) | 104 | 0.216 | 0.719 | too few (2) | 576 |
| CCSB AF/RF Y2H human (3,314, 402) | 0.120 | 0.515 | 0.112 (1,486) | 91 | 0.122 | 0.553 | no pair | 340 |
| CCSB AF/RF Y2H yeast (576, 17) | 0.034 | 0.509 | 0.046 (180) | 3 | 0.114 | 0.525 | no pair | 14 |
| FLOCK leakage-free (16,210, 1,181) | 0.088 | 0.538 | 0.089 (8,506) | 36 | 0.091 | 0.558 | 0.101 (5,905) | 90 |
| FLOCK leaked (14,402, 1,080) | 0.091 | 0.530 | 0.116 (3,992) | 235 | 0.094 | 0.540 | 0.434 (21) | 503 |
| Overath de novo binders (3,669, 394) | 0.145 | 0.551 | 0.304 (356) | 0 | 0.151 | 0.536 | 0.092 (2,222) | 0 |
| Dickinson round 1 (288, 16) | 0.071 | 0.500 | no pair | 0 | 0.059 | 0.500 | no pair | 0 |
| Observed negatives, degree-matched (6,000, 1,415) | 0.187 | 0.410 | 0.228 (2,355) | 134 | 0.191 | 0.422 | too few (39) | 1,352 |
| Observed negatives, node-matched (1,628, 763) | 0.419 | 0.457 | 0.515 (651) | 103 | 0.445 | 0.517 | no pair | 735 |

## Supplementary Notes

**Supplementary Note 1. One tower and two towers**

A tower is the trained network that turns the encoder states of a protein into the vector that the score reads. In a two-tower model, the usual form of a retrieval model, two such networks are trained together, each protein receives one vector from each of them, and the score of an ordered pair (a, b) is the inner product of the first tower’s vector of a with the second tower’s vector of b. A protein can then behave differently as the first and as the second member of a pair, at the price that the score depends on the order of the pair, so that a symmetric prediction is the average of both orders, and that a screen stores and searches two vectors for every protein. In the one-tower model of this paper, a single network produces a single vector per protein and the score is a symmetric inner product of the two proteins’ vectors (Methods), so that a pair has one score whatever its order and a proteome is stored as one matrix, whose product with itself scores every pair. Every model and every result of this paper is a one-tower model, with one reference exception. The two-tower version shown in **Supplementary Fig. S2** keeps two vectors per protein, was trained in an independent search on a different protein language model, and reached 0.330 balanced MCC on the validation-selected trial (0.339 best trial) on Bernett v1 (15).

**Supplementary Note 2. Comparison with 2026 proteome-scale retrieval methods**

Recent proteome-scale PPI models adopt distinct trade-offs between per-protein caching, structural inputs, and pair scoring (8–12). FlashPPI trains a two-tower sequence-only encoder with residue-contact supervision, storing two asymmetric vectors per protein for linear-time microbial screens (0.293 PR AUC on E. coli K12, with 0.34 announced for v2) (8). ProteomeLM instead runs proteome-level self-attention over ESM-2 embeddings of all proteins in a genome (STRING ROC AUC 0.830 on human ≥ 990 and 0.898 across 19 bacterial pathogens ≥ 900), trading isolated single-vector caching for full-proteome context at forward-pass cost (3, 9). Three complementary 2026 architectures explore intermediate points, namely ppIRIS (an iterative Siamese head over precomputed ESM-C 300M and ProstT5 3Di embeddings reaching 0.66 accuracy and 0.65 F1 on Bernett v1 with MCC and PR AUC unreported, screening bacterial proteomes in minutes), ColBERT-PPI (multi-vector late interaction via smooth MaxSim over LoRA-tuned SaProt-650M-PDB per-residue 512-unit caches of size O(L) per protein, scoring PINDER matrices in under 30 s on an A100), and RaftPPI (structured random Fourier feature residue factorization over ESM2-8M into indexable 512–2,048-unit embeddings for approximate HNSW top-20% human retrieval in 5.7 min on an A100 or 3.3 min on CPU) (10–12). Synteract occupies a distinct point in this design space by compressing frozen ESMC-6B and ESMFold2 states (or ESMC-600M states) through one shared tower into a single symmetric 2,048-unit vector per protein, combining exact all-by-all human scoring in 3.55 ms on GPU (1.20 × 10^11^ entries/s) or 1.48 s on 16 CPU threads with matched-backbone C3 accuracy and sub-second, zero-retraining neighborhood corpus and partner-bank inference.

**Supplementary Note 3. Construction of the score distribution and map figures**

**Score distribution panels**.

Each pair of a screened proteome is bucketed by its STRING combined score, pairs at or above 700 forming the database-positive bucket and pairs below 700, pairs absent from STRING included, the likely-negative bucket. Pair counts per 0.02-wide probability bin are drawn for both buckets on a shared logarithmic axis, so the class imbalance is drawn to scale, with reference lines at 0.5 and 0.9 giving the share of each bucket at or above the line and the ratio of the two shares, and a second panel draws each bin’s positive share against the proteome-wide rate. Only the binned counts are stored. The models set their operating point by a quantile of the scores of the proteome (Methods), so no threshold is drawn (Supplementary Figs. S8 and S9).

**Intra-actome map panels**.

The construction runs on each model’s score matrix. With the contrastive loss the offset of the score is free, so the symmetrized score matrix is first shifted by the proteome’s 0.95 quantile of pair scores (1.37 on human and 1.59 on E. coli K12 for the Generalized model, 2.45 and 2.46 for the Rigorous) and passed through the sigmoid, which renders one pair in twenty above 0.5 and the mean pair at 0.15 to 0.18. Every statistic of the maps is computed on this matrix P. Each protein’s row of P is its interaction profile. The n profiles are reduced to 50 principal components and partitioned by k-means, with k chosen from {6, 8, …, 20} by the silhouette score on a 4,000-protein subsample (for the Generalized model human k = 8 at silhouette 0.16 and E. coli k = 20 at 0.15, and for the Rigorous 20 at 0.09 for human and 20 at 0.08 for E. coli). For the heatmap, clusters are ordered by average-linkage clustering of their centroids and proteins within a cluster by average linkage of their profiles. The same permutation is applied to rows and columns, the matrix is rendered with a perceptual colormap on the fixed range [0, 1], and it is block-averaged to at most 1,200 pixels a side.

For the map, each protein’s twenty nearest neighbors under the distance 1 − P form a graph whose minimum spanning forest is laid out by TMAP (36). Every protein is colored by its cluster, the members of each tree branch holding at least 8% of a cluster are outlined by a density contour (a Gaussian-smoothed 2D histogram on a 600 × 600 grid, smoothing 0.7% of the axis, contoured at 1.5 times the peak of a single isolated point) filled in that cluster’s color, and the cluster’s numbered badge sits on the member of its largest branch nearest that branch’s mean, with a matching badge just right of the cluster’s block in the heatmap, from which the connector to the map leaves. A branch is a connected component of the tree restricted to edges that join two proteins of one cluster, and the share of the tree’s edges that join two proteins of one cluster is the tree coherence quoted in the captions.

For enrichment, every STRING per-protein annotation term (Gene Ontology biological process and cellular component, UniProt keyword, Reactome pathway) with at least five members in a cluster and annotating at most 10% of the scored proteome is tested by the hypergeometric test against the scored proteome, with Benjamini–Hochberg correction within the cluster (20). The figure shows the term with the smallest FDR, with that FDR printed where it is 0.05 or more.

**Supplementary Note 4. Secondary neighborhood variants and reference-metric reranking**

Three regime-dependent neighborhood variants were evaluated alongside our three primary neighborhood operators and are documented here rather than the main text because their gains vary by checkpoint width or coverage regime (Supplementary Table S24, Supplementary Figs. S11 and S13). First, a learned reference-metric reranker (labeled Ref.-metric in Supplementary Figs. S11A and S13A) fits a lightweight metric weighting over reference-bank distances on the validation split, achieving sharp low-coverage selective precision on locked Rigorous gold realistic (0.865 PR AUC at 10% retained coverage) while trailing the uniform degree-free GBDT on Bernett v2 balanced (0.591 versus 0.618 PR AUC) and full-coverage Rigorous realistic. Second, single-checkpoint multi-scale prefix readouts (evaluating power-of-two vector prefixes without training-time Matryoshka nesting) and local residual corrections lift 2,048-unit general models on Rigorous gold realistic (0.219 to 0.275 PR AUC), Generalized leak realistic (0.286 to 0.499), and Generalized temporal C3 (0.714), while remaining neutral on 1,024-unit Bernett v2 checkpoints.

**Supplementary Note 5. Search query and prompts of the literature test**

The Europe PMC query of Methods is reproduced below as it was sent, followed by the prompt given to each of the eight readers and the prompt given to each of the eight verifiers. INPUT_FILE and OUTPUT_FILE stand for the paths of an agent’s batch and of its output, and nothing else differed between agents.

**Europe PMC query**.

ABSTRACT:(“novel” OR “previously unknown” OR “previously unrecognized” OR “previously uncharacterized” OR

↪ “newly identified” OR “we identify” OR “we identified”) AND ABSTRACT:(”interacts with” OR

↪ “interaction with” OR “interaction between” OR “interactor” OR “binding partner” OR “binds to” OR

↪ “forms a complex with” OR “associates with”) AND ABSTRACT:(”co-immunoprecipitation” OR

↪ “coimmunoprecipitation” OR “pull-down” OR “pulldown” OR “cryo-EM” OR “crystal structure” OR

↪ “proximity labeling” OR “BioID” OR “TurboID” OR “cross-linking mass spectrometry” OR “surface plasmon

↪ resonance” OR “biolayer interferometry” OR “isothermal titration calorimetry” OR “affinity ↪ purification”) AND ABSTRACT:(”human” OR “HEK293” OR “HEK293T” OR “HeLa” OR “patient”) AND ↪ FIRST_PDATE:[2023-06-15 TO 2026-12-31] AND NOT PUB_TYPE:”Review” AND HAS_ABSTRACT:y

**Reader prompt**.

You are extracting newly reported human protein-protein interactions from paper abstracts. No web access ↪ is needed and you should not use any web tool. Work only from the input file.

INPUT FILE (JSON lines, one paper per line, with keys id, pmid, doi, title, journal, published, ↪ abstract):

INPUT_FILE

Read it with the Read tool in parts of 40 lines (use offset and limit) until you have read every line. ↪ Lines are long.

FOR EACH ABSTRACT decide whether it reports a PHYSICAL interaction between TWO NAMED HUMAN PROTEINS that

↪ the paper presents as newly found (words such as novel, previously unknown, newly identified, “we

↪ identify X as an interactor of Y”), supported by an experiment (co-immunoprecipitation, pulldown,

↪ structure, crosslinking, proximity labeling, binding assay). If yes, record it. One abstract may give

↪ more than one pair.

SKIP an abstract when: the partner is an RNA (circRNA, lncRNA, miRNA, mRNA), DNA, a lipid, a drug or

↪ other small molecule; either partner is viral, bacterial, parasite, plant, yeast or other non-human ↪ protein; the study is clearly only in mouse, rat or another organism with no human protein or human ↪ cell line; the interaction is described as already known; or the two proteins are not both named.

RULES: use only what the abstract says. Never add a protein, a method or a claim that is not in the ↪ abstract. Write gene names as official HGNC symbols when you are confident of the mapping (for ↪ example p53 is TP53, PD-L1 is CD274, YAP is YAP1); if you are not confident, keep the name as written ↪ and set “symbol_uncertain” to true. Write the claim in your own words, one sentence.

OUTPUT: write one JSON file with the Write tool at exactly:

OUTPUT_FILE

It is a JSON list of objects with keys: “id” (copied from the input record), “pmid”, “doi”, “published”,

↪ “protein_a”, “protein_b”, “symbol_uncertain” (true or false), “claim”, “evidence” (list of methods

↪ named in the abstract), “direct_binding” (”yes”, “no” or “unclear”), “novelty” (”stated” or

↪ “implied”), “human_confirmed” (”yes” if the abstract names human proteins, human cells or patient

↪ samples, otherwise “unclear”).

When done, reply with only two lines: the number of abstracts you read and the number of pairs you wrote.

**Verifier prompt**.

You are checking claims that another reader extracted from scientific abstracts. No web access is needed

↪ and you should not use any web tool. Work only from the input file, and use no outside knowledge

↪ about the proteins.

INPUT FILE (JSON lines, one claim per line, with keys item, id, title, abstract, protein_a, protein_b): INPUT_FILE

Read it with the Read tool in parts of 25 lines (use offset and limit) until you have read every line.

↪ Lines are long.

FOR EACH LINE decide, from the title and abstract alone, whether this paper reports as its own finding

↪ that protein_a and protein_b PHYSICALLY interact: one binds the other, they form a complex, they ↪ co-immunoprecipitate or pull each other down, a structure of the two together is solved, or one is ↪ found beside the other by proximity labeling or cross-linking.

VERDICT is exactly one of:

”supported”: the title or abstract states the physical interaction between these two proteins. “not_supported”: the title or abstract does not state it. This includes a protein of the pair that is not

↪ mentioned under any name, a link that is only regulatory or genetic (one changes the other’s

↪ expression, level, activity or localization with no binding or association stated), co-expression or

↪ correlation, membership of the same pathway, and an interaction stated with a different partner.

”unclear”: you cannot tell from the text.

RULES: do not correct or reinterpret gene names. The names protein_a and protein_b may be official gene

↪ symbols for proteins that the abstract calls by another name (for example TP53 for p53); accept a

↪ common synonym, and if you cannot tell that a name refers to a protein in the abstract, answer

↪ “unclear”. Never invent a quote.

OUTPUT: write one JSON file with the Write tool at exactly:

OUTPUT_FILE

It is a JSON list with one object for every input line, with keys:

”item”: the item number copied from the input line. “verdict”: “supported”, “not_supported” or “unclear”.

”quote”: for “supported”, ONE sentence copied character for character from the title or abstract that

↪ states the interaction; do not shorten it, join sentences or change any character. Otherwise “”.

”species”: “human” if the abstract shows the two proteins are human or were studied in human cells,

↪ tissue or patients; “other” if the study is only in another organism or a partner is not a human

↪ protein; “unclear” otherwise.

”new”: “stated” if the abstract presents this interaction as new (novel, previously unknown, newly

↪ identified, identified here for the first time, “we identify X as an interactor of Y”); otherwise

↪ “not_stated”.

”method”: the experiment the abstract names for this interaction, copied from the text, or “”.

When done, reply with only two lines: the number of lines you read and the number of objects you wrote.

